# PhantEM: benchmark pairs for denoising volumetric electron microscopy

**DOI:** 10.64898/2026.12.15.774264

**Authors:** Lucas Fortune, Philip Kollmannsberger

## Abstract

Image data acquired with volumetric electron microscopy methods like cryo-electron tomography (cryo-ET) or focused ion beam scanning electron microscopy (FIB-SEM) are noisy. In order to view or process (e.g., segment) this data, noise needs to be removed or at least reduced. To evaluate denoisers, synthetic noise-free data can be simulated using atomic or geometric models. Their noise is often independent from pixel to pixel or correlates in the same way in every direction. Real noise of volumetric electron microscopy, however, is correlated between neighbouring pixels and slices. We therefore developed PhantEM, a browser application that generates a benchmark pair, a simulated volumetric electron microscopy volume and its noise-free counterpart, from three input files: a real volume, its segmentation labels, and a noise-only crop from a region of the data without specimen. The artificial noise-free volume is constructed from the labels, with grey levels measured on the real volume. Small structures such as ribosomes or membranes that are often labeled imprecisely or not at all in publicly available data are declared manually and simulated. The noise is Gaussian with the three-dimensional power spectrum of the region without specimen, which gives the magnitude of the noise at every spatial frequency and in every direction. We built benchmark pairs from eight publicly available volumetric EM datasets, five cryo-ET and three FIB-SEM. Neither a neural network nor a classifier that sees only the power spectrum of small image patches could tell the synthesized noise from the real noise on three tested volumes. Six denoisers ranked in the same order on six of seven volumes when voxels of the real noise replaced the synthesized noise, and on seven of eight volumes when the declared structures were removed. A comparison with a ranking on real data on one cryo-ET volume showed good agreement, with the same best and worst denoiser and only one position change in between. The web application and its source code are publicly available at https://github.com/lucasfortune/phantem, and all eight benchmark pairs described here at https://doi.org/10.5281/zenodo.22084921.

## 1. Introduction

Volumetric electron microscopy records a specimen as a stack of images, so that cells and their organelles can be studied in three dimensions. In cryo-electron tomography (cryo-ET), a frozen specimen is imaged at a series of tilt angles, and a volume, the tomogram, is computed from these images. In focused ion beam scanning electron microscopy (FIB-SEM), the surface of a resin-embedded specimen is imaged and a thin layer is removed with an ion beam, repeatedly. The images of both methods are inherently noisy, because the electron dose and the recording time are limited. The image volumes are therefore often denoised before being viewed or segmented (Buchholz et al., 2019; Bepler et al., 2020).

To compare denoising methods, a denoised volume has to be evaluated against a reference. The ideal reference would be the same volume without any noise, which cannot be measured experimentally. The closest substitute on real data is a second noisy image of the same specimen, which, in cryo-ET, is obtained by splitting the recorded frames into two sets (Buchholz et al., 2019; Bepler et al., 2020). An evaluation against such a reference contains the noise of the second image. An exact evaluation needs a synthetic benchmark pair, which is a noise-free volume together with a noisy version of it.

Synthetic cryo-ET data can be simulated from atomic models (Parkhurst et al., 2021) or from geometric models of membranes, filaments and proteins (Martinez-Sanchez et al., 2024). Their noise is either computed from a model of the detector (Parkhurst et al., 2021), is based on white noise, which is independent from pixel to pixel (Martinez-Sanchez et al., 2024), or uses the power spectrum of a real tomogram averaged over all directions (Scheible et al., 2021). The power spectrum contains the magnitude of the noise at every spatial frequency.

The noise of a real volume is correlated between neighbouring pixels and between slices, and this correlation depends on the direction (Section 2.3). A benchmark should take this correlation into account, because denoisers differ in what they assume about noise - e.g., Noise2Void, a neural network blind denoiser that is trained on the noisy image alone, removes noise only if the noise of a pixel is independent of its neighbours (Krull et al., 2019). For biological FIB-SEM, no equivalent simulator exists (Section 2.1).

We thus developed PhantEM, a tool that builds a benchmark pair from three inputs: a real volume, a label volume that assigns the structures of the real volume to classes, and a region of the data without specimen, such as the ice beside a cell or the resin around it. The noise-free volume, which we call the clean volume, is drawn from the labels, so its shapes are those of a real specimen. An earlier simulator of electron tomography took its specimen from a segmented volume in the same way (Wan et al., 2017). The grey level of every class is measured on the real volume. Labels rarely cover small structures such as ribosomes. The user therefore declares these structures as populations of round objects and as membranes, and checks the result in a preview next to the real slice. The noise of the pair is Gaussian noise with the three-dimensional power spectrum of the region without specimen. The spectrum is not averaged over directions, so the noise keeps the correlation of the real noise within a slice and between slices.

The same sequence of steps in our workflow is used both for cryo-ET and FIB-SEM data, except where the data differ. A tomogram lacks the directions that are not present in the tilt series, which blurs it along the z axis, the direction across the slices. It also transmits only a limited band of spatial frequencies. Both properties are measured on the real tomogram and applied to the clean volume. In FIB-SEM, membrane profiles, textures and populations of small dark objects are measured on the real volume and added to the clean volume before the user declares anything. Every step is either a measurement with a fixed rule, or a declaration by the user. The user walks through the steps in a browser application.

To demonstrate the capabilities of PhantEM, we used it to build benchmark pairs from eight publicly available segmented EM volumes, five from cryo-ET and three from FIB-SEM, and validated them in three ways. First, we compared the synthesized noise with the real noise on three volumes. Two classifiers were trained to discriminate one from the other: a neural network, and a classifier that sees only the power spectrum of small image patches. Each result was compared with the result of the same classifier on two halves of the real noise. Second, we compared the noisy volume of each pair with its real volume in the same way, and counted the small dark spots in both. Third, we ran six commonly used denoising algorithms on every pair and ranked them by their score against the clean volume. We compared this ranking with the ranking after voxels of the real noise had replaced the synthesized noise, and with the ranking on a pair built without the declared structures. On one cryo-ET volume, we also compared the results with a ranking on real data.

This work provides:

- PhantEM, a freely available browser application including source code, which builds a benchmark pair from a real volume, its labels and a region without specimen (Sections 4 and 8).
- A noise field with the full three-dimensional power spectrum of the real noise, for cryo-ET and for FIB-SEM, tested against the real noise and against four alternatives (Section 5.1).
- The benchmark pairs of the eight volumes, deposited for use (Section 8).
- Tests of these pairs against their real volumes and with six denoisers (Sections 5.4 and 5.5).

## 2. Related Work

### 2.1 Simulators of electron microscopy data

A simulator of electron microscopy (EM) data requires a model of the specimen and a model of how the microscope turns the specimen into an image. The existing simulators described below differ in where these two models come from, and in how their output was compared with real data. We report both, because in our work we had to make the same two choices.

Physics-based simulators of cryo-EM images use an atomic model of the specimen and compute the image from a model of the electron optics and the detector. Because the structure of the specimen is known, the simulated image can be compared directly with a real image of the same protein. One such simulator was compared in this way with real images of three proteins over series of defocus, dose and specimen thickness, with all instrument parameters measured beforehand (Vulović et al., 2013). Another was tested one component at a time, so that a difference could be assigned to one part of the model. For the solvent, the detector, and the motion of the specimen separately, the signal-to-noise ratio and the power spectrum were compared between simulated and real images (Himes and Grigorieff, 2021). A learned generator of cryo-EM images was tested on its output as a whole. Using the distance between the distributions of generated and real images, its images were closer to real ones than those of the generators it was compared with. A particle picker trained on its images was also the most accurate on real images (Zhang et al., 2024).

Simulators of cryo-ET add the tomographic step: they generate a tilt series, the set of images of the tilted specimen, and reconstruct a tomogram from it. *Parakeet* places atomic models in a volume and simulates the microscope (Parkhurst et al., 2021). It was tested by the agreement, at each spatial frequency, between its reconstruction and the atomic model it started from. *PolNet* builds its specimens from random geometric models of membranes, filaments and proteins, and adds white Gaussian noise at a chosen signal-to-noise ratio (Martinez-Sanchez et al., 2024). In both, the noise follows from the model or from an assumption. Two other simulators take part of the image statistics from real data. For the simulated tomograms of the SHREC challenge, the Fourier amplitudes of the simulated projections were rescaled to those of a real reference at each spatial frequency (Gubins et al., 2020). *TomoSim* simulates filaments and shapes its noise by the power spectrum of a real tomogram, averaged over all directions (Scheible et al., 2021). This is the closest precedent of our noise field, and we return to it in Section 2.3.

Several cryo-ET simulators were tested on a task and not on the images themselves. Segmentation networks trained only on simulated tomograms were applied to segment real tomograms (Purnell et al., 2023). A denoising network was trained on simulated pairs of noise-free and noisy tilt images and then applied to real tilt series of lipid vesicles (Kim and Yang, 2026). Because these have no noise-free counterpart, the result was measured as the increase of contrast between vesicles and background. In another case, the test data were also simulated: a network that locates and classifies particles was trained on the output of a fast simulator and reached 92 % of the classification score when trained on physics-based simulations (Harar et al., 2025).

A physical phantom avoids the simulation entirely, because a specimen of known composition is imaged on a real microscope (Peck et al., 2025). Its images are real, but they have no noise-free counterpart, only a model.

The simulators described above are built for frozen specimens imaged in a transmission electron microscope. For biological FIB-SEM, we found no simulator. The closest work we found generates FIB tomography data of materials with a generative adversarial network, a network trained to produce images that a second network cannot tell from real ones (Sardhara et al., 2025). Its output is meant as training data for segmentation.

Our proposed tool PhantEM also combines a model of the specimen with a model of the image, but it takes both from real data: the specimen comes from the labels of a real volume (Section 2.2) and the noise from a measurement (Section 2.3).

### 2.2 Phantoms built from real data

A phantom, the noise-free model of a specimen, can be taken from real data instead of a geometric or atomic model. Its shapes are then those of a real specimen. For electron microscopy, we found two works of this kind that both use the real data in different ways.

The first uses a real image volume as the phantom. In an electron tomography simulator, a serial block-face SEM volume of brain tissue was converted from grey values to a density map and passed through a physical model of electron imaging (Wan et al., 2017). The simulator was built to compare methods of acquisition, alignment and reconstruction. Such a phantom keeps every structure of the specimen, but it also keeps the noise of the image it was taken from.

The second uses annotations of a real volume. In *TomoSim*, the simulated filaments follow the traces of actin filaments in a real tomogram (Scheible et al., 2021). Annotations contain no noise, but they contain only what was annotated, which depends on who annotated. For example, when three analysts outline the same cell nuclei in fluorescence microscopy images, two measures of the outlined shapes differ significantly in two of the three comparisons between analysts (Ruusuvuori et al., 2008).

PhantEM follows the second way and takes the geometry of the noise-free volume from the segmentation labels of a real volume. The labels contain information about the shapes, but no grey values. Where the first work obtains the image by simulating the microscope, this work measures the grey level of each label class, the range of spatial frequencies that the image contains, and the spectrum and level of the noise (Section 4.2) on the real volume. Structures that the labels do not contain can be added by the user (Section 4.2.5).

### 2.3 Generating synthetic noise

The noise of a synthetic image can be obtained in one of three ways: from a physical model, using assumptions, or being measured on real data.

In a physical model, the noise follows from the process that forms the image. *Parakeet* computes it from the counting statistics of the electrons and the efficiency of the detector at each spatial frequency (Parkhurst et al., 2021). For the scanning electron microscope, a model follows the signal through five conversion stages of the detector, each with Poisson statistics, and gives the signal-to-noise ratio after each stage (Timischl et al., 2012). Its predictions agreed with measurements for three of the four stages that could be tested. The model describes the signal at one point of the specimen, so it says nothing about the correlation between pixels.

When the noise is assumed, the authors choose its form. *PolNet* adds Gaussian noise to the tilt images, at a signal-to-noise ratio drawn from a chosen range (Martinez-Sanchez et al., 2024). To train the cryo-ET network *IsoNet*, images of two-dimensional Gaussian noise were back-projected into volumes through an assumed reconstruction (Liu et al., 2022). A version of BM3D for correlated noise, in which neighboring pixels are not independent, was tested on white noise that had been convolved with eight kernels defined by hand (Mäkinen et al., 2020).

If the noise is measured on real data, the measurement is usually its power spectrum. Noise with the same spectrum is then generated from white Gaussian noise, which is independent from pixel to pixel. The white noise is filtered with the square root of the spectrum, and the result is Gaussian noise with that spectrum (Rice, 1944; Galerne et al., 2011). Two choices remain in this construction. The first is whether the spectrum is used as measured, or after a fit with analytical functions. The measured spectrum applies to any data, but it passes on the statistical fluctuations of the measurement (Penczek, 2010). The second case is the histogram, because the generated noise is Gaussian even when the measured noise is not. A variant of this approach reproduces the histogram of the measured sample exactly and its spectrum approximately by alternating between the two (Schreiber and Schmitz, 1996). It extends an earlier method that adjusts the histogram once (Theiler et al., 1992). We test a fitted spectrum and this variant in Section 5.1.

In single-particle cryo-EM, the measured spectrum first served the analysis of images. The refinement of a structure assumes Gaussian image noise. This noise was first taken as white (Sigworth, 1998) and later given one variance per spatial frequency, the same in all directions (Scheres, 2012). The variance is estimated during the refinement from the difference between the images and the current structure (Scheres, 2012), or from background areas around the particles (Penczek, 2010). The refinement of tomographic data uses the same model (Zivanov et al., 2022).

The measured spectrum was then also used to produce data. Simulated test particles received Gaussian noise with the spectrum estimated from the experimental data (Scheres, 2012). In a test for overfitting, the part of real particle images beyond a chosen resolution was replaced by noise (Chen et al., 2013). This noise should have the power spectrum of the data and preferably also its correlation between pixels. It was therefore taken from featureless areas of the same micrographs or generated by randomizing the phases of the images, which both gave the same result.

The same construction is used for tomographic volumes. In cryo-ET, *TomoSim* adds Gaussian noise with the spectrum of a real tomogram, averaged over all directions (Scheible et al., 2021). In computed tomography, it simulates scans at a lower dose. In one study, white noise was given a correlation that was measured on a uniform phantom and a level that was measured in a uniform region of the patient image (Britten et al., 2004). Two radiologists found little difference between the simulated images and real scans at the lower dose. In another, the noise was filtered with a spectrum predicted from a model of the reconstruction, and the result agreed visually with a real low-dose scan in the one case that was compared (Divel and Pelc, 2020).

Real noise can also be used without a spectrum. A generative network was trained on noise patches taken from cryo-EM micrographs (Li et al., 2022), and particles were projected onto real micrographs of frozen buffer without specimen (Noble, 2024). The second is close to the transplant we test in Section 5.1, in which the voxels of a region without specimen are copied into the synthetic volume.

Whenever the electron microscopy works above use a measured spectrum, it is one value per spatial frequency, averaged over all directions. Noise with such a spectrum has the same correlation in every direction. In a tomogram or a FIB-SEM volume, however, the correlation depends on the direction: a tomogram lacks the directions that its tilt series does not cover, the correlation between slices differs from the correlation within a slice, and FIB-SEM images can show banding, stripes of brighter and darker intensity across the image. Our work therefore uses the same Gaussian construction with the full three-dimensional spectrum of a noise-only crop, a region of the data without specimen, and does not average over directions (Section 4.2.2).

### 2.4 Validation of synthetic data

Two criteria are used to assess the quality of synthetic data: the first is whether the data are like real data, and the second is whether methods behave on them as they do on real data. Both have been worked out most fully for synthetic images of cells in fluorescence microscopy.

For the first question, statistics of the images are compared between synthetic and real images. For simulated cell nuclei, these were intensity histograms, frequency content and texture features (Svoboda et al., 2009). For images of single cells, the texture was compared only on small regions inside the cell, to keep the background noise out of the comparison, and its distributions in real and synthetic images did not differ significantly in all but one case (Sorokin et al., 2018). Such a comparison needs a reference, because two sets of real images do not agree perfectly either. One study therefore reported the similarity between real and synthetic images next to the similarity between two random subsets of the real images (Nečasová and Svoboda, 2019). On a scale on which 1 means identical, the two real subsets reached 0.65 to 0.80, and synthetic against real reached 0.16 to 0.58.

A match in such statistics does not show that synthetic data are like real data in other respects. Different structures can have the same two-point statistics, and with them the same power spectrum (Jiao et al., 2007). For generative models, measures of how well the generated images fit the real ones did not predict the accuracy of a classifier trained on the generated images (Ravuri and Vinyals, 2019). The likelihood of a generative model and the visual quality of its images are also largely independent of each other (Theis et al., 2016).

A test that does not depend on a chosen statistic asks whether synthetic and real data can be told apart. In the classifier two-sample test, a classifier is trained to separate two samples, and its accuracy on previously unseen data is compared with pure chance (Lopez-Paz and Oquab, 2017). The measures used in Section 4.4 are of this kind: a neural network and a classifier that is limited to the power spectrum are trained to separate the noisy volume of a pair from the real data. Each result is compared with the result of the same classifier on the left and the right half of the real data, which follows the comparison between real subsets described above (Nečasová and Svoboda, 2019). The classifiers were also applied to four synthetic volumes that are wrong by design, to check that such volumes are detected (Sections 4.4 and 5.4).

For the second question, the common test trains a model on synthetic data and applies it to real data, as first proposed for generated time series (Esteban et al., 2017). In microscopy, this approach has been used for segmentation and denoising. A segmentation network trained only on generated fluorescence images scored on real images like a network trained on real ones (Eschweiler et al., 2024). The cryo-ET examples are described in Section 2.1 (Purnell et al., 2023; Kim and Yang, 2026). In the Cell Tracking Challenge, the direction was reversed: methods were applied to data modalities they had not been trained on, and they scored low on two simulated datasets, which the authors suggest could be explained by the different image properties of simulated data (Maška et al., 2023).

A benchmark is used to compare methods, so what has to carry over from synthetic to real data is the comparison. In one form of this test, the same methods are run on both datasets, and their scores are compared. Two object trackers scored within 0.5 % on real videos and on synthetic copies (Gaidon et al., 2016). A weaker form compares only the order of the methods. This was proposed for synthetic tables of patient data, which are judged by whether predictive models rank in the same order on them as on the real data (Jordon et al., 2019). The measure is meant for researchers who have only the synthetic data and want to choose the best method on them.

For noise models, the methods in these tests are denoisers. A denoiser trained on synthetic Gaussian noise scored lower on real camera noise than one trained on real noisy images (Abdelhamed et al., 2018). A learned model of camera noise was then tested by the likelihood of real noise under the model and by a denoiser trained on its samples (Abdelhamed et al., 2019). On real noisy images, this denoiser scored higher than denoisers trained on Gaussian noise or on the noise model of the camera.

In this work, we use the order of the reference methods as test criterion. A fixed set of six denoisers, which we call the panel, is run on every pair. Their order is compared between the pairs of each volume and, for one volume, with their order on real data (Section 4.6).

### 2.5 Denoiser panel

The six denoisers of our panel differ in what they assume about the noise. The median and the Gaussian filter smooth the image without a model of the noise. Non-local means (Buades et al., 2005) and BM3D (Dabov et al., 2007) were designed for white Gaussian noise and take its standard deviation as a parameter.

Noise2Void (Krull et al., 2019) is a network trained on the noisy image alone. It predicts each pixel from its neighbors with the pixel itself hidden, which removes the noise only if the noise of a pixel is independent of its neighbors. If the noise is correlated, the neighbors predict a part of it, and this part stays in the output (Broaddus et al., 2020). The authors of Noise2Void showed this on microscopy images, in which a striped pattern remained after denoising (Krull et al., 2019). Structured Noise2Void (Broaddus et al., 2020) also hides the neighbors along the direction of the correlation, which the user reads from the noise of an empty region of the image. On images with noise correlated along one axis, it removed noise that Noise2Void had left in. The six denoisers thus respond differently to correlated noise, and a benchmark that keeps the correlation of the real noise tests these different assumptions.

Noise2Noise needs no noise-free image either: it trains a network on two noisy images of the same content whose noise is independent (Lehtinen et al., 2018). In cryo-EM and cryo-ET, both images come from one acquisition. The frames recorded at each exposure are split into two sets, and each set gives one image or, after reconstruction, one tomogram (Buchholz et al., 2019; Bepler et al., 2020). Two such half reconstructions make a comparison of denoisers possible on real data, where no noise-free volume exists. For one volume, we score the panel on one half against the other, with a Noise2Noise network trained on both halves as a reference (Section 4.6).

### 2.6 Contributions

Parts of this work are based on ideas from the literature described above: the specimen comes from annotations of a real volume, as it does for the filaments of *TomoSim* (Section 2.2). The noise is Gaussian noise with a measured spectrum, a construction that is used in cryo-EM and in computed tomography (Section 2.3). The pairs are tested by a classifier that is read against a reference between real images, and by the order of a set of methods (Section 2.4).

To our knowledge, two novel aspects of our work have not been described before for benchmark data in volume electron microscopy. The first concerns the noise: the spectrum is the full three-dimensional spectrum of a noise-only crop, without an average over directions, for both cryo-ET and for FIB-SEM. For biological FIB-SEM, we found no published measurement of a noise spectrum. The second concerns the test: the classifier test and the order of a panel of denoisers are applied to the same pairs. For one volume, the order is compared with the order on real data.

## 3. Data

### 3.1 Requirements on the data

PhantEM builds a benchmark pair, a noisy volume and its noise-free counterpart, from three input files: a raw volume, a label volume, and a noise-only crop (4.1).

#### Raw volume

The pair is measured, built and scored inside a window, which is the raw volume or a sub-volume of it. The window should contain only the specimen and the ice or resin around it. A carbon edge, the substrate or a crack is usually not labeled, so the pair cannot reproduce it.

#### Label volume

The label volume assigns a label to every structure or region of the window, so that different structures carry different labels. The noise-free volume is drawn from these labels and can only be as precise as they are. In the public label volumes we used, the labels deviated from the raw volume in three ways. Small structures such as ribosomes often had no label. On one volume, a single label covered two regions that look different in the raw volume. Where a label boundary did not follow the visible structure, it differed in position or in width (5.2).

#### Noise-only crop

The noise-only crop is an image stack that contains only noise and no specimen. In cryo-ET, this is a region of the tomogram, the reconstructed volume, that holds no specimen. Such a region is the ice beside a cell, or the space above or below a lamella, which is a thin slab milled from a frozen cell. In FIB-SEM, it is a region of embedding resin outside the cell. The noise of the pair is synthesized from the power spectrum of the crop, which gives the strength of the noise at every spatial frequency and in every direction (4.2.2). A structure inside the crop would therefore be reproduced as noise in the whole pair, so the crop should lie at a distance from the specimen and away from carbon edges, cracks and gold beads. The crop can come from any acquisition whose noise the pair is meant to carry. We cut seven of our eight crops from the same tomogram or image stack as the raw volume, because each pair was meant to imitate that volume, and one crop from another tomogram of the same dataset (Table 1). The intensity scale of the crop need not match that of the raw volume, because the synthesized noise is rescaled to the noise level of the window (4.2.2). The size of the crop sets how finely the spectrum is sampled. Our crops measure 128 to 370 px in plane and 23 to 100 slices in depth.

**Table 1.** Datasets. Sizes are given as z × y × x in voxels. The window is the part of the raw volume in which the pair is measured, built and scored (3.1). The noise-only crop is the stack from which the noise is synthesized (4.2.2), listed with its size and its position. The labels column gives the source of the label volume, the number of labeled classes in the window and the share of the window that is background. Background is the voxels without a label in cryo-ET and the extracellular space class in FIB-SEM (3.2). The classes of every volume are listed with their shares in Supplement S1, which also gives the coordinates of every window and crop in its source tomogram. The tomograms were reconstructed by weighted back-projection (WBP) or by the simultaneous iterative reconstruction technique (SIRT). The tomogram of CZ-C.rein is corrected for the contrast transfer function (CTF) of the microscope and exposure-filtered, which means that each tilt image was filtered according to the electron dose it had received. The deposition of CZ-HEK293T marks its tomogram as CTF-corrected and as filtered but does not name the filter.

| **volume** | **specimen** | **modality, reconstruction** | **source, accession** | **license** | **voxel size (nm)** | **raw volume** | **window** | **noise-only crop: size, position** | **labels** | **half reconstructions** |
|---|---|---|---|---|---|---|---|---|---|---|
| CZ-B.bact | *Bdellovibrio bacteriovorus* HD100, attack-phase whole cells (Kaplan et al., 2023) | cryo-ET, WBP | CZ CryoET Data Portal dataset 10155, run 7981, tomogram 52305 at 20 Å | CC0 | 2.0 | 160 × 500 × 500 | 120 × 400 × 400 | 100 × 200 × 200, ice, lower left of the tomogram, beside the cell | deposited ground-truth masks; 5 classes, background 35 % | no |
| CZ-C.rein | *Chlamydomonas reinhardtii*, cryo-plasmaFIB lamella (Kelley et al., 2026) | cryo-ET, WBP (IMOD), 3D CTF correction by phase flipping, exposure-filtered | image: EMPIAR-11830 (DOI 10.6019/EMPIAR-11830), file data/ctf3d_bin4/3.rec; labels: CZ CryoET Data Portal dataset 10301, run 14070 | CC0 | 0.784 | 64 × 512 × 512 | 64 × 512 × 512 | 100 × 192 × 192, region of the tomogram without specimen, 140 slices from the window in z | deposited automated masks (CNN and MemBrain-seg predictions, no ground truth), moved by a rigid transform from the portal tomogram onto the EMPIAR reconstruction; 11 classes, background 0 % | no |
| CZ-E.hellem | *Encephalitozoon hellem*, dormant spores, cryo-FIB milled (Usmani et al., 2025) | cryo-ET, SIRT (Protomo) | dataset 10438, run 15937, tomogram 16252 | CC0 | 2.638 | 40 × 202 × 321 | 40 × 176 × 288 | 23 × 150 × 150, ice beside the spores; 26 % of the crop lies inside the window, in unlabeled ice | deposited ground-truth masks plus three classes of the spore interior labeled by us; 11 classes, background 54 % | no |
| CZ-S.pombe | *Schizosaccharomyces pombe*, cryo-FIB lamella, defocus (de Teresa-Trueba et al., 2023) | cryo-ET, WBP | dataset 10000, run 242, tomogram 622; EMPIAR-10988 | CC0 | 1.349 | 33 × 400 × 787 | 33 × 384 × 384 | 100 × 300 × 300, region without specimen in another tomogram of the dataset (run 241, tomogram 621) | deposited ground-truth masks plus two automated membrane masks; 7 classes, background 6 % | no |
| CZ-HEK293T | NPC1-deficient human HEK293T cells, cryo-FIB lamella (CZ Imaging Institute, no publication) | cryo-ET, WBP (AreTomo3), deposited as filtered and CTF-corrected | dataset 10456, run 18799, tomogram 22058, deposition CZCDP-10337 | CC0 | 1.4985 | 100 × 399 × 399 | 100 × 399 × 399 | 80 × 370 × 370, region of the tomogram above the cell that holds no specimen | combined by us from the deposited annotations: membrane (automated segmentation), lysosome and mitochondrion masks, ribosome and microtubule points stamped at 130 and 125 Å radius; 5 classes, background 82 % | yes, even/odd frame split |
| COSEM-macrophage-2 | THP-1 derived human macrophage, jrc_macrophage-2 (Xu et al., 2021) | FIB-SEM | OpenOrganelle, DOI 10.25378/janelia.13117745 | CC-BY-4.0 | 4.0 (z 3.36) | 256 × 256 × 256 | 64 × 256 × 256 | 100 × 200 × 200, embedding resin outside the cell | COSEM ground truth; 9 classes, background 33 % | no |
| COSEM-jurkat-1 | human Jurkat T cell, jrc_jurkat-1 (Xu et al., 2021) | FIB-SEM | OpenOrganelle, DOI 10.25378/janelia.13114259 | CC-BY-4.0 | 4.0 (z 3.44) | 500 × 250 × 500 | 64 × 240 × 240 | 100 × 128 × 128, embedding resin outside the cell | COSEM ground truth; 10 classes, background 26 % | no |
| COSEM-hela-2 | human HeLa cell, jrc_hela-2, ground-truth crop 3 (Xu et al., 2021) | FIB-SEM | OpenOrganelle, EM DOI 10.25378/janelia.13114211, labels DOI 10.25378/janelia.13108343 | CC-BY-4.0 | 4.0 (z 5.24) | 250 × 400 × 400 | 250 × 400 × 400 | 100 × 200 × 200, embedding resin left of the cell, within the window’s z range | COSEM ground truth, crop 3; 18 classes, background 0 % | no |

In cryo-ET, the crop has a second use. A tomogram is reconstructed from a tilt series, a set of images recorded over a limited range of tilt angles. This range is measured from the crop, where it shows as a change of the noise power with direction between the image plane and the z axis (4.2.3). A crop from another tomogram therefore brings the tilt range of that tomogram into the pair. A crop with few slices resolves the change poorly. One of our crops had 23 slices, which was too few, and we defined the tilt range of that volume instead by hand (5.2).

### 3.2 Datasets

We built pairs for eight volumes, five from cryo-ET and three from FIB-SEM (Table 1). The cryo-ET volumes are datasets of the CZ CryoET Data Portal (Ermel et al., 2024) and in this publication have names that begin with CZ. The FIB-SEM volumes come from OpenOrganelle (Xu et al., 2021) and have names that begin with COSEM. Both sources deposited labels with their image volumes. For *CZ-C*.*rein*, we took the labels from the portal and the image from the Electron Microscopy Public Image Archive (Iudin et al., 2023), where the authors deposited another reconstruction of the same tilt series. The voxel size ranges from 0.78 to 4.0 nm in the image plane. The cryo-ET specimens are whole cells and lamellae, and the FIB-SEM specimens are resin-embedded cells. The window is the whole raw volume on *CZ-C*.*rein, CZ-HEK293T* and *COSEM-hela-2* and a sub-volume on the other five.

The five tomograms differ in how they were reconstructed and processed (Table 1). Four were reconstructed by weighted back-projection and the tomogram of *CZ-E*.*hellem* by an iterative method. The tomograms of *CZ-B*.*bact, CZ-E*.*hellem* and *CZ-S*.*pombe* are deposited without further processing. The tomogram of *CZ-C*.*rein* is corrected for the contrast transfer function (CTF) of the microscope, and its tilt images were filtered according to the electron dose they had received. The deposition of *CZ-HEK293T* marks its tomogram as CTF-corrected and as filtered but does not name the filter.

For *CZ-HEK293T* we also split the deposited raw frames into even and odd frames and reconstructed each set separately. The two half reconstructions show the same structure with independent noise, so they serve as a reference on real data (4.4, 4.6, 5.1).

The labels differ between the two sources. On the FIB-SEM volumes, every voxel of the window carries a label, with the membrane and the lumen of an organelle as separate classes. The resin outside the cell is labeled as extracellular space and is the background of these volumes. On the cryo-ET volumes, the labels mark the structures, and the voxels without a label are the background around them. This background is ice, and on some volumes also the cytosol between the labeled structures. Table 1 gives the share of the background in each window. Ribosomes are labeled on two volumes, as an automated mask on *CZ-C*.*rein* and as deposited points on *CZ-HEK293T*. Apart from these, the labels do not describe what a class contains at a smaller scale, such as the ribosomes and the grain of a cytosol or the content of a lumen. This content is added when a pair is built (4.2.4, 4.2.5).

Most of the deposited labels are ground truth, which means masks drawn or checked by an annotator. The labels of *CZ-C*.*rein* are predictions of automated segmentation, as are two membrane masks of *CZ-S*.*pombe* and the membrane mask of *CZ-HEK293T* (Table 1). The labels of *CZ-C*.*rein* were deposited for the tomogram of the portal, which differs from the reconstruction we used by a shift and a rotation of 2 degrees. We measured this rigid transform between the two volumes with a residual below 0.2 voxel and applied it to the labels, so the image was not resampled. On *CZ-E*.*hellem* the deposited masks cover the spore wall, the plasma membrane, the polar tube and two organelles, but they leave the spore interior unlabeled like the ice outside. We labeled the interior by hand as three classes. On *CZ-HEK293T* the annotations are deposited as separate masks and points, which we combined into one label volume (Table 1).

## 4. Methods

Part A describes the tool and how we used it to make the pairs of this paper (4.1 to 4.3). Part B describes how the pairs are judged (4.4 to 4.6).

### 4.1 Overview

PhantEM generates benchmark pairs of noisy and noise-free image volumes. Three input files are required: a raw volume, a corresponding label volume, and a noise-only crop, which is an image stack that contains noise and no specimen (3.1). For the noise-free volume, which we call the clean volume, measurements on the raw volume are combined with spatial information of the label volume and user decisions. A noise field is synthesized from the noise-only crop and then added to the clean volume to create the noisy volume of the pair.

### 4.2 Flow diagram

The complete workflow to arrive at the benchmark pair from the input data can be depicted in a single flow diagram (Fig. 1). Every node in the diagram is one of two kinds: a *measured* node takes a measurement on the raw volume and applies a fixed rule based on the result, while a *judgement* node is a declaration to be made to obtain information that cannot easily be measured from the data, such as unlabeled structures or class roles and names.

**Figure 1.**
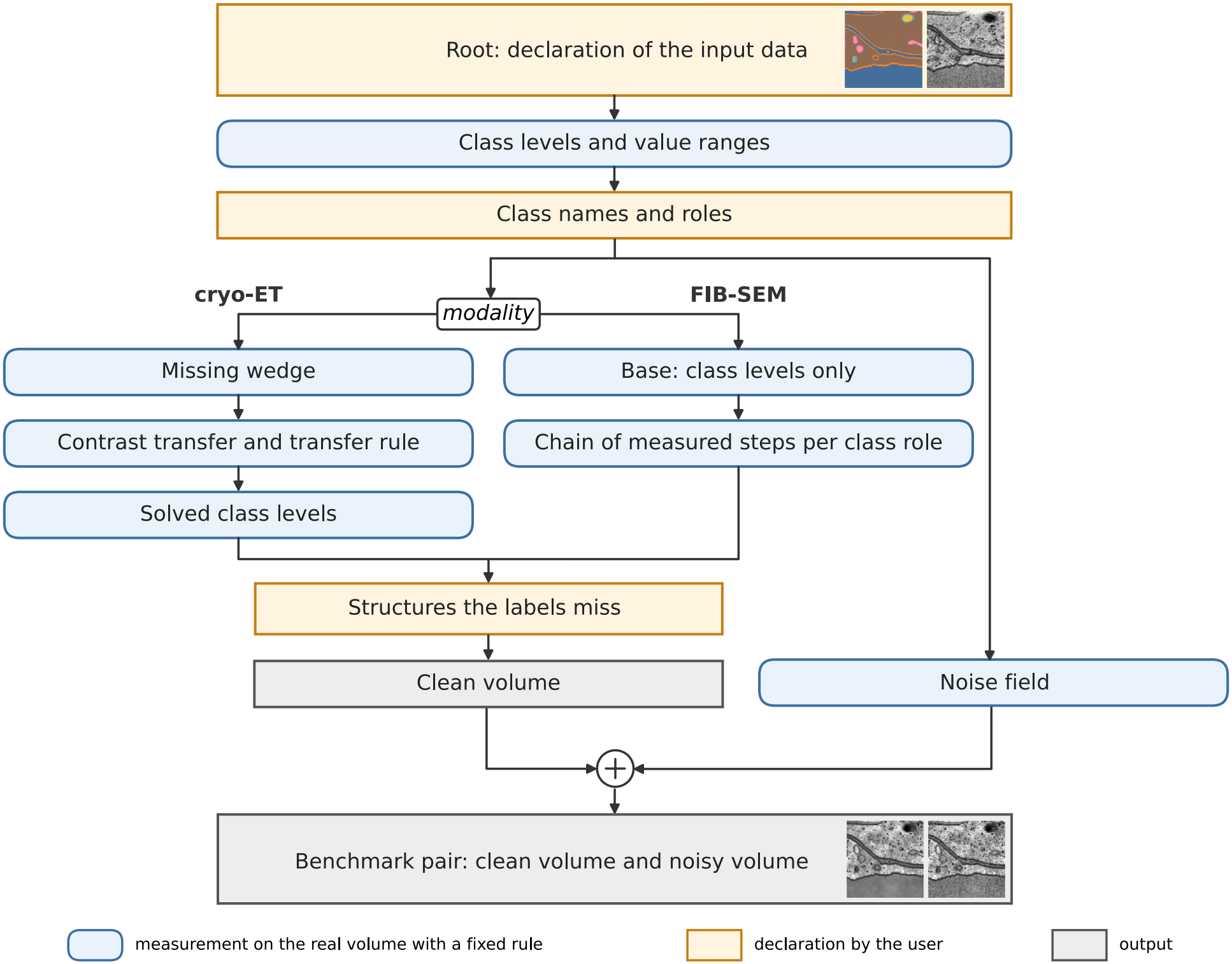
The PhantEM flow diagram. Blue nodes are measured nodes, which take a measurement on the raw data and apply a fixed rule. Orange nodes are judgement nodes, in which the user declares what cannot easily be measured. The clean volume is built in different steps for cryo-ET and FIB-SEM. The noise field is made in the same way for both and is added to the clean volume to give the noisy volume. The images show one slice of *COSEM-macrophage-2*: the labels and the raw volume at the top, the clean and the noisy volume of the tuned pair at the bottom.

#### 4.2.1 Root: declarations and class roles

At the root of the flow diagram, the user declares five inputs (Fig. 1): the raw volume, the label volume, a noise-only crop, the voxel size and the modality. The label volume carries one mutually exclusive integer label per voxel, and the noise-only crop is a region without specimen, in the tomogram for cryo-ET and in the embedding resin for FIB-SEM (3.1). The crop is usually cut from the tomogram or image stack of the raw volume, but it can also come from a different image volume. Cryo-ET takes one optional declaration, the tilt axis and the tilt range, which are measured by default (4.2.3). Once the labels are read, the class levels are measured from the mean intensity of every class in the raw volume, and the value ranges for the controls of the judgement nodes (4.2.5) are calculated.

The user then gives each class a name and a role. The roles differ between the modalities. For cryo-ET, there are three roles. The *matrix* class is the class on which the noise level of the real window is measured (4.2.2). It should be large and hold as little structure as possible, as the ice around a cell does. The *interior* class is the class of the cell interior. The interior variants of the discriminators and the texture statistics are computed inside it (4.4, 4.5). If no class is given this role, the *matrix* class is used. All other classes take the role “*other* “. For FIB-SEM, the roles are *membrane* (with or without a double-membrane flag), *lumen, cytosol, extracellular space, nucleoplasm* and *other*, which the FIB-SEM chain all treats differently (4.2.4). The noise level is measured on the *cytosol* class, as it is on the *matrix* class in cryo-ET. The *cytosol* class is also the interior class of a FIB-SEM volume.

#### 4.2.2 Noise field

The noisy volume of a pair is the clean volume plus a noise field. The field is synthetic Gaussian noise with two properties taken from the real data: the shape of its spectrum comes from the noise-only crop, and its amplitude is matched to the real window. The spectrum is three-dimensional and not radially averaged, so the anisotropy of the real noise is kept, including the missing wedge in cryo-ET, the correlation between slices, and any banding.

##### Shape

The 3-D power spectrum of the noise-only crop is measured as a periodogram. The mean of each slice is removed, the crop is tapered using a Tukey window with parameter 0.1 along z and a Hann window in the xy plane, and the squared magnitude of its Fourier transform is taken. The spectrum is interpolated log-linearly onto the Fourier grid of the target volume. The final noise field is then generated by filtering white noise: fresh white Gaussian noise is transformed, multiplied by the square root of the spectrum, and transformed back (Rice, 1944). This is the standard construction of Gaussian noise with a prescribed spectrum (Galerne et al., 2011).

##### Amplitude

The noise level of the real data often differs from that of the noise-only crop. The noise field is therefore rescaled to the real data: the noise level is read in a high-frequency band, 0.35 to 0.5 cycles per pixel (cyc/px), where the power of the raw volume is dominated by noise. The in-plane power in this band in the real window is divided by that in the noise-only crop. The field is multiplied by the square root of this ratio, so that its power in the band equals that in the real window. To keep structure out of the measurement, the real-window power is taken on one class only, the *matrix* class in cryo-ET and the *cytosol* class in FIB-SEM, eroded by 3 px in each slice. If this class covers less than 5 % of the window, the entire window is used instead.

The noise field is Gaussian and has no separate term for banding, because banding is part of the measured spectrum. We checked both points on the noise-only crops (Supplement S2). A banding component was found in the three FIB-SEM crops, where it holds 0.2 to 2.3 % of the noise variance, and in none of the cryo-ET crops. The grey values are close to a Gaussian distribution in seven of the eight crops. In the crop of *CZ-B.bact* they have heavier tails, which a Gaussian field does not reproduce. The field is added at the same strength in every class. We did not test whether the strength of the real noise changes with the local grey level.

A benchmark pair can be built with one or more noise realizations. We tested four alternatives to the noise field: white noise, a fitted parametric spectral model, a surrogate that keeps the histogram of the crop exactly and its spectrum approximately (iterative amplitude-adjusted Fourier transform), and a transplant of the noise-only crop’s own voxels. The comparison is shown in Results 5.1.

#### 4.2.3 Cryo-ET measured nodes

The cryo-ET branch has three measured nodes (Fig. 1): the missing wedge, the contrast transfer and the class levels. Each assigns one property of the real tomogram to the clean volume. The branch ends with a clean volume that has the missing wedge and the class means of the real tomogram, and its band-pass where the transfer rule applies it.

##### Missing wedge

A tomogram samples Fourier space only along the directions of its tilt series. In the plane perpendicular to the tilt axis, the sampled set is a fan, and its complement is the missing wedge. A clean volume without this wedge would be sharper along z than any real tomogram, so the clean volume is given the wedge of the real data. The wedge is measured from the noise-only crop’s own 3-D spectrum: reconstruction noise exists only in the sampled region, so the spectrum shows the fan directly. The angular power profile is taken in two candidate planes, one perpendicular to each in-plane axis, at in-plane radii from 0.08 to 0.40 cyc/px. The plane that shows the fan identifies the tilt axis. The edges of the fan are read where the profile falls to half its central plateau. The clean volume is then filtered with the measured angular profile itself, as a soft weight with apodized edges. We call this weight the wedge filter. When the user declares a tilt range at the root (4.2.1), a fan of the declared range is used as the wedge filter instead.

##### Contrast transfer

The power spectrum of a reconstructed tomogram has the shape of a band-pass. Low spatial frequencies are attenuated because the tilt images are phase contrast images, which transmit almost no contrast at zero frequency. A reconstruction by weighted back-projection attenuates them further with its ramp filter. The intensities of large objects are therefore close to the mean, while boundaries carry most of the contrast. High spatial frequencies that carry the fine detail are lost due to binning and reconstruction. The frequencies between them pass. We call this band-pass the transfer of the tomogram. The clean volume starts without it because the renderer draws every class at a flat grey at the class mean. The transfer node measures the band-pass of the raw volume and applies it to the clean volume. The band-pass is described by a curve *T* (*k*) that gives, for every spatial frequency *k*, the fraction of the contrast that survives:

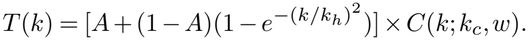

The first factor is the low-frequency side. It rises from *A* at *k* = 0 to 1 at frequencies well above *k*_*h*_. *A* is the transmission of the broadest content, the fraction of its contrast that a large uniform body keeps. The knee *k*_*h*_ is the frequency above which the deposition transmits fully. The second factor is the high-frequency side, a cutoff at *k*_*c*_: *C* is 1 up to *k*_*c*_(1 − *w*), falls to 0 at *k*_*c*_(1 + *w*) along a half cosine, and is 0 beyond. The width *w* = 0.3 sets how gradual the edge of the cutoff is. *T* is applied to the 3-D spectrum of the clean volume, with the length of the frequency vector as *k*, within the fan of the wedge filter.

Three numbers are measured from the raw volume: *A, k*_*h*_ and *k*_*c*_. The cutoff *k*_*c*_ is read from the power spectrum of the raw volume. It is the frequency at which the power of the raw volume above the noise falls to a quarter of the noise power. *A* and *k*_*h*_ are fitted where the band-pass shows the largest effect: at the boundaries of the labeled classes. There, a low *A* shows as a large body fading toward the mean grey with distance from its edge, and *k*_*h*_ sets how fast it fades. For the fit, the wedge filter and a candidate *T* are applied to a flat-grey version of the labels. The result is compared to the raw volume as boundary profiles: for every class, the mean grey as a function of the distance from the class boundary, inside and outside, out to 100 nm. The candidate whose profiles match the real profiles best gives *A* and *k*_*h*_.

##### Transfer rule

This rule decides whether the measured transfer is applied. It compares how well the flat-grey model fits the real profiles with the transfer and with the wedge filter alone. The explained fraction is

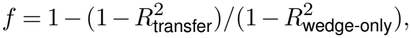

with weighted *R*^2^. The transfer is only applied if *f* is at least 0.2. The numbers are shown to the user, who may override the decision. All four parameters, *A*, the knee, the cutoff and the width, can be set by hand at the judgement nodes (4.2.5).

##### Class levels

The high-pass of the transfer attenuates the low frequencies that correspond to the class means, so the measured levels that are rendered and passed through the wedge and the transfer come out too flat. The levels that enter the renderer are therefore solved so that the pipeline output reproduces the class means of the raw volume. This fixes the differences between the class levels. A constant is then added to the clean volume so that its mean inside the window equals the mean of the real window, whether the transfer is applied or not.

##### Output

The clean volume is the class levels rendered from the label volume and passed through the wedge filter and, where applied, the transfer. At this point it contains no objects, no membranes and no texture. Its resolution is set by the cutoff of the transfer. When the transfer is off, the render is blurred with a Gaussian of 0.85 px instead. All fixed constants of the measured nodes are listed in Supplement S3.

#### 4.2.4 FIB-SEM measured nodes

The FIB-SEM branch has no wedge and no transfer (Fig. 1). Its clean volume starts as a render of the measured class levels only, without objects or texture and blurred with a Gaussian of 0.85 px. We call this render the base. Everything below the label scale is added by a chain of measured steps. Each step applies one tool to the classes of one role and is measured on the raw volume against the current clean volume with the noise field added. Roles absent from the volume are skipped.

The chain contains the following seven tools:

- The *membrane tool* measures the cross-section profile of a membrane class on the raw volume and imposes it on the label, including a 6 px skirt outside the label.
- The *level tool* sets a class to the mean of its label interior, eroded by 2 px, so that membrane labels bleeding into thin labels do not pull their level down.
- The two *population tools*, for ribosomes and for small dots, find dark spots with a Laplacian-of-Gaussian filter, which responds to round spots of one size. A spot is a maximum of the filter response that lies above a threshold, given in standard deviations of the response. The *ribosome tool* uses a filter width of 2 px and a threshold of 4 standard deviations. It keeps a spot only if its centre is darker than a shell of 6 px around it by a set depth. It measures the number of spots and their clustering, which is the share of spots that lie in clusters and the radius of a cluster, against a random placement. The *small-dot tool* uses a width of 1.2 px and a threshold of 2.5 standard deviations. It counts the spots in four bins of depth and places two populations without clustering. Each population is calibrated to the raw volume in two correction rounds.
- The *texture tool* compares the object-free spectrum of a class in the raw volume with that of the current clean volume, and adds a 3-D Gaussian field whose radial spectrum is tuned to match the masked, filtered spectrum of slice patches against the real ones. The field is fitted once and is not refitted against the assembled clean volume, so the texture of the clean volume stays weaker than that of the raw volume. This is intended: when we let the chain close the remaining difference by itself, it often closed it with the wrong component, for example with more objects where texture was missing, or with texture where objects were missing. The chain therefore approaches the raw volume from below, and the user adds what they determine missing at the judgement nodes (4.2.5).
- The *slow-field tool* does the same for the low-frequency power below k = 0.05 cyc/px.
- The *double-membrane tool* modulates the contrast along a membrane band with a smooth field. It measures the contrast of the real band on stretches of 12 px and chooses the smoothness of the field from 3, 6 and 12 px.

The steps run in this order:

1. Membrane classes: the *membrane* tool. Classes flagged as double membranes are processed separately.
2. Lumen, extracellular, nucleoplasm and other classes: the *level* tool.
3. Cytosol: *ribosomes*, detected at a depth of 30 grey units below their surroundings (scaled per volume), placed at a calibrated contrast and keeping objects that are already placed; then *small dots*, with the *cytosol* level set by the mode of its histogram, its most common grey value; then *texture* and *slow field*.
4. Lumen classes: *small dots* and a *slow field* only run if the class has at least 50,000 voxels in the window; *texture* runs always.
5. Extracellular, nucleoplasm and other classes: *texture*; a *slow field* if the class has at least 50,000 voxels.
6. Double-membrane classes, last: the *double-membrane* tool, followed by the *texture* tool at half strength.

A class too small for spectrum patches takes the spectrum shape of the next larger measurable class at its own amplitude (the so-called *donor rule*).

The membranes, levels, textures, slow fields and the double membrane are added directly to the base. The ribosome and small-dot populations are calibrated as count or coverage, radius, contrast and clustering, and added to the class objects of the configuration.

#### 4.2.5 Judgement nodes

Every judgement node asks the same question: what does the real slice show that no label covers? The user answers with controls that act per class (Fig. 1):

- Object populations, small or large, each with a coverage, a radius range, a contrast and an overlap flag.
- Membranes, with a thickness and a contrast.
- The class level.
- Cryo-ET only: the four parameters of the transfer (A, knee, cutoff, width) and its switch.
- FIB-SEM only: the switch of every chain step, the calibrated populations, and a texture field with a strength, a spectral slope and a corner frequency.

The judgement nodes add structure to the clean volume that the measured nodes produce. For cryo-ET, this volume holds the class levels alone (4.2.3). The declared objects and membranes are drawn into it before the wedge filter and the transfer are applied, so that they pass through both. For FIB-SEM, the chain of 4.2.4 has already added membrane profiles, textures and slow fields. The object populations, those calibrated by the chain and those the user declares in addition, are drawn into its output. In both modalities, the noise field of 4.2.2 is added last.

An object population is a set of spheres with radii drawn from the declared range, placed at random inside the host class until they cover the declared fraction. Each sphere is drawn at the declared contrast, a positive or negative offset in grey units from the level of its class. The spheres of one population never overlap, so the contrast is drawn once and does not double where two objects meet. If the declared coverage cannot be reached because the spheres do not fit, the renderer shows the requested and the placed count side by side. The overlap flag lifts the no-overlap rule for populations that are meant to be packed, such as ribosomes in the cytosol. A membrane is a shell at the boundary of a class, drawn at the declared thickness and contrast.

The class level is the mean grey of the class as it is rendered. In cryo-ET, the level is set before the wedge filter and the transfer are applied, so the class mean of the finished clean volume differs from it. Adding dark objects to a class would lower that mean, so the flat render of the class is raised by the same amount, and the class mean stays at its level whatever structures are added or removed. The texture field of FIB-SEM is a random field with the declared spectrum, added inside the class at the declared strength. Like the objects, it leaves the class mean at its level. The field starts switched off, because the chain has already added a texture (4.2.4). It is the correction the user can make where the texture of the chain falls short. The transfer parameters and the switch override the measured transfer and the transfer rule (4.2.3). The FIB-SEM switches turn single chain steps off, and the calibrated populations can be corrected in coverage, radius and contrast.

#### 4.2.6 Browser application

The workflow is implemented in a browser application with four pages. The first page takes the declarations of the root node. The second is the class page, where every class gets its name and role. The third runs the measured nodes as one processing step and shows every measurement and every decision, including the numbers behind the transfer rule. The fourth is the judgement page, where the controls of 4.2.5 are set. It shows a preview next to the real slice, rendered on request through the full pipeline. The declarations can be saved to a configuration file, and the batch build renders the full volumes of the benchmark pair from that file. Screenshots of the four pages are shown in Supplement S4. PhantEM is implemented in Python 3.14 with NumPy 2.3, SciPy 1.16 and PyTorch 2.9. On a laptop (Apple M2 Max, 64 GB of memory), running the full pipeline on one of the volumes of this paper takes about 2 minutes for cryo-ET and up to about 8 minutes for FIB-SEM.

### 4.3 Benchmark pairs

Pairs for eight volumes were created, five cryo-ET and three FIB-SEM (Table 1), with the windows and noise-only crops listed there. Two pairs were built for every volume: the *untuned* pair is the product of the measured nodes alone – the flow diagram was carried out with the class roles declared and without any declared object population or membrane. For a cryo-ET volume, the untuned pair therefore holds no objects, no membranes and no texture. For a FIB-SEM volume, it is the output of the chain. The one exception is *CZ-E.hellem*, whose two pairs carry a declared tilt range of −48 to +48 degrees and a transfer switched on by hand against the rule (5.2). The *tuned* pair is the result of the workflow including user-defined declarations of what the labels miss. We made these declarations based on the preview of the judgement page and ran every measure of 4.4 to 4.6 afterwards. On two tuned pairs, we also set parameters of the transfer by hand (5.2). None of the pairs uses the texture field of 4.2.5. The *untuned* pair is the baseline that demonstrates the importance of the declarations.

The *matrix* role was applied to the ice or the unlabeled background on *CZ-B.bact, CZ-E.hellem* and *CZ-HEK293T*. The windows of *CZ-S.pombe* and *CZ-C.rein* hold almost no background, so the role went to the cytoplasm and to the nucleoplasm (Supplement S1). Two crops need a remark: the crop of *CZ-E.hellem* lies with 26 % of its voxels inside the window, in unlabeled ice. The crop of *CZ-S.pombe* comes from another tomogram of its dataset, whose tilt series covers −44 to +42 degrees where that of the volume covers −50 to +46. The wedge filter is measured on the crop, so both pairs of this volume carry the narrower range.

Each pair was built with three noise realizations, one per seed. Both pairs of every volume were scored by the measures of 4.4 and 4.5 and run through the denoiser panel.

### 4.4 Distinguishability from the real window: discriminators with ceilings

We used two methods to test if the synthetic volume be told apart from the real one. The noisy synthetic volume is compared with the real window of the raw volume through patches drawn from each. Both volumes are standardized with the mean and standard deviation of the real window such that a difference in contrast between them remains visible to the discriminator instead of being normalized away.

#### CNN discriminator

A small convolutional neural network (CNN) is trained to tell real 32×32 px patches from synthetic ones. The network is trained on patches from the lower half of the stack and scored on patches from the upper half, so that it is scored on parts of the volume it has never seen. Each volume contributes 12,000 patches from the lower half for training and 4,000 from the upper half for scoring, and the training runs for 6 epochs with three random seeds. The network has three convolution layers with 16, 32 and 64 channels, 3 × 3 kernels, ReLU activations and 2 × 2 max pooling, followed by global average pooling and one linear output. The score is the area under the receiver operating characteristic curve (AUC), averaged over the seeds. It is the probability that a randomly chosen real patch is rated more real than a randomly chosen synthetic one. An AUC of 0.5 means the discriminator cannot tell the volumes apart. An AUC of 1 means it is never wrong. An AUC below 0.5 occurs when a difference that the discriminator learned on the lower half of the stack does not hold in the upper half. We interpreted such values as 0.5. Both discriminators are trained and scored in this way on each of the three noise realizations of a pair (4.3). The value we report is the mean over the three realizations.

#### Spectrum-only discriminator

A logistic regression is fit to the same patches and split, using the log radial power spectrum of each patch, its mean, and its standard deviation as features. It shows how far texture statistics alone separate the volumes, but is blind to shapes, edges and arrangement, which is what the CNN sees in addition.

#### Interior variants

Over the whole window, the structures of the labeled classes dominate the decision. To test the unlabelled texture, both discriminators are also run on patches from the interior class alone (4.2.1), with patch centres at least 2 px from the class boundary. They are run once with 32 px patches and once with 16 px patches. At 16 px a patch holds mostly texture, because the labeled structures no longer fit inside it. Up to 6 px of a neighbouring class can still enter a patch at the class boundary.

#### Ceiling

An AUC is read against a reference measured on real data. For every volume, the same discriminator is trained to tell the left half of the real window from the right half, again trained on the lower half of the stack and scored on the upper half. The value it reaches is the AUC that regional variation of real content produces on its own. We call this the *ceiling*. A synthetic volume that scores at the ceiling is as different from the real window as one half of the real window is from the other. On *CZ-HEK293T*, a second reference exists: the raw frames of this volume were split into two sets and reconstructed separately. This gives two half reconstructions which show the same structure but independent noise. Both discriminators are also trained to tell the two half reconstructions apart, to test whether they react to the realization of the noise alone (5.4).

#### Controls

To confirm that the measures detect known faults, four deliberately wrong synthetic volumes were scored on *CZ-HEK293T* and *COSEM-hela-2*: one of class levels only, one without objects, one with wrong membranes, and one with white noise in place of the noise field. Their scores are reported in 5.4 and in Supplement S5.

### 4.5 Spot counts and texture statistics

The discriminators of 4.4 report whether the synthetic volume differs from the real one, not in which way. For this, we used two further measures. The first counts small dark spots, the specks the size of ribosomes and granules that labels rarely cover, and reports whether the synthetic volume has too few or too many. The second describes the texture inside the interior classes in two ways that a discriminator on patches cannot see well: whether the texture continues from one slice to the next, and how the grey values are distributed. Every measure is computed on the real window and on the synthetic volume in the same way. The count is reported as a ratio, the texture statistics side by side.

#### Spot count

Both volumes are filtered with a Laplacian of Gaussian, a filter that responds to a round spot of a given size and ignores larger and smaller structures. The width of the filter sets the size of spots it responds to. It is run at two widths, 2 and 4 px for cryo-ET and 1.5 and 2.5 px for FIB-SEM, so that spots of two sizes are counted separately. Every local maximum of the filtered volume is a candidate spot. Noise alone also produces local maxima, so a candidate counts only if it is stronger than noise. The maximum strength that noise can reach is measured by running the same filter on the noise-only crop, after the crop is scaled to the noise level of the real window as in 4.2.2. A candidate counts if it exceeds four standard deviations of that response. The measure is the number of spots in the synthetic volume divided by the number in the real window. A ratio of 1 means the synthetic volume has as many spots of that size as the real one, below 1 too few, above 1 too many.

#### Texture statistics

Two statistics describe the texture of the interior class (4.2.1). The first is computed on voxels at least 4 px from the class boundary, the second on voxels at least 2 px from it. The first asks whether the texture continues from slice to slice. The same region is compared in two slices a given distance apart, and the correlation of their grey values says how much of the texture persists over that distance. This is done for distances of 1, 2, 4 and 8 slices. Coarse texture persists over many slices, while fine texture changes from slice to slice, so the correlation is computed separately for coarse, medium and fine texture: in-plane frequencies below 0.05, from 0.05 to 0.15 and above 0.15 cyc/px. A synthetic texture that is as persistent as the real one gives the same correlations at every distance in every band. The second statistic is the shape of the histogram of the grey values in the interior: its mode, the most common grey value, and its skew, which states whether the tail of the distribution runs toward dark or toward bright. Dark objects in a brighter class pull the tail to the dark side, so a synthetic volume with too few or too weak objects has a histogram that is too symmetric. Both statistics are reported for the real window and the synthetic volume side by side in Supplement S6.

### 4.6 Denoiser panel

To put the benchmark pairs to use, a denoiser is run on the noisy volume and scored against the clean one. Six different denoisers are run on *tuned* and *untuned* versions of all eight pairs (4.3), on each of their three noise realizations. The scores rank the denoisers on every pair. These rankings are then compared between the untuned and the tuned pair of a volume and, on the one volume where real data allow it, against the ranking on real data. The six denoisers, their settings, and the training budget were fixed before the pairs were built, so that no setting could be adjusted toward a result.

#### Denoisers

Four of the denoisers are classical filters, applied slice by slice. A median filter replaces every pixel by the median of its 3 × 3 neighbourhood. A Gaussian filter blurs with a width of 1 px. Non-local means (Buades et al., 2005) averages similar patches in a slice and BM3D (Dabov et al., 2007) does the same in a transform domain. Both take a noise sigma from a wavelet estimate. The other two are self-supervised networks, trained on the noisy volume alone with no clean target. Noise2Void (Krull et al., 2019) predicts each pixel from its neighbours with the pixel itself hidden. It can learn the structure which the neighbours predict, but not the noise, as long as the noise of one pixel is independent of its neighbours. If the noise is correlated between neighbouring pixels, the neighbours reveal the noise. Structured Noise2Void (Broaddus et al., 2020) therefore hides a line of 5 px along the direction in which the noise is correlated, read from the noise-only crop. On every volume here we used the vertical image axis. Both networks are trained in two dimensions on the slices of the stack they denoise, for 30 epochs on 64 × 64 patches with a batch size of 64. Each noise realization gets its own training run with its own seed.

#### Scoring

The main measure is the peak signal to noise ratio (PSNR) of the denoised volume against the clean volume, with the range of the clean volume as the peak. We also report the gain, the PSNR minus that of the noisy input. A second measure is the area under the Fourier shell correlation (FSC) curve between the denoised and the clean volume, which gives their agreement at every spatial frequency from coarse to fine. We report the mean of the correlation over the shells between 0.02 and 0.45 cyc/px and call it the FSC area. It is 1 for two identical volumes and can fall below 0. A single PSNR value does not say whether a difference between two denoisers is real or would reverse on a different part of the volume. We therefore measure how much the PSNR depends on which part of the volume is scored. The xy plane is cut into a 4 × 4 grid, which divides the volume into 16 columns running through all slices. A thousand times, 16 columns are picked at random with replacement from these, and the PSNR is recomputed from the picked columns alone (bootstrap over tiles). The spread of the values is the uncertainty of the PSNR. Its central 95 percent is given with every PSNR value in Supplement S7. The same 1000 picks are used for every denoiser on a volume. The difference between two denoisers is therefore computed on identical columns in each of the thousand draws, so that it reflects the denoisers and not the picks. Because the peak is the range of the clean volume, absolute PSNR is comparable between denoisers on one pair but not between pairs with different clean volumes, and the untuned and tuned pair of one volume differ in range. Across pairs, we therefore compare gains and rankings, not absolute PSNR.

#### Rankings

On each pair, the six denoisers are ranked by PSNR. Two rankings, of the untuned and the tuned pair of one volume, or of a pair and the real data, are compared by Kendall’s tau over the fifteen pairs of denoisers: the number of pairs ranked in the same order minus the number ranked in opposite order, divided by their sum. Tau is +1 for two identical rankings, 0 when agreements and disagreements balance, and −1 for two reversed rankings. Two denoisers that differ by less than 0.1 dB in either ranking count as tied, and that pair is excluded. The rankings by FSC area are compared in the same way, without a tie rule.

#### Comparison with real data

On *CZ-HEK293T*, every denoiser was applied to one of the two half reconstructions (4.4), half A, and scored against the other, half B. A 3-D Noise2Noise network (Lehtinen et al., 2018) trained on the two halves serves as the reference row. The halves are our own reconstruction and lack the filter of the deposited tomogram, which the pair imitates (Table 1). This is the only volume with a comparison on real data.

## 5. Results

### 5.1 Noise field vs. real noise

The noise field of 4.2.2 was tested against the noise it imitates and against the four alternatives named there. The test asks whether a discriminator (4.4) can tell the noise-only crop from a synthetic field of the same size. All values are areas under the curve (AUC), where 0.5 means that the discriminator cannot tell the two apart and 1 means that it always can. A value below 0.5 is read like 0.5 (4.4). The reference is the same discriminator trained to tell the left half of the crop from its right half, the value that two pieces of the same real noise produce. The test was run on two cryo-ET volumes, *CZ-HEK293T* and *CZ-C.rein*, and on one FIB-SEM volume, *COSEM-hela-2* (Fig. 2a, b). The denoiser comparison below was run on seven volumes. For *CZ-HEK293T* and *CZ-C.rein* it used the tuned pairs of this paper. For the other five, it used pairs built while the tool was developed.

**Figure 2.**
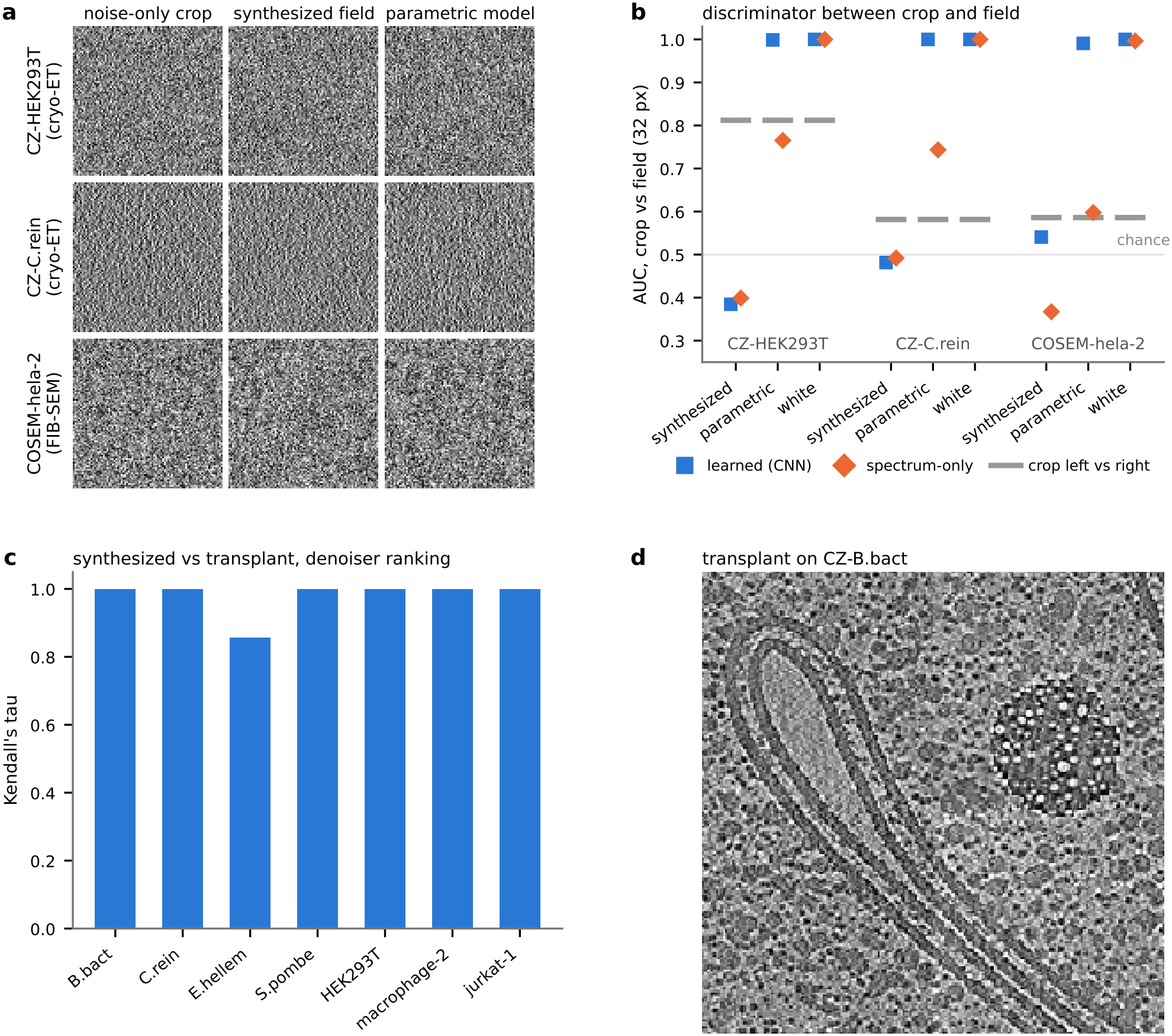
The noise field against the real noise. (a) Slices of the noise-only crop, the synthesized field and the fitted parametric model’s field at equal contrast, two cryo-ET volumes and one FIB-SEM volume; the three fields cannot be told apart by eye. (b) What the discriminators see: AUC of the learned (CNN) and the spectrum-only discriminator between the crop and each field at 32 px, with white noise as a control; the grey bar is the crop’s left half against its right half, the thin line is chance. (c) Kendall’s tau of the six-denoiser ranking between the synthesized field and a transplant of the crop’s own voxels, per volume. (d) A transplant slice with the tiling seam, from a pair of *CZ-B.bact* built while the tool was developed.

The field has the power spectrum of the real noise. The spectrum-only discriminator cannot tell the crop from the synthesized field. At 32 px, it reaches 0.40 on *CZ-HEK293T*, 0.49 on *CZ-C.rein* and 0.37 on *COSEM-hela-2*, below 0.5, against references of 0.79, 0.57 and 0.59. White noise and the fitted spectral model do not reach this: the fitted spectral model is detected by the spectrum-only discriminator at 0.77, 0.74 and 0.60 and by the convolutional neural network (CNN) at 0.99 to 1.00 on the three volumes. White noise is detected by the CNN at 1.00.

The CNN cannot tell the crop from the synthesized field either. At 32 px it reaches 0.38 on *CZ-HEK293T*, 0.48 on *CZ-C.rein* and 0.54 on *COSEM-hela-2*, against references of 0.81, 0.58 and 0.59. On none of the tested volumes does it separate crop and field better than it separates the two halves of the crop.

The noise-only crop of a tomogram is not noise alone.

In the region of the crop of *CZ-HEK293T* the two half reconstructions (4.4), which show the same specimen with independent noise, are correlated by 0.50. We read this shared part as content of the specimen, which the reconstruction spreads into the regions above and below it. The synthesized field treats this content as noise.

One of the alternatives is a transplant of the crop’s own voxels, tiled into the volume. We built the tuned pairs of *CZ-HEK293T* and *CZ-C.rein* once with the synthesized field and once with the transplant, and scored both against the real window. With the transplant, the spectrum-only discriminator at 32 px falls from 0.71 to 0.61 on *CZ-HEK293T* and from 0.59 to 0.55 on *CZ-C.rein*. The CNN at 32 px falls from 0.77 to 0.70 on *CZ-C.rein*. On *CZ-HEK293T* it does not fall (0.86 with the synthesized field, 0.89 with the transplant). On the denoiser panel, the two fields put the six denoisers in the same order on six of the seven volumes. Kendall’s tau, which is +1 when no two denoisers change their order (4.6), is +1.00 there and +0.86 on *CZ-E.hellem*, where one pair of denoisers changes order (Fig. 2c). No gain differs by more than 0.7 dB. The gain is the peak signal to noise ratio (PSNR) of the denoised volume minus that of the noisy input. The transplant has two costs: the crop yields one realization per volume, and its tiling seam is visible (Fig. 2d). The histogram-exact surrogate was within 0.01 AUC of the synthesized field on both of these pairs and adds nothing. We therefore used the synthesized field for all pairs.

### 5.2 Cryo-ET: measured nodes and declarations

#### Measured nodes

The measured nodes produced the untuned pair of every cryo-ET volume (Fig. 3; all values in Supplement S1). The missing wedge was measured from the noise-only crop on four volumes. On *CZ-E.hellem* the range was declared, −48 to +48 degrees, because its noise-only crop of 23 slices is too shallow for a measured profile. The amplitude matching of 4.2.2 scaled the noise field by factors of 1.01 to 48.5. The transfer fit gave a different band-pass for each of the five tomograms. The transmission A, which is the fraction of its contrast that a large uniform body keeps, ranges from 0.00 to 0.26. The cutoff, which is the size of the finest detail the tomogram still transmits, ranges from 40 to 146 Å. The transfer rule applies the transfer only if it explains at least 0.2 of the mismatch that remains when the wedge filter is used alone (4.2.3). This fraction was 0.27 to 0.59 on three volumes, so the rule switched the transfer on. It was 0.07 on *CZ-E.hellem* and 0.08 on *CZ-HEK293T*, so the rule switched it off. On *CZ-E.hellem* we switched it on by hand (see below). The solved class levels reproduced the real class means to 0.01 grey on three volumes and to 0.4 grey on *CZ-E.hellem*. On *CZ-C.rein* the worst class missed by 1.4 grey.

**Figure 3.**
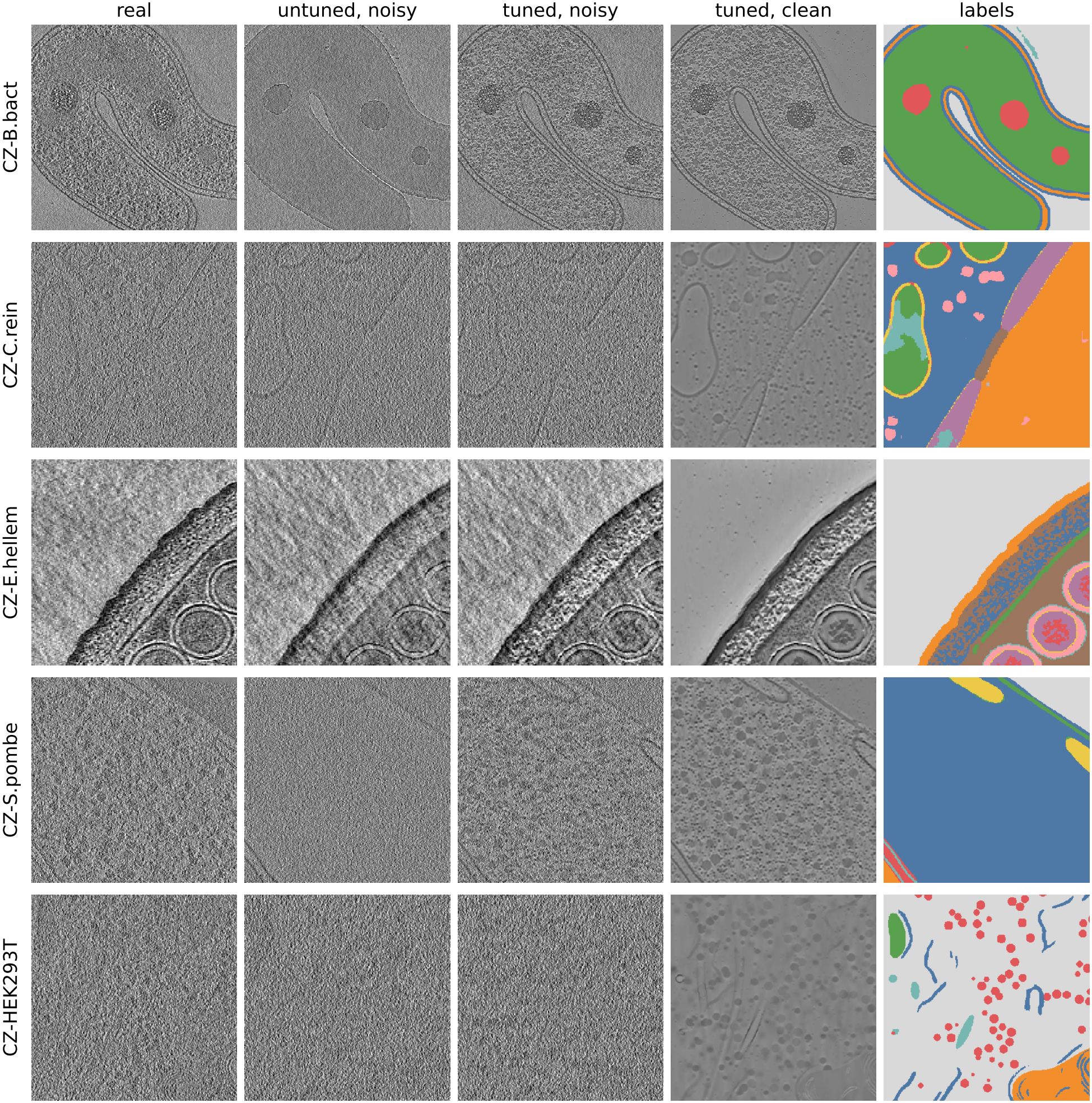
Cryo-ET pairs. Each row is one volume: the real slice; the noisy volume of the untuned pair, the product of the measured nodes alone; the noisy and the clean volume of the tuned pair, after our declarations; and the label slice, one color per class. The four grey columns share the slice and the grey window. The labels cover the large structures only. The untuned pair carries nothing below the label scale; the tuned pair carries the declared populations and membranes. On *CZ-C.rein* and *CZ-E.hellem* the label column shows the membrane labels narrower than the membranes and one label spanning regions of different intensity (5.2).

#### Declarations

The declarations followed one pattern on every cryo-ET volume, because the labels have the same gaps everywhere. Mis- or unlabeled are the ribosome-sized and smaller objects of the cell interior and the debris in the ice and membranes whose labels differ in width or position from the membrane visible in the slice. We therefore declared object populations in one to five classes per volume, with radii from 1 to 18 nm and coverages from 0.004 to 0.8, darker than their host class on every volume except one class of *CZ-B.bact*, and membranes on one to five classes per volume, 1 to 7 nm thick. These additions leave the class levels untouched, because the renderer keeps the mean of a class at its level whatever is placed inside it (4.2.5). The measured nodes take the labels as exact. Where a label does not match its structure, both the level solve and the transfer fit inherit the error. On all five volumes, we therefore re-set class levels by eye against the real slice, to account for imprecise or incomplete labels (Supplement S1). Three walks departed from the measured nodes. On *CZ-E.hellem* the tilt range was declared and the transfer was switched on against the rule, judged on the preview. Both settings are part of the untuned pair of this volume as well. On *CZ-B.bact* we set the transfer of the tuned pair by hand. We set the transmission A to 0.09 where the fit gave 0.04, and the knee, the size above which a structure starts to lose contrast, to 50 Å where the fit gave 78 Å. On *CZ-C.rein* we set the cutoff of the tuned pair by hand, at 51 Å where the fit gave 102 Å. The walks are given in full in Supplement S1.

#### Judgement

Compared side-by-side with the real slice, the tuned pair looked more like the real image to us than the untuned pair on all five volumes. The untuned pair lacked the unlabeled structures on every volume, and its cell interior was empty and flat.

### 5.3 FIB-SEM chain and declarations

#### Chain

Every step of the chain ran on the three FIB-SEM volumes with the defaults set on *COSEM-hela-2*, the volume the chain was developed on (Fig. 4, Table 2). Membranes, levels, textures and slow fields were set on every class of the matching role, and the donor rule covered the lumina too small for texture patches. The population tools calibrated a ribosome population in the cytosol of every volume and small-dot populations in the cytosol and the larger lumina, after which the spot filter of the tools found 68 to 87 % as many spots as in the raw volume. The texture step left the cytosol at 0.60 to 0.77 of the real power at spatial frequencies below 0.2 cycles per pixel, as the chain is designed to (4.2.4).

**Table 2.**
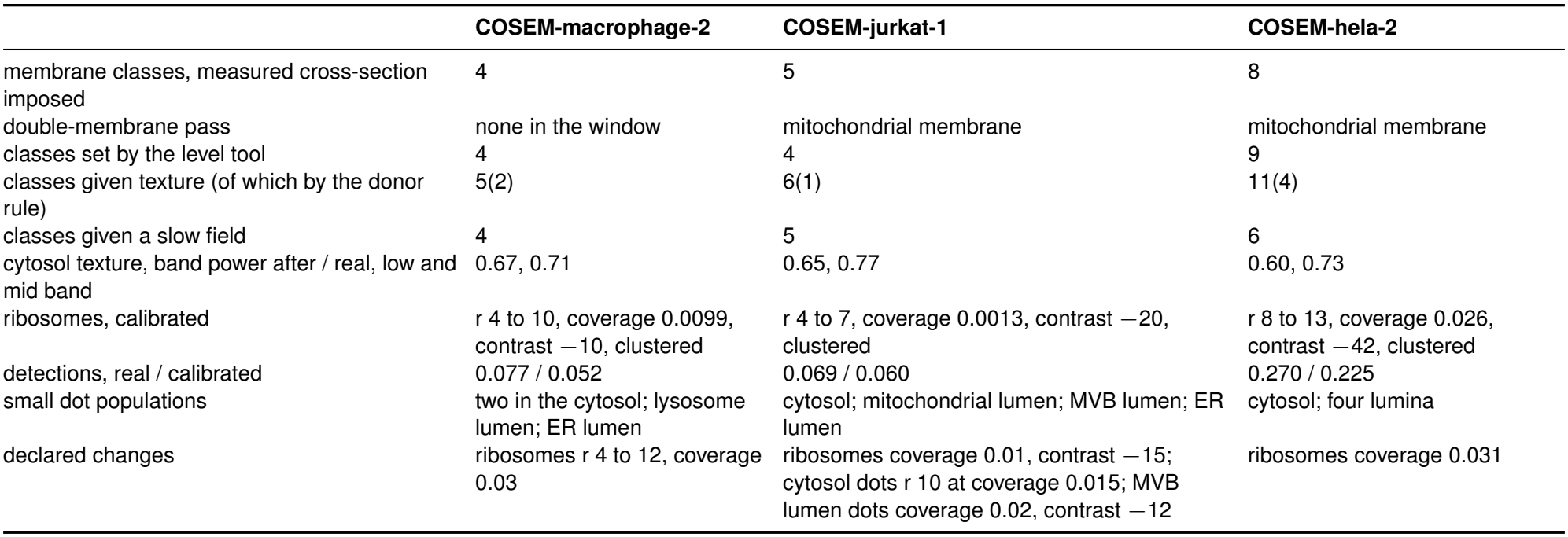
FIB-SEM chain on the three volumes including declarations of the tuned pair. Radii in nm, coverage as fraction of the host class, contrast in grey units relative to the host, detections as LoG maxima per 1000 voxels.

**Figure 4.**
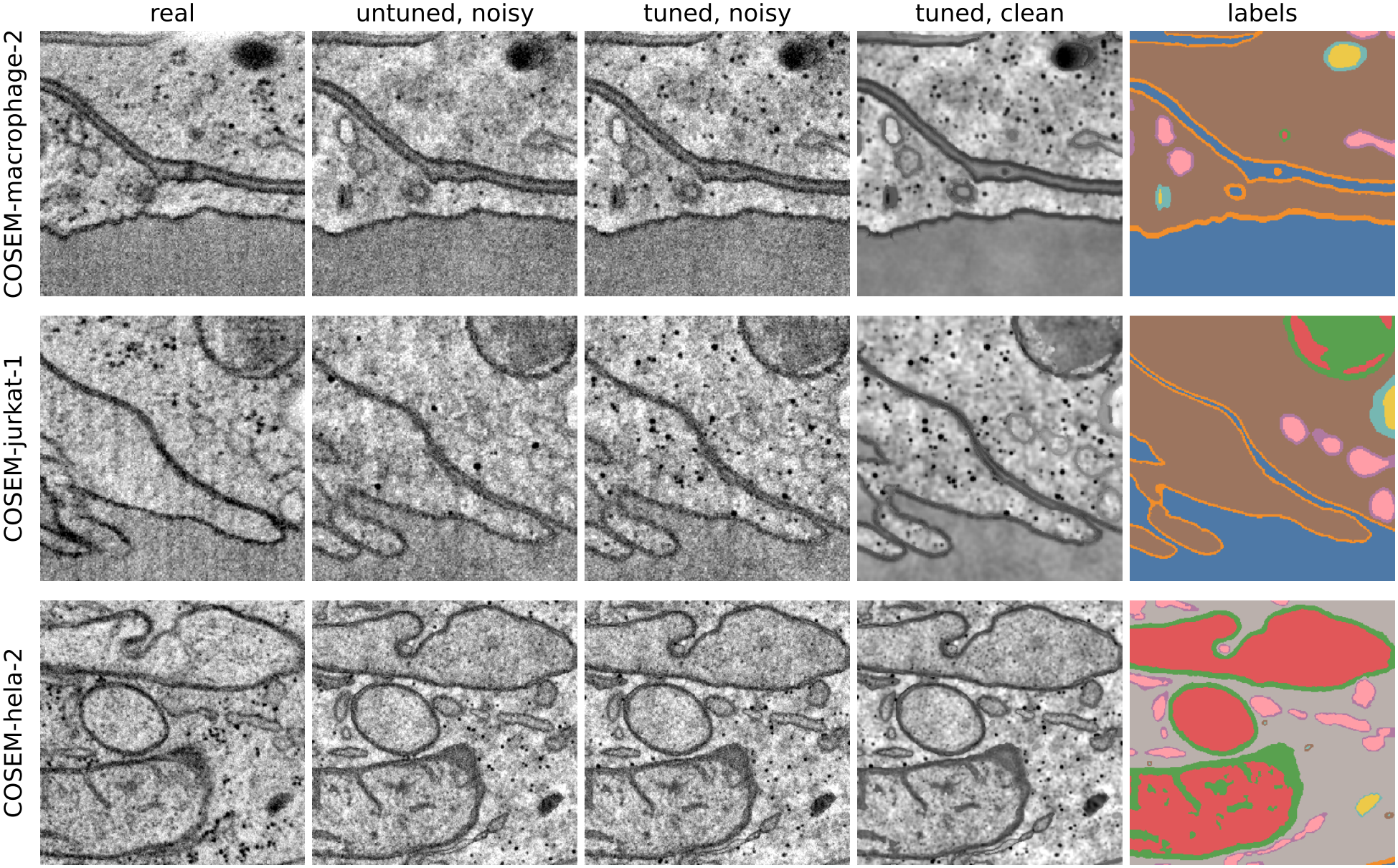
FIB-SEM pairs. Each row is one volume: the real slice; the noisy volume of the untuned pair, the output of the measured chain with its calibrated object populations; the noisy and the clean volume of the tuned pair; and the label slice, one color per class. The four grey columns share the slice and the grey window. The untuned and the tuned pair differ little, because the chain adds the small structures the labels lack (5.3).

#### Declarations

The declarations were small and confined to the populations (Table 2). On *COSEM-macrophage-2* we widened the ribosome population and raised its coverage, and changed nothing else. On *COSEM-jurkat-1* we raised the ribosome coverage and weakened its contrast, shrank the larger cytosol dots, and raised the coverage of the dots in the lumen of the multivesicular bodies (MVB) and made them darker. On *COSEM-hela-2* we raised the ribosome coverage, because the ribosomes are more clumped in the real slice. The overlap flag was set on the changed cytosol populations of all three tuned pairs. No membrane, level, texture or slow field was changed on any volume.

#### Judgement

On the side-by-side comparison with the real slice we judged the two pairs close to equal on every FIB-SEM volume, with the tuned pair marginally better on *COSEM-hela-2*. The untuned pair already carried the small structures the labels lack, so little had to be declared. The defaults thus carried from *COSEM-hela-2* to the other two volumes.

### 5.4 Distinguishability from real data

Table 3 lists for both pairs of every volume how well the discriminators of 4.4 could tell the synthetic volume from the real window, and the spot count ratio of 4.5 including the ceilings. Fig. 5 shows the three main measures as paired values. The values of the three noise seeds differ by at most 0.03 AUC in any cell.

**Table 3.** Discriminator values and spot count ratios of the untuned and the tuned pair of each volume, compared against the real window. The CNN and the spectrum-only discriminator were each run on patches of 32 px from the whole window, and on patches of 32 px and of 16 px from inside the interior class. Their values are given as AUC. The row “ceiling” gives the AUC that the same discriminator reaches between the left and the right half of the real window. The last column gives the spot count ratio, which is the number of spots in the synthetic volume divided by the number in the real window, at the small and the large spot size. The spot sizes are set by the width of the detection filter, which is 2 and 4 px for cryo-ET and 1.5 and 2.5 px for FIB-SEM (4.5). All values are means over three noise seeds.

| **volume** | **pair** | **CNN 32 px** | **spectrum-only 32 px** | **CNN 32 px interior** | **spectrum-only 32 px interior** | **CNN 16 px interior** | **spectrum-only 16 px interior** | **spot count ratio, small / large spot size** |
|---|---|---|---|---|---|---|---|---|
| CZ-B.bact | ceiling | 0.726 | 0.659 | 0.637 | 0.626 | 0.587 | 0.589 | 1 (real) |
|  | untuned | 0.991 | 0.951 | 1.000 | 0.999 | 1.000 | 0.997 | 0.12 / 0.14 |
|  | tuned | 0.996 | 0.889 | 1.000 | 0.987 | 0.998 | 0.911 | 1.03 / 0.74 |
| CZ-C.rein | ceiling | 0.635 | 0.608 | 0.601 | 0.606 | 0.533 | 0.557 | 1 (real) |
|  | untuned | 0.911 | 0.652 | 0.931 | 0.679 | 0.770 | 0.543 | 0.35 / 0.31 |
|  | tuned | 0.767 | 0.590 | 0.795 | 0.587 | 0.628 | 0.550 | 0.73 / 1.70 |
| CZ-E.hellem | ceiling | 0.971 | 0.885 | 0.989 | 0.917 | 0.977 | 0.880 | 1 (real) |
|  | untuned | 0.954 | 0.771 | 1.000 | 0.988 | 0.998 | 0.960 | 0.78 / 1.48 |
|  | tuned | 0.954 | 0.704 | 0.999 | 0.914 | 0.988 | 0.821 | 1.90 / 1.91 |
| CZ-S.pombe | ceiling | 0.593 | 0.519 | 0.631 | 0.575 | 0.582 | 0.533 | 1 (real) |
|  | untuned | 1.000 | 0.990 | 1.000 | 0.999 | 0.999 | 0.956 | 0.04 / 0.09 |
|  | tuned | 0.986 | 0.846 | 0.983 | 0.879 | 0.882 | 0.726 | 0.82 / 1.03 |
| CZ-HEK293T | ceiling | 0.678 | 0.689 | 0.678 | 0.683 | 0.587 | 0.592 | 1 (real) |
|  | untuned | 0.945 | 0.783 | 0.957 | 0.792 | 0.847 | 0.628 | 0.60 / 0.33 |
|  | tuned | 0.863 | 0.714 | 0.876 | 0.712 | 0.761 | 0.626 | 0.84 / 0.92 |
| COSEM-macrophage-2 | ceiling | 0.794 | 0.612 | 0.775 | 0.785 | 0.699 | 0.692 | 1 (real) |
|  | untuned | 0.876 | 0.611 | 0.933 | 0.641 | 0.815 | 0.575 | 1.21 / 1.13 |
|  | tuned | 0.871 | 0.595 | 0.931 | 0.652 | 0.807 | 0.602 | 1.29 / 1.25 |
| COSEM-jurkat-1 | ceiling | 0.703 | 0.467 | 0.732 | 0.632 | 0.676 | 0.583 | 1 (real) |
|  | untuned | 0.932 | 0.681 | 0.934 | 0.672 | 0.829 | 0.578 | 1.01 / 1.01 |
|  | tuned | 0.966 | 0.745 | 0.962 | 0.809 | 0.858 | 0.706 | 1.41 / 1.35 |
| COSEM-hela-2 | ceiling | 0.518 | 0.491 | 0.480 | 0.412 | 0.479 | 0.454 | 1 (real) |
|  | untuned | 0.950 | 0.705 | 0.971 | 0.719 | 0.858 | 0.640 | 1.18 / 1.06 |
|  | tuned | 0.959 | 0.727 | 0.980 | 0.767 | 0.872 | 0.677 | 1.22 / 1.07 |

**Figure 5.**
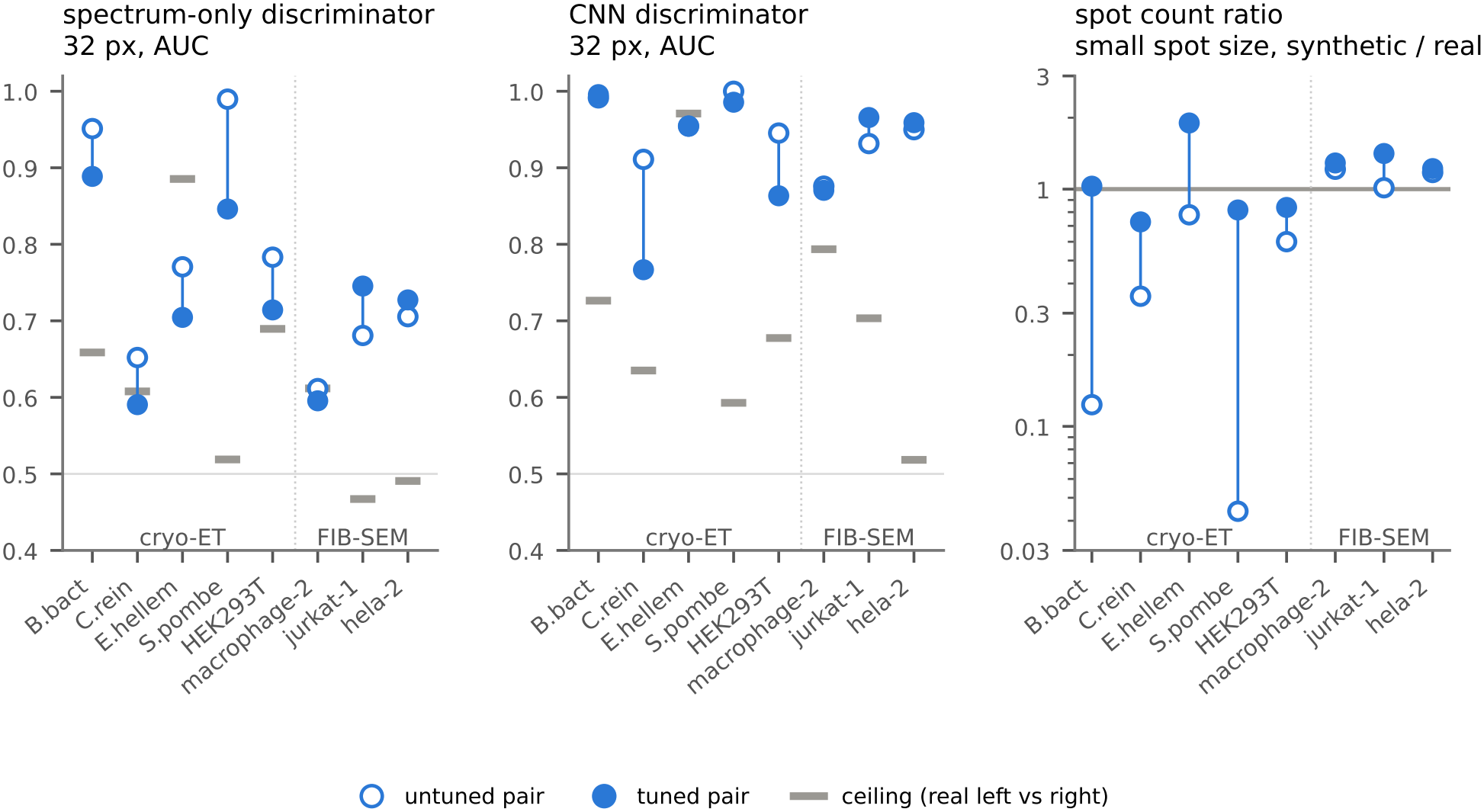
How well the untuned and the tuned pair of each volume can be told from the real window. Open dots are the untuned pair and filled dots the tuned pair, each the mean over three noise seeds. A line joins the two pairs of a volume. The left panel shows the spectrum-only discriminator and the middle panel the CNN, both on patches of 32 px. Their values are the area under the curve (AUC), where 0.5 means that the discriminator cannot tell synthetic from real and 1 means that it always can. The grey bar is the ceiling of each volume, which is the AUC that the same discriminator reaches between the left and the right half of the real window. The right panel shows the spot count ratio at the small spot size, which is the number of spots in the synthetic volume divided by the number in the real window, on a logarithmic axis. The grey line at 1 marks equal counts.

On *CZ-HEK293T* both discriminators score 0.50 between the two half reconstructions (4.4), so they do not separate two volumes that differ only in the realization of their noise. A score above the ceiling therefore reflects a difference in content or in the statistics of the noise. The four deliberately wrong synthetic volumes of 4.4 were scored on *CZ-HEK293T* and *COSEM-hela-2* (Supplement S5). On both volumes, every discriminator scored the volume of class levels only and the volume with white noise higher than the tuned pair. The volume with wrong membranes did not score higher on the CNN. The spectrum-only discriminator at 32 px rose by 0.04 on both volumes, and on *CZ-HEK293T* the ratio of small spots rose from 0.84 to 1.69. The volume without objects scored higher on *CZ-HEK293T*, with the CNN at 0.92 against 0.86 for the tuned pair. On *COSEM-hela-2* the discriminators stayed within 0.01 of the tuned pair, and the spot count ratio was closer to 1 without the objects.

#### Cryo-ET untuned pair

The untuned pair is flat and contains little of the small-scale structure of the real window. Its spot count ratio is 0.04 to 0.60 on four of five volumes. The exception is *CZ-E.hellem*, with 0.78 at the small and 1.48 at the large spot size. It is the only cryo-ET volume in which every cell structure larger than a ribosome has its own class. The spectrum-only discriminator at 32 px separates the untuned pair from the real window at 0.65 to 0.99 across the five volumes.

#### Cryo-ET tuned pair

After tuning, three volumes have about as many spots as their real window. Their spot count ratios are 0.82 to 1.03 at the small spot size and 0.74 to 1.03 at the large. On *CZ-C.rein* the ratio is 0.73 at the small and 1.70 at the large spot size. *CZ-E.hellem* now has 1.9 times as many spots as its real window at both sizes. The spectrum-only discriminator at 32 px falls on all five volumes, by 0.06 to 0.14. At 16 px in the interior, the spectrum-only discriminator falls by 0.09 to 0.23 on *CZ-B.bact, CZ-E.hellem* and *CZ-S.pombe*, and changes by less than 0.02 on the other two volumes. The CNN at 32 px falls by 0.14 on *CZ-C.rein* and by 0.08 on *CZ-HEK293T*, over the whole window and in the interior. On the other three volumes it changes by at most 0.02. At 16 px in the interior it falls by 0.14 on *CZ-C.rein*, by 0.12 on *CZ-S.pombe* and by 0.09 on *CZ-HEK293T*, and by at most 0.01 on the other two volumes. The spectrum-only discriminator at 32 px in the interior falls by 0.07 to 0.12 on four volumes and by 0.01 on *CZ-B.bact*. On *CZ-B.bact* and *CZ-S.pombe* the CNN at 32 px stays at 0.99 to 1.00 on both pairs, which is 0.27 to 0.41 above their ceilings. On *CZ-HEK293T* the tuned pair is at 0.86 against a ceiling of 0.68, and on *CZ-C.rein* at 0.77 against 0.64. The spectrum-only discriminator at 32 px stays above its ceiling on *CZ-B.bact, CZ-S.pombe* and *CZ-HEK293T*, with 0.71 to 0.89 on the tuned pair against ceilings of 0.52 to 0.69. On *CZ-C.rein* the tuned pair is at 0.59, below its ceiling of 0.61. *CZ-E.hellem* is the exception for both discriminators, because the two halves of its real window differ from each other and its ceilings are therefore high, 0.97 for the CNN and 0.89 for the spectrum-only discriminator. Over the whole window both of its pairs lie below these ceilings. In the interior the CNN ceilings are 0.98 to 0.99, and both pairs lie above them at 0.99 to 1.00.

#### FIB-SEM

On FIB-SEM the untuned pair is as close to the real window as the tuned pair, or closer. On *COSEM-macrophage-2* the CNN changes by 0.005 at 32 px, which is within the seed spread. The spectrum-only discriminator at 32 px is at its ceiling of 0.612 on the untuned pair, with 0.611, and reaches 0.595 on the tuned pair. On *COSEM-jurkat-1* and *COSEM-hela-2* the declarations move both discriminators away from the ceiling, by up to 0.06 for the spectrum-only discriminator and 0.03 for the CNN at 32 px. In the interior the picture is the same. The spectrum-only discriminator rises by 0.01 to 0.14 at 32 px and by 0.03 to 0.13 at 16 px, and the CNN changes by at most 0.03. The spot count ratios are 1.0 to 1.4 on both pairs of every volume. The untuned pairs stand 0.08 to 0.43 above their CNN ceilings of 0.52 to 0.79.

#### Texture statistics

The histogram of the interior class is skewed toward dark on the real FIB-SEM windows, with a skew of −0.94 to −1.22. The untuned pairs reach −0.20 to −0.76 and the tuned pairs −0.59 to −1.08. On cryo-ET the real windows of four volumes have a skew of −0.07 to 0.00, and both pairs match it with −0.04 to 0.03. On *CZ-E.hellem* the real window has 0.25 and both pairs stay at about 0. The coarse texture of the tuned pair persists over four slices about as in the real window on five volumes, with correlations within 0.05. On *CZ-E.hellem, COSEM-macrophage-2* and *COSEM-jurkat-1* the correlation is lower than in the real window by 0.13 to 0.25. On the two FIB-SEM volumes among them the untuned pair was closer to the real window. The declarations lowered the correlation from 0.81 to 0.74 on *COSEM-macrophage-2*, where the real window has 0.87, and from 0.70 to 0.59 on *COSEM-jurkat-1*, where it has 0.84. All values are in Supplement S6.

Without any declaration, the FIB-SEM pairs have about as many spots as their real window, and four of the five cryo-ET pairs have too few. The declarations bring the cryo-ET pairs closer by the spectrum-only discriminator on all five volumes, by the spot count on three, and by the CNN on *CZ-C.rein* and *CZ-HEK293T*. On FIB-SEM, they mainly change the histogram skew.

### 5.5 Denoiser panel on sixteen pairs

The six denoisers were run on the untuned and the tuned pair of all eight volumes (Table 4, Fig. 6). The two pairs of a volume have different clean volumes, so their PSNR values cannot be compared directly (4.6). We therefore compare the rankings of the denoisers and their gains over the noisy input (4.6). The PSNR values are in Supplement S7.

**Table 4.**
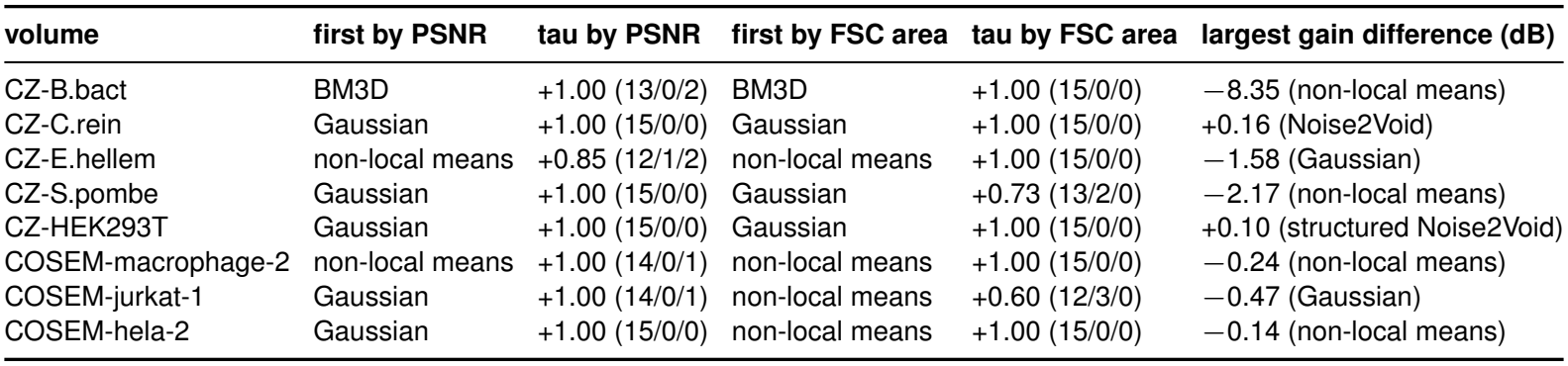
Rankings and gains of the six denoisers on the untuned and the tuned pair of each volume. The denoiser ranked first by PSNR and by the FSC area is the same on both pairs of every volume. Tau is Kendall’s tau between the ranking on the untuned and on the tuned pair, where +1 means that no two denoisers change their order. The numbers in parentheses count how many of the 15 pairs of denoisers are in the same order, in opposite order and tied. By PSNR, two denoisers are tied if they are less than 0.1 dB apart on either pair. The FSC area has no tie rule (4.6). The last column gives the largest difference in the gain of one denoiser between the two pairs, as tuned minus untuned, with the denoiser in parentheses.

| **volume** | **first by PSNR** | **tau by PSNR** | **first by FSC area** | **tau by FSC area** | **largest gain difference (dB)** |
|---|---|---|---|---|---|
| CZ-B.bact | BM3D | +1.00 (13/0/2) | BM3D | +1.00 (15/0/0) | −8.35 (non-local means) |
| CZ-C.rein | Gaussian | +1.00 (15/0/0) | Gaussian | +1.00 (15/0/0) | +0.16 (Noise2Void) |
| CZ-E.hellem | non-local means | +0.85 (12/1/2) | non-local means | +1.00 (15/0/0) | −1.58 (Gaussian) |
| CZ-S.pombe | Gaussian | +1.00 (15/0/0) | Gaussian | +0.73 (13/2/0) | −2.17 (non-local means) |
| CZ-HEK293T | Gaussian | +1.00 (15/0/0) | Gaussian | +1.00 (15/0/0) | +0.10 (structured Noise2Void) |
| COSEM-macrophage-2 | non-local means | +1.00 (14/0/1) | non-local means | +1.00 (15/0/0) | −0.24 (non-local means) |
| COSEM-jurkat-1 | Gaussian | +1.00 (14/0/1) | non-local means | +0.60 (12/3/0) | −0.47 (Gaussian) |
| COSEM-hela-2 | Gaussian | +1.00 (15/0/0) | non-local means | +1.00 (15/0/0) | −0.14 (non-local means) |

**Figure 6.**
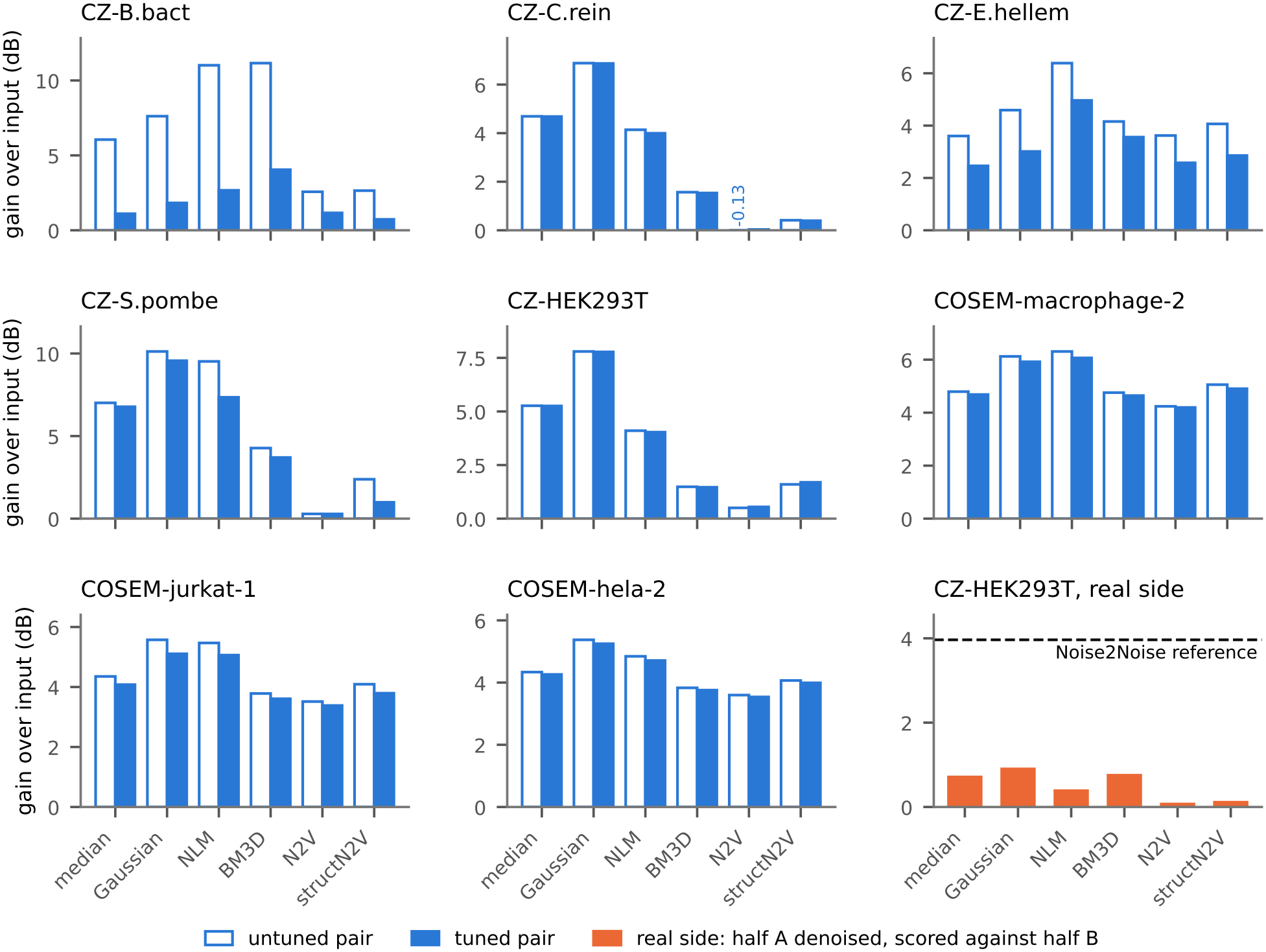
The denoiser panel. Gain in PSNR over the noisy input for the six denoisers on the untuned pair (open bars) and the tuned pair (filled bars) of every volume, and on the real side of *CZ-HEK293T* (last panel), where half A is denoised and scored against half B; the dashed line is the Noise2Noise reference. Rank agreement between the pairs is in Table 4.

#### Ranking on two pairs

By PSNR, the untuned and the tuned pair of a volume put the six denoisers in the same order on seven of eight volumes. Kendall’s tau is +1.00 on these seven volumes, with denoisers less than 0.1 dB apart counted as tied (4.6). On *CZ-E.hellem* it is +0.85, because the Gaussian filter is 0.4 dB ahead of BM3D on the untuned pair and BM3D is 0.6 dB ahead on the tuned pair. The denoiser ranked first is the same on both pairs of every volume. On the tuned pair of *COSEM-jurkat-1* the first two denoisers are 0.04 dB apart, which counts as tied. On five of the sixteen pairs the lead of the first denoiser over the second is not certain. The bootstrap of 4.6 gives a 95 percent interval for the difference in PSNR between the two, and this interval includes zero on both pairs of *COSEM-jurkat-1*, on both pairs of *COSEM-macrophage-2* and on the untuned pair of *CZ-B.bact*. On the other eleven pairs the first denoiser leads by 0.5 to 2.5 dB and the interval excludes zero. The first denoiser is BM3D on *CZ-B.bact*, non-local means on *CZ-E.hellem* and *COSEM-macrophage-2*, and the Gaussian filter on the other five volumes.

By the area under the Fourier shell correlation curve (FSC area), the second score of 4.6, the two pairs put the denoisers in the same order on six volumes. Tau is +0.73 on *CZ-S.pombe* and +0.60 on *COSEM-jurkat-1*. On *COSEM-jurkat-1* the denoisers that change order are less than 0.01 apart on at least one of the two pairs. On *CZ-S.pombe* the median filter changes order with non-local means and BM3D, by 0.03 to 0.04 on both pairs. The first denoiser is again the same on both pairs of every volume, and on six volumes it is the denoiser that PSNR ranks first. On *COSEM-jurkat-1* and *COSEM-hela-2* the FSC area ranks non-local means first, where PSNR ranks the Gaussian filter first. By FSC area some denoisers score below the noisy input. On each of the five cryo-ET volumes this is the case for two to four denoisers on both pairs, and structured Noise2Void is always among them. On the FIB-SEM volumes, no denoiser scores below the input.

#### Gains on two pairs

On five volumes, the gains are nearly the same on both pairs. They differ by at most 0.5 dB on the three FIB-SEM volumes and by at most 0.2 dB on *CZ-C.rein* and *CZ-HEK293T*. On the other three cryo-ET volumes the denoisers gain less on the tuned pair than on the untuned pair. The difference is largest on *CZ-B.bact*, where non-local means gains 11.0 dB on the untuned pair and 2.7 dB on the tuned pair, and BM3D gains 11.2 and 4.1 dB. On *CZ-S.pombe* and *CZ-E.hellem* the largest differences are 2.2 and 1.6 dB.

#### Denoisers

Noise2Void gains least on *CZ-C.rein, CZ-HEK293T* and *CZ-S.pombe*. These are the three volumes with the strongest noise. The standard deviation of their noise is 2.4 to 6.6 times that of the tuned clean volume, and it is below 1 on the other five volumes (Supplement S7). On the three volumes Noise2Void gains −0.13 to 0.55 dB, so it returns the input nearly unchanged. Structured Noise2Void gains 0.4 to 2.4 dB there. It is ahead of Noise2Void by 1.1 dB on *CZ-HEK293T*, by 0.7 to 2.1 dB on *CZ-S.pombe* and by 0.4 to 0.5 dB on *CZ-C.rein*. On *CZ-B.bact* and *CZ-E.hellem* the two networks gain 0.7 to 4.1 dB, and on the FIB-SEM volumes 3.4 to 5.1 dB. Each network was trained once per noise seed. The standard deviation of its PSNR over the three runs is 1.3 dB for structured Noise2Void on the untuned pair of *CZ-S.pombe*, and 0.02 to 0.4 dB on all other pairs.

Of the four classical filters, BM3D gains least on *CZ-C.rein* and *CZ-HEK293T*, 1.5 to 1.6 dB. Non-local means gains 4.0 to 4.1 dB there, the median filter 4.7 to 5.3 dB and the Gaussian filter 6.9 to 7.8 dB. Non-local means ranks third on these two volumes and first or second on the other six.

#### Scoring on real data

On *CZ-HEK293T* the denoisers were also scored on real data (Fig. 6, last panel). Each denoiser was applied to one of the two half reconstructions, half A, and scored against the other, half B (4.6). By PSNR the Gaussian filter ranks first on the real data and Noise2Void ranks last, as on both pairs. The order in between differs for one denoiser. BM3D ranks second on the real data and fifth on both pairs. Tau between the real data and either pair is +0.69. Of the 15 pairs of denoisers, 11 are in the same order, 2 are in opposite order and 2 are tied.

The scores on the real data lie close together. The input reaches 21.4 dB and the six denoisers reach 21.5 to 22.3 dB. A Noise2Noise network trained on the two halves, the reference of 4.6, reaches 25.4 dB. By the FSC area all six denoisers score below the input, with 0.45 to 0.52 against 0.53, and only the Noise2Noise network scores above it, with 0.81. The ranking by the FSC area on the real data does not match the ranking on the pairs. Tau is −0.33 for both pairs. The real data rank Noise2Void first and the median filter last, while both pairs rank the Gaussian filter first and structured Noise2Void last. On the pairs, however, four of the six denoisers lie within 0.015 of each other in FSC area. The half reconstructions are our own reconstruction from the raw frames and lack the filter of the deposited tomogram, which the pair imitates.

## 6. Discussion

### 6.1 What PhantEM offers

The noisy volume of a pair is the sum of its clean volume and a synthesized noise field (4.2.2). The clean volume is therefore the exact noise-free counterpart of the noisy volume, and a denoised result can be scored against it voxel by voxel. Real volume electron microscopy data have no such counterpart. The closest substitute is a second noisy image of the same specimen (2.5), and a score against it contains the noise of that second image. A pair can also be built with any number of independent noise fields, so the same clean volume can be denoised under several realizations of the noise. The pairs of this paper have three different noise realizations.

The clean volume is a model of the specimen as viewed under the microscope. It is generated from the labels of a real volume, from measurements on that volume, and from user declarations for structures that are not covered by a label (4.2.5). It serves as reference of its pair, but it is not the true signal of the real specimen. In cryo-electron tomography (cryo-ET), a tomogram is computed from images of the specimen at a limited range of tilt angles. The directions outside this range are called the missing wedge. Their absence blurs every tomogram along the z axis (4.2.3). The clean volume retains the missing wedge of the real tomogram, because the pairs are made to test denoisers – a denoiser is not expected to restore directions that were not recorded. Methods that restore the missing wedge should therefore not be scored on these pairs.

### 6.2 Benchmark pairs

The labels provide the shapes and the arrangement of a real specimen, so no geometric model of a cell is needed. An earlier simulator took its specimen from a segmented volume in a similar way (Wan et al., 2017). The clean volume can only be as good as its labels (3.1), and labels can fall short in two ways. They can be incomplete if a visible structure has no class of its own, or imprecise if a label does not follow its structure, for example if a membrane label is broken or too thin. Even labels drawn by hand differ between annotators (Ruusuvuori et al., 2008). For PhantEM, label completeness matters more than label precision. Imprecise labels can be corrected when the pair is built, because the user can re-set the grey level of a class and redraw a membrane (4.2.5). Of the structures that are missing from the labels, only two kinds can be added: populations of round objects, and membranes. A larger structure without a label, such as an organelle, has to be labeled by hand first. This was the case for the spore interior of *CZ-E.hellem* (3.2). The labels of *CZ-HEK293T* are complete, because every visible structure has a class. They are not precise, because its membrane label is an automated prediction with gaps. We built the benchmark pair without relabeling in this case.

The grey level of every class is measured on the real volume. In cryo-ET, the missing wedge and the band pass of the tomogram are measured as well. The band pass describes which spatial frequencies the tomogram transmits, from coarse structure to fine detail (4.2.3). These measurements take the labels as exact. On three cryo-ET volumes, the measured class levels reproduced the real class means to 0.01 grey units, and on the other two to 0.4 and 1.4 (5.2). We still re-set class levels by eye on all five volumes, because a label that does not match its structure mixes the grey values of two structures into one class mean. The band pass differed between the five tomograms. The finest detail they transmit ranges from 40 to 146 Å, so one fixed setting would not have worked on all of them.

Labels do not describe what a class contains at a smaller scale, such as the ribosomes in the cytosol (3.2). The two modalities receive this content in different ways. We first treated focused ion beam scanning electron microscopy (FIB-SEM) like cryo-ET, with measured class levels and declared objects, and the resulting images did not look like the real ones. For FIB-SEM, a chain of measured steps therefore adds membrane profiles, textures and populations of small objects before the user declares anything (4.2.4). On the three FIB-SEM volumes of this paper, little else had to be declared after the chain (5.3). On the five cryo-ET volumes, our user declarations followed the same pattern: we added small dark objects in the cell and in the ice, and membranes where the labels were too thin or displaced (5.2). We made all declarations at the preview and ran every measurement afterwards (4.3).

A declared object is a sphere at a random position, with all spheres of one population having the same contrast (4.2.5). Real particles have more diverse shapes and are not placed at random. One user made all declarations, and we did not test how much the declarations of two users differ. The default settings of the FIB-SEM chain were set on *COSEM-hela-2* and used unchanged on the other two FIB-SEM volumes (5.3).

The content of a pair is therefore not a copy of the specimen, but it contains the structural details that a denoiser has to preserve under noise. The large shapes have the same outlines as the real specimen, while the membranes and small objects are matched to the real data in terms of size, number and contrast. We consider this sufficient for testing denoisers, because a denoiser is scored on how well it recovers such structure and not on whether each particle sits exactly where it does in the real cell.

### 6.3 Noise

The noise field is Gaussian noise with the power spectrum of a noise-only crop, a region of the real data without specimen (4.2.2). The power spectrum contains the magnitude of the noise at each spatial frequency. We use all three dimensions and do not average over directions. The noise field therefore keeps the correlation of the real noise between neighbouring pixels and between slices, and in cryo-ET its missing wedge. Earlier simulators added white noise, which is independent from pixel to pixel (Martinez-Sanchez et al., 2024), or noise with a spectrum averaged over all directions (Scheible et al., 2021). We tested the field on three volumes with two discriminators, which are classifiers trained to tell the real crop from the synthesized field (5.1). One of them sees only the power spectrum of small patches, and the other is a convolutional neural network (CNN). Neither could tell the field from the crop on any of the three volumes, while both white noise and a spectrum fitted with analytical functions were detected. The crop does not have to come from the volume that gives the labels. The crop of *CZ-S.pombe* comes from another tomogram of the same dataset (4.3), so its pair carries the noise and the tilt range of that tomogram.

In a tomogram, a region without specimen is not free of specimen content. For *CZ-HEK293T*, we split the recorded frames into two sets and reconstructed each set separately. The noise of these two half reconstructions is independent, yet they are correlated by 0.50 in the region of the crop (5.1). We read the shared part as content of the specimen, which the reconstruction spreads into the regions above and below it. Its power is part of the measured spectrum, so the field reproduces it as random noise. The field also has the same strength everywhere in the volume. We did not test whether the strength of the real noise depends on the local grey level (4.2.2).

We consider the field a sound stand-in for the real noise for two reasons. In everything that the two discriminators can measure, it could not be told from the real noise. When voxels of the real crop replaced the field in a pair, the six denoisers of 6.5 also kept their order on six of seven volumes (5.1). What the field lacks therefore had no effect that our tests could detect.

### 6.4 Comparison to real data

We compared the finished pair of each volume, which Section 5 calls the tuned pair, with the real volume it imitates (5.4). The pairs have about as many small dark spots as the real volume on six of the eight volumes, with 0.7 to 1.4 times the real count. The exceptions are *CZ-C.rein*, with 1.7 times the real count at the larger spot size, and *CZ-E.hellem*, with 1.9 times at both sizes. The discriminator that sees only the power spectrum separates the pair from the real volume with an area under the curve (AUC) of 0.59 to 0.89. An AUC of 0.5 means that the discriminator cannot tell the two apart, and 1 means that it always can. Each value is read against a ceiling, which is the AUC that the same discriminator reaches between the left and the right half of the real volume. On three volumes, the pair lies at or below this ceiling, and on the other five it lies 0.03 to 0.33 above it. The grey values inside the cell are distributed as in the real volume on four of the five cryo-ET volumes. On FIB-SEM they are skewed toward dark, as they are in the real volumes. These measures react when content is missing. Without the declarations, four of the five cryo-ET pairs have 0.04 to 0.60 of the real spot count.

The CNN tells every pair from its real volume. It reaches an AUC of 0.77 to 1.00, which is 0.08 to 0.44 above the ceiling on seven volumes. On *CZ-E.hellem*, the two halves of the real volume differ so much that the ceiling is 0.97 and carries no information. The pairs therefore do not pass as real data. We do not know which difference the network uses. The noise field is an unlikely candidate, because the network cannot tell it from the real noise (6.3). The pairs of *CZ-HEK293T* and *CZ-C.rein* also stay above their ceilings when voxels of the real crop replace the field (5.1). This points to the content, for example to the spherical objects or to structure that neither the labels nor the declarations cover. The coarse texture differs as well. On three volumes, it changes faster from slice to slice than in the real volume (5.4). The measures do not detect every fault. When we drew the membranes of *CZ-HEK293T* at twice their thickness and contrast, the spot count and the spectrum-only discriminator reacted, but the CNN did not (5.4). A likely reason is that the noise of this volume is 6.6 times as strong as its content, so the membranes are hard to see.

Neither result gives a clear indication whether a pair can be used. Agreement in such statistics does not show that two datasets are alike in other respects (Jiao et al., 2007; Theis et al., 2016), and a difference that a network detects does not have to affect a denoiser. A benchmark pair has to pose the same denoising problem as the real data. The test for this is whether denoisers behave on the pair as they do on real data (Gaidon et al., 2016).

### 6.5 Denoisers

We performed ablation tests by replacing either the noise or the image content of each pair and compared how six denoisers perform relative to each other: four classical filters and two neural networks trained on the noisy volume alone (4.6). The denoisers were scored by the peak signal to noise ratio (PSNR) against the clean volume. With voxels of the real crop in place of the synthesized field, the denoisers ranked in the same order on six of seven volumes, and one pair of denoisers changed order on the seventh (5.1). With all declared objects and membranes removed, all denoisers ranked in the same order on seven of eight volumes, and the top performing denoiser was the same on every volume (5.5). The ranking therefore depends neither on how the noise field was made nor on what the user declared. On five of the sixteen pairs, the lead of the first denoiser over the second is within its uncertainty. Both comparisons are made between variants of a pair that share labels, noise spectrum and noise level, so they do not show agreement with real data.

The amount of improvement does depend on the declared content. We measure the gain, which is the PSNR of the denoised volume minus that of the noisy input. On *CZ-B.bact*, the non-local means filter gains 11.0 dB without the declared content and 2.7 dB with it. On *CZ-S.pombe* and *CZ-E.hellem*, the largest differences are 2.2 and 1.6 dB, and on the other five volumes they are at most 0.5 dB (5.5). Without the declared content, the clean volume is nearly flat inside the cell. We attribute the larger gains to this, because a denoiser that mainly smoothes the image is then close to the reference almost everywhere. On *CZ-C.rein* and *CZ-HEK293T*, the gains did not change, although their clean volumes without declarations are flat too. In these two volumes, the noise is five to seven times as strong as the content. Because the gain can depend on the declared content, the declarations are part of the method, and the gain should be evaluated on the final pair.

A comparison with real data was possible on one volume. Each denoiser was applied to one half reconstruction of *CZ-HEK293T* and scored against the other (4.6). By PSNR, the real data and the pair agree on the first denoiser, the Gaussian filter, and on the last, Noise2Void. Of the 15 pairs of denoisers, 11 are in the same order, 2 are in opposite order and 2 are tied. Both reversals involve the filter BM3D, which ranks second on the real data and fifth on the pair. By the second score, the area under the Fourier shell correlation curve, which measures the agreement of two volumes at every spatial frequency (4.6), the two rankings do not agree. This comparison is a weak test: the reference on the real side is itself noisy, so its noise enters every score and compresses the differences between the denoisers. They gain 0.1 to 0.9 dB on the real data and 0.6 to 7.8 dB on the pair. The half reconstructions also lack the filter of the deposited tomogram, which the pair imitates (4.6). A single volume with a noisy reference cannot resolve whether a disagreement is a weakness of the pair or of the test.

Because the noise field contains the correlation of the real noise, the pairs can be used to test how a denoiser handles correlated noise. A pair with white noise cannot, because white noise has no spatial correlation. The two networks of the panel differ in this respect (2.5). Noise2Void assumes that the noise of a pixel is independent of its neighbours, and structured Noise2Void drops this assumption along one image axis. On the three volumes with the strongest noise, Noise2Void returned its input almost unchanged, with gains of −0.1 to 0.6 dB. It also gained only 0.1 dB on the real half reconstructions. Structured Noise2Void gained 0.4 to 2.1 dB more than Noise2Void on these pairs (5.5). Our results do not separate the effect of the correlation from that of the noise magnitude – on real data, the two networks performed similarly.

### 6.6 Using the benchmark pairs

Denoisers can only be directly compared by their ranking and by their gain on a single benchmark pair. Absolute PSNR values should not be compared between pairs, because the peak of the PSNR is the grey value range of the clean volume, which differs between pairs (4.6). The ranking can be read from a pair without declarations, while a gain should be read from the finished pair (6.5).

Generating a benchmark pair on a new dataset requires a label volume in which every visible structure has a class, and a region without specimen from the same or a comparable acquisition (3.1). A pair imitates the tomogram as it was deposited, with every processing step that the tomogram has passed. A user should therefore check how a deposited tomogram was processed before building a pair from it.

We consider these pairs useful to benchmark denoisers, including new methods. A benchmark pair serves as exact reference for denoising, which real data cannot provide. The simulated noise could not be told from the real noise by our tests, and its content has the same shapes as the real specimen and the same small structures as in the real images. The ranking of six denoisers was stable against the two main parts of the construction: noise field and the image content.

## 7. Limitations

We built benchmark pairs from eight volumes, five from cryo-electron tomography (cryo-ET) and three from focused ion beam scanning electron microscopy (FIB-SEM). Each pair covers one window, which is the part of the volume in which the pair is built and scored (3.1). The windows are small, measuring 176 to 512 px in the image plane, and five of them are only 33 to 64 slices deep (Table 1). The three FIB-SEM volumes are human cell lines from one source and have the same voxel size in the image plane. Our results for FIB-SEM therefore hold for data of this kind and may not carry over to other specimens, preparations or microscopes. The tool takes one voxel size per volume. On these three volumes, the spacing of the slices differs from the pixel size (Table 1), so the stated size of a declared object holds in the image plane and not exactly along z. The object populations that the chain calibrates are not affected, because they are matched to the raw volume in voxels. The labels of the eight volumes have different origins. Some are masks drawn or checked by an annotator, some are predictions of automated segmentation, and some were made by ourselves (3.2). The five tomograms also differ in how they were reconstructed and processed. With our eight volumes, we cannot separate the effects of these differences on our results.

No volume and no region was held out. The measured steps, our declarations of the structures that the labels miss, and all scores use the same window of each volume. The tool was developed in part on these volumes, and the default settings of the FIB-SEM chain were set on one of them (5.3). The results therefore do not show how the tool performs on a volume it has not seen. All judgements at the preview were made by one person (6.2). They include the class levels, and on three cryo-ET volumes also parameters of the bandpass, which describes the spatial frequencies that a tomogram transmits (5.2).

The noise of a pair is synthesized from the power spectrum of a noise-only crop, a region of the real data without specimen (4.2.2). The power spectrum gives the strength of the noise at every spatial frequency and in every direction. We estimated it once per volume, from one crop of 128 to 370 px in the image plane and 23 to 100 slices. An estimate from a single crop scatters at random around the true spectrum, and this scatter is copied into every noise field of the pair (Penczek, 2010). The magnitude of the noise is set from one band of spatial frequencies, measured on one class of the window (4.2.2). Structure in the specimen within that band would thus inflate this estimate. We compared the synthesized noise with the real noise on three of the eight volumes (5.1).

The spot count compares how many small dark spots the pair and the real volume contain. It does not compare where the spots lie or how they are arranged (4.5). Every pair was built with three noise fields, so the spread that we report between noise fields rests on three values.

The panel contains six denoisers. All of them work on single slices, with settings and a training budget that were fixed beforehand (4.6). We did not test a denoiser that works in three dimensions. We also did not test a supervised network, which is trained on pairs of noisy and noise-free images, or whether the pairs can serve as training data for one. The rankings we report hold for these six denoisers. The agreement between the pairs and real data rests on one comparison on one cryo-ET volume, in which the reference on the real side was itself noisy (6.5). For FIB-SEM, we have no comparison with real data.

## 8. Availability

### Benchmark pairs

The tuned pairs of the eight volumes (4.3) are deposited at Zenodo under the DOI 10.5281/zenodo.22084921 (Fortune and Kollmannsberger, 2026) under a CC BY 4.0 licence. Each pair consists of two TIFF stacks, the clean volume and the noisy volume with one of the three noise realizations. The deposit holds no real image data and no labels. The original volumes and their labels are available from the CZ CryoET Data Portal, EMPIAR and OpenOrganelle under the accessions listed in Table 1.

### Code

The browser application (4.2.6, Supplement S4) is available at https://github.com/lucasfortune/phantem under the BSD 3-Clause licence. This work describes version 2.0. The repository holds the application with the code behind it, which renders the clean volume, synthesizes the noise, builds a pair and computes the measures of 4.4 and 4.5. The application runs on the user’s own machine and builds pairs from the user’s own volumes.

## ACKNOWLEDGEMENTS

We thank the authors of the public datasets used in this work for depositing their image volumes and labels, and the teams of the CZ CryoET Data Portal, EMPIAR and OpenOrganelle for making them available.

## AUTHOR CONTRIBUTIONS

L.F. conceived the project, developed the method and the software, carried out the experiments, prepared the figures and wrote the first draft. P.K. supervised the work, advised on the method and the figures, and reviewed and edited the manuscript.

## Supplementary Information

### S1. The eight volumes in detail

For each volume, we report the classes in the window, their roles (4.2.1), the class levels of the untuned and the tuned pair, and the object populations and membranes of the tuned pair. For the cryo-ET volumes also the values of the measured nodes (4.2.3) and the positions of the window and the noise-only crop. Positions are given as z, y, x in voxels. Class levels are in the grey units of each volume. In cryo-ET, only the differences between the levels of a volume matter, because the mean of the clean volume is set to that of the real window (4.2.3).

#### CZ-B.bact

Window: [170:290, 185:585, 177:577] of tomogram 52305. Noise-only crop: [180:280, 510:710, 0:200] of the same tomogram.

| **measured value** |  |
|---|---|
| scale factor of the noise field | 1.35 |
| wedge filter | measured angular profile of the crop |
| transmission A | 0.04 |
| knee | 78 Å |
| cutoff | 40 Å |
| fraction explained by the transfer | 0.59 (applied by the rule) |
| largest deviation of a class mean after the level solve | 0.01 grey |
| transfer of the tuned pair, set by hand | A 0.09, knee 50 Å, cutoff 40 Å |

| **class** | **share of the window** | **role** | **level, untuned** | **level, tuned** | **object populations of the tuned pair** | **membrane of the tuned pair** |
|---|---|---|---|---|---|---|
| 0 unlabeled | 35.2 % | matrix | 57.55 | 41.76 | small, radius 1 to 3 nm, coverage 0.05, contrast −7; large, radius 10 to 18 nm, coverage 0.004, contrast −8 |  |
| 1 membrane | 7.6 % | other | 37.79 | 30.69 |  | 2.5 nm, contrast +12 |
| 2 periplasmic space | 10.0 % | other | 43.80 | 42.75 | small, radius 1 to 6 nm, coverage 0.7, contrast −12, overlap allowed |  |
| 3 cytoplasm | 45.0 % | interior | 37.24 | 38.33 | large, radius 6 to 13 nm, coverage 0.3, contrast −16; small, radius 1 to 7 nm, coverage 0.8, contrast −14, overlap allowed |  |
| 4 dense body | 2.0 % | other | 20.94 | 26.13 | large, radius 2 to 5 nm, coverage 0.7, contrast +18 |  |
| 5 flagellum | 0.2 % | other | 43.27 | 36.52 |  |  |

#### CZ-C.rein

Window: [208:272, 172:684, 418:930] of the EMPIAR-11830 reconstruction. Noise-only crop: [412:512, 315:507, 108:300] of the same reconstruction.

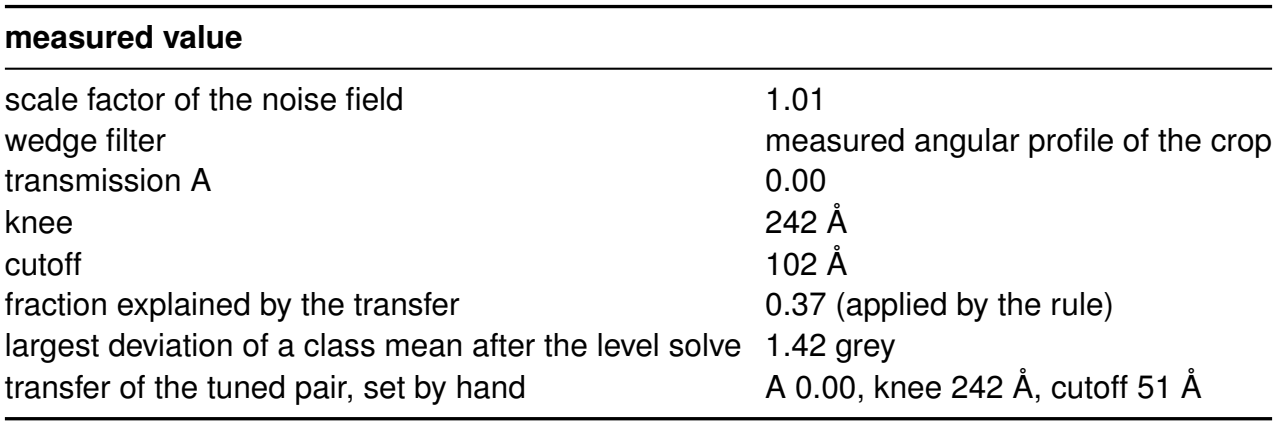

| **class** | **share of the window** | **role** | **level, untuned** | **level, tuned** | **object populations of the tuned pair** | **membrane of the tuned pair** |
|---|---|---|---|---|---|---|
| 0 unlabeled | 0.1 % | other | 293.40 | 175.46 |  |  |
| 1 cytoplasm* | 35.8 % | interior | 115.67 | 125.36 | small, radius 1 to 4 nm, coverage 0.1, contrast −85.8, overlap allowed; large, radius 10 to 18 nm, coverage 0.042, contrast −89.4 |  |
| 2 nucleoplasm* | 39.3 % | matrix | 172.59 | 179.24 | small, radius 1 to 4.5 nm, coverage 0.1, contrast −90, overlap allowed | 2 nm, contrast +40, toward class 7 |
| 3 cytoplasmic vesicle* | 6.7 % | other | 144.54 | 151.90 | small, radius 1 to 4 nm, coverage 0.015, contrast −120 |  |
| 4 membrane (MemBrain-seg)* | 1.0 % | other | 81.10 | 91.88 |  |  |
| 5 endoplasmic reticulum* | 3.1 % | other | 159.28 | 162.68 |  |  |
| 6 membrane (CNN)* | 2.2 % | other | 70.23 | 82.97 |  |  |
| 7 nuclear envelope* | 8.4 % | other | 115.49 | 135.62 | small, radius 1 to 3 nm, coverage 0.03, contrast −120 | 4 nm, contrast −30 |
| 8 ribosome* | 1.9 % | other | 51.12 | 68.51 |  |  |
| 10 nuclear pore* | 1.3 % | other | 113.93 | 123.50 | small, radius 1 to 3 nm, coverage 0.15, contrast −90 |  |
| 12 proteasome complex* | 0.1 % | other | 53.45 | 73.66 |  |  |
| 14 CCT chaperonin* | 0.0 % | other | 117.69 | 117.69 |  |  |

The labels were deposited for the tomogram of the portal. That tomogram differs from the reconstruction used here by a shift and a rotation of 2.00 degrees about the tilt axis. The transform was fitted on 75 blocks (residual 0.17, 0.09 and 0.09 voxel in z, y and x) and applied to the labels with nearest-neighbour resampling.

#### CZ-E.hellem

Window: [60:100, 105:281, 175:463] of tomogram 16252. Noise-only crop: [52:75, 103:253, 86:236] of the same tomogram.

| **measured value** |  |
|---|---|
| scale factor of the noise field | 48.48 |
| wedge filter | declared fan |
| transmission A | 0.26 |
| knee | 2000 Å |
| cutoff | 53 Å |
| fraction explained by the transfer | 0.07 (not applied by the rule, switched on by hand) |
| largest deviation of a class mean after the level solve | 0.41 grey |

| **class** | **share of the window** | **role** | **level, untuned** | **level, tuned** | **object populations of the tuned pair** | **membrane of the tuned pair** |
|---|---|---|---|---|---|---|
| 0 unlabeled | 54.5 % | matrix | 190.35 | 204.35 | small, radius 1 to 3 nm, coverage 0.005, contrast −80 |  |
| 1 endospore | 5.7 % | other | 173.59 | 177.65 | small, radius 1 to 7 nm, coverage 0.55, contrast −147, overlap allowed |  |
| 2 exospore | 3.7 % | other | 91.67 | 96.16 |  | 5 nm, contrast −35, toward class background |
| 3 polaroplast | 0.7 % | other | 142.32 | 132.20 | small, radius 1 to 3 nm, coverage 0.15, contrast −80 | 6 nm, contrast −45 |
| 4 plasma membrane | 1.5 % | other | 103.85 | 80.00 |  |  |
| 8 extra-membranous vesicle | 0.1 % | other | 111.12 | 54.60 |  |  |
| 9 spore interior (ours) | 4.3 % | other | 128.99 | 130.30 |  | 4 nm, contrast −50, toward class 7 |
| 10 spore interior (ours) | 3.5 % | other | 153.35 | 153.90 |  | 4 nm, contrast −40, toward class 6 |

The window is an 8-bit copy of the tomogram, and the crop keeps the original values. The tilt range of −48 to +48 degrees is declared, and the transfer is switched on by hand in both pairs. 26 % of the crop lies inside the window, in unlabeled ice.

#### CZ-S.pombe

Window: [187:220, 8:392, 373:757] of tomogram 622. Noise-only crop: [230:330, 210:510, 369:669] of tomogram 621 (run 241).

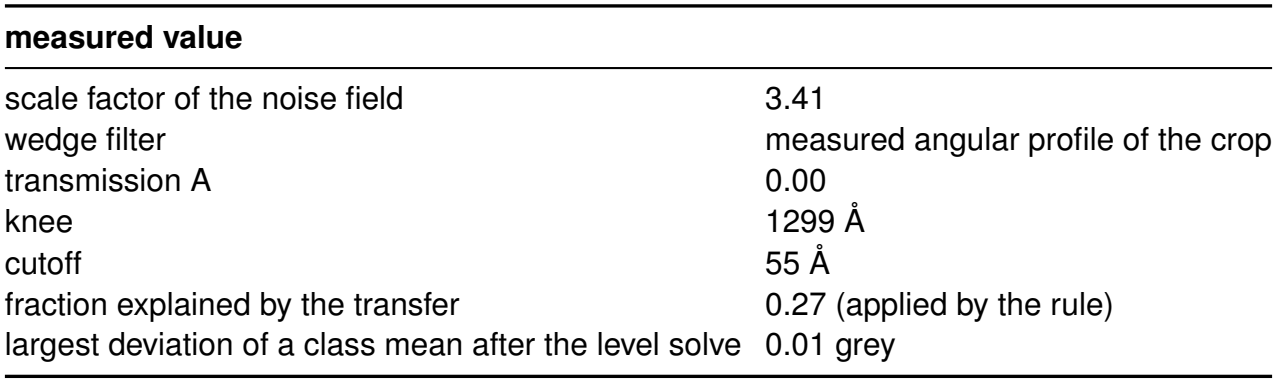

| **measured value** |  |
|---|---|
| scale factor of the noise field | 3.41 |
| wedge filter | measured angular profile of the crop |
| transmission A | 0.00 |
| knee | 1299 Å |
| cutoff | 55 Å |
| fraction explained by the transfer | 0.27 (applied by the rule) |
| largest deviation of a class mean after the level solve | 0.01 grey |

| **class** | **share of the window** | **role** | **level, untuned** | **level, tuned** | **object populations of the tuned pair** | **membrane of the tuned pair** |
|---|---|---|---|---|---|---|
| 0 unlabeled | 5.7 % | matrix | 127.15 | 127.15 | small, radius 1 to 3 nm, coverage 0.015, contrast −41.1, overlap allowed |  |
| 1 cytoplasm | 88.3 % | interior | 133.27 | 133.27 | large, radius 6 to 14 nm, coverage 0.17, contrast −40; small, radius 1 to 4 nm, coverage 0.16, contrast −70, overlap allowed |  |
| 2 nucleus | 0.5 % | other | 120.99 | 126.11 | small, radius 1 to 4 nm, coverage 0.16, contrast −60, overlap allowed |  |
| 6 nuclear envelope | 1.0 % | other | 132.89 | 132.89 | small, radius 1 to 3 nm, coverage 0.1, contrast −45, overlap allowed |  |
| 9 endoplasmic reticulum | 2.9 % | other | 133.40 | 127.72 | small, radius 1 to 4 nm, coverage 0.1, contrast −55, overlap allowed | 5.5 nm, contrast −45 |
| 11 vesicle | 0.1 % | other | 124.65 | 124.65 |  |  |

The window is an 8-bit copy of the tomogram, and the crop keeps the original values. The crop comes from another tomogram of the dataset, whose tilt series covers −44 to +42 degrees where that of the volume covers −50 to +46.

#### CZ-HEK293T

Window: [125:225, 84:483, 18:417] of tomogram 22058. Noise-only crop: [1:81, 36:406, 97:467] of the same tomogram.

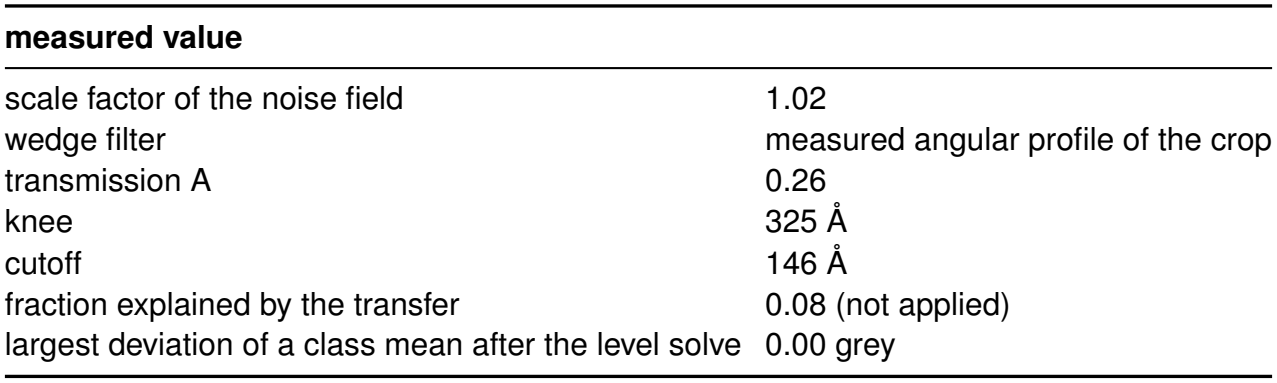

| **measured value** |  |
|---|---|
| scale factor of the noise field | 1.02 |
| wedge filter | measured angular profile of the crop |
| transmission A | 0.26 |
| knee | 325 Å |
| cutoff | 146 Å |
| fraction explained by the transfer | 0.08 (not applied) |
| largest deviation of a class mean after the level solve | 0.00 grey |

| **class** | **share of the window** | **role** | **level, untuned** | **level, tuned** | **object populations of the tuned pair** | **membrane of the tuned pair** |
|---|---|---|---|---|---|---|
| 0 unlabeled | 82.0 % | matrix | 0.21 | −0.20 | large, radius 4 to 14 nm, coverage 0.1, contrast −1.1, overlap allowed; small, radius 1 to 3 nm, coverage 0.01, contrast −1.1, overlap allowed |  |
| 1 membrane | 4.8 % | other | −0.51 | −0.64 |  | 7 nm, contrast −3.5 |
| 2 lysosome | 4.1 % | other | 0.13 | −0.29 |  | 1 nm, contrast +2.3, toward class 1 |
| 3 mitochondrion | 1.2 % | other | −0.01 | −0.00 |  |  |
| 4 cytosolic ribosome | 5.3 % | other | −0.26 | −0.64 |  |  |
| 5 microtubule | 2.6 % | other | −0.04 | −0.49 |  | 2 nm, contrast −4 |

#### COSEM-macrophage-2

Window: [5567:5631, 273:529, 8490:8746] of the jrc_macrophage-2 image volume at full resolution (the raw volume is ground-truth crop 49, [5471:5727, 273:529, 8490:8746]). Noise-only crop: [5070:5170, 1347:1547, 1529:1729] of the same image volume.

The steps of the chain in the order in which they ran, with the classes of each step and what the step measured or set. For the texture tool the two numbers are the power of the clean volume in the low and in the middle frequency band after the step (0.005 to 0.08 and 0.08 to 0.2 cycles per pixel), as a fraction of the power that the raw volume has above the noise.

| **step** | **tool** | **classes** | **result** |
|---|---|---|---|
| 1 | membrane | 2 plasma membrane, 8 vesicle membrane, 12 lysosome membrane, 16 ER membrane | cross-section profile measured and imposed |
| 2 | level | 1 extracellular space, 9 vesicle lumen, 13 lysosome lumen, 17 ER lumen | 1 extracellular space: level moved by +0.3; 9 vesicle lumen: level moved by +0.3; 13 lysosome lumen: level moved by −0.8; 17 ER lumen: level moved by +0.5 |
| 3 | ribosome | 35 cytosol | 149 spots detected in the raw volume, 101 in the clean volume after the step; population: radius 4 to 10 nm, coverage 0.00994, contrast −10, 0.75 in clusters of 26 nm radius |
| 4 | small-dot | 35 cytosol | population A: radius 4 nm, coverage 0.00017, contrast −10; population B: radius 5 nm, coverage 0.031, contrast −5; class level moved by +0.5 to match the most common grey value |
| 5 | texture | 35 cytosol | power after the step, low / middle band: 0.67 / 0.71; field standard deviation 0.9 |
| 6 | slow-field | 35 cytosol | field standard deviation 1.2 |
| 7 | texture | 9 vesicle lumen | skipped: the class is too small for texture patches (see the donor rule in a later step) |
| 8 | small-dot | 13 lysosome lumen | population A: radius 7.5 nm, coverage 0.0027, contrast −6.85 |
| 9 | texture | 13 lysosome lumen | power after the step, low / middle band: not resolved by the 8 px patches of a small class / 0.69; field standard deviation 0.5 |
| 10 | slow-field | 13 lysosome lumen | field standard deviation 1.2 |
| 11 | small-dot | 17 ER lumen | population A: radius 5 nm, coverage 0.027, contrast −3.43 |
| 12 | texture | 17 ER lumen | power after the step, low / middle band: not resolved by the 8 px patches of a small class / 1.21; field standard deviation 0.6 |
| 13 | slow-field | 17 ER lumen | field standard deviation 1.5 |
| 14 | texture | 1 extracellular space | power after the step, low / middle band: no power above the noise in the raw volume / no power above the noise in the raw volume; field standard deviation 0.0 |
| 15 | slow-field | 1 extracellular space | field standard deviation 0.4 |
| 16 | texture | 1 extracellular space | spectrum shape taken from class 35 cytosol (donor rule); standard deviation of the grey values in the class: 1.6 in the raw volume, 1.6 before and 1.6 after the step |
| 17 | texture | 9 vesicle lumen | spectrum shape taken from class 13 lysosome lumen (donor rule); standard deviation of the grey values in the class: 1.5 in the raw volume, 1.5 before and 1.5 after the step |

| **class** | **share of the window** | **role** | **level, untuned** | **level, tuned** | **object populations of the tuned pair** | **membrane of the tuned pair** |
|---|---|---|---|---|---|---|
| 1 extracellular space | 32.7 % | extracellular | 226.60 | 226.60 |  |  |
| 2 plasma membrane | 6.0 % | membrane | 223.62 | 223.62 |  |  |
| 8 vesicle membrane | 0.1 % | membrane | 225.83 | 225.83 |  |  |
| 9 vesicle lumen | 0.1 % | lumen | 225.33 | 225.33 |  |  |
| 12 lysosome membrane | 0.9 % | membrane | 223.74 | 223.74 |  |  |
| 13 lysosome lumen | 1.5 % | lumen | 220.75 | 220.75 | small, radius 7.5 to 7.5 nm, coverage 0.00272, contrast −6.85 (from the chain) |  |
| 16 ER membrane | 1.7 % | membrane | 225.82 | 225.82 |  |  |
| 17 ER lumen | 2.2 % | lumen | 229.15 | 229.15 | small, radius 5 to 5 nm, coverage 0.0266, contrast −3.43 (from the chain) |  |
| 35 cytosol | 54.8 % | cytosol | 228.89 | 228.89 | small, radius 4 to 12 nm, coverage 0.03, contrast −10, 0.75 of them in clusters of 26 nm radius, overlap allowed (from the chain: small, radius 4 to 10 nm, coverage 0.00994, contrast −10, 0.75 of them in clusters of 26 nm radius); small, radius 4 to 4 nm, coverage 0.000173, contrast −10 (from the chain); small, radius 5 to 5 nm, coverage 0.031, contrast −5 (from the chain) |  |

#### COSEM-jurkat-1

Window: [2175:2239, 1380:1620, 1755:1995] of the jrc_jurkat-1 image volume at full resolution (the raw volume is ground-truth crop 112, [1975:2475, 1375:1625, 1625:2125]). Noise-only crop: [4295:4395, 2313:2441, 2075:2203] of the same image volume.

The steps of the chain in the order in which they ran, with the classes of each step and what the step measured or set. For the texture tool the two numbers are the power of the clean volume in the low and in the middle frequency band after the step (0.005 to 0.08 and 0.08 to 0.2 cycles per pixel), as a fraction of the power that the raw volume has above the noise.

| **step** | **tool** | **classes** | **result** |
|---|---|---|---|
| 1 | membrane | 2 plasma membrane, 8 vesicle membrane, 10 MVB membrane, 16 ER membrane | cross-section profile measured and imposed |
| 2 | level | 1 extracellular space, 4 mito lumen, 11 MVB lumen, 17 ER lumen | 1 extracellular space: level moved by +0.0; 4 mito lumen: level moved by +0.5; 11 MVB lumen: level moved by +1.0; 17 ER lumen: level moved by +0.9 |
| 3 | membrane | 3 mito membrane | cross-section profile measured and imposed |
| 4 | ribosome | 35 cytosol | 123 spots detected in the raw volume, 106 in the clean volume after the step; population: radius 4 to 7 nm, coverage 0.00129, contrast −20.1, 0.9 in clusters of 26 nm radius |
| 5 | small-dot | 35 cytosol | population A: radius 12 nm, coverage 0.0022, contrast −20.1; population B: radius 4 nm, coverage 0.017, contrast −10.1; class level moved by +0.2 to match the most common grey value |
| 6 | texture | 35 cytosol | power after the step, low / middle band: 0.65 / 0.77; field standard deviation 1.0 |
| 7 | slow-field | 35 cytosol | field standard deviation 1.0 |
| 8 | small-dot | 4 mito lumen | population A: radius 6 nm, coverage 0.015, contrast −7.23; population B: radius 6 nm, coverage 0.01, contrast −3.62 |
| 9 | texture | 4 mito lumen | power after the step, low / middle band: not resolved by the 8 px patches of a small class / 0.84; field standard deviation 1.0 |
| 10 | slow-field | 4 mito lumen | field standard deviation 0.7 |
| 11 | small-dot | 11 MVB lumen |  |
| 12 | texture | 11 MVB lumen | power after the step, low / middle band: not resolved by the 8 px patches of a small class / no power above the noise in the raw volume; field standard deviation 0.0 |
| 13 | slow-field | 11 MVB lumen | field standard deviation 3.1 |
| 14 | small-dot | 17 ER lumen | population A: radius 6 nm, coverage 0.0058, contrast −7.23; population B: radius 5 nm, coverage 0.05, contrast −3.62 |
| 15 | texture | 17 ER lumen | power after the step, low / middle band: not resolved by the 8 px patches of a small class / 0.83; field standard deviation 1.1 |
| 16 | slow-field | 17 ER lumen | field standard deviation 0.2 |
| 17 | texture | 1 extracellular space | power after the step, low / middle band: 0.29 / 0.81; field standard deviation 0.3 |
| 18 | slow-field | 1 extracellular space | field standard deviation 0.6 |
| 19 | double-membrane | 3 mito membrane | smoothness of the field 3 px, contrast along the band 0.45 in the raw volume and 0.15 after the step |
| 20 | texture | 3 mito membrane | power after the step, low / middle band: not resolved by the 8 px patches of a small class / 0.41; field standard deviation 0.4; applied at half strength |
| 21 | texture | 11 MVB lumen | spectrum shape taken from class 3 mito membrane (donor rule); standard deviation of the grey values in the class: 1.8 in the raw volume, 3.2 before and 3.2 after the step |

| **class** | **share of the window** | **role** | **level, untuned** | **level, tuned** | **object populations of the tuned pair** | **membrane of the tuned pair** |
|---|---|---|---|---|---|---|
| 1 extracellular space | 25.8 % | extracellular | 226.38 | 226.38 |  |  |
| 2 plasma membrane | 4.2 % | membrane | 223.72 | 223.72 |  |  |
| 3 mito membrane | 3.3 % | membrane | 224.38 | 224.38 |  |  |
| 4 mito lumen | 4.5 % | lumen | 227.06 | 227.06 | small, radius 6 to 6 nm, coverage 0.0153, contrast −7.23 (from the chain); small, radius 6 to 6 nm, coverage 0.0101, contrast −3.62 (from the chain) |  |
| 8 vesicle membrane | 0.0 % | membrane | 224.59 | 224.59 |  |  |
| 10 MVB membrane | 1.1 % | membrane | 225.87 | 225.87 |  |  |
| 11 MVB lumen | 1.8 % | lumen | 229.73 | 229.73 | small, radius 4 to 4 nm, coverage 0.02, contrast −11.6 (from the chain: small, radius 4 to 4 nm, coverage 0.00213, contrast −3.62) |  |
| 16 ER membrane | 1.0 % | membrane | 226.14 | 226.14 |  |  |
| 17 ER lumen | 1.5 % | lumen | 228.30 | 228.30 | small, radius 6 to 6 nm, coverage 0.00583, contrast −7.23 (from the chain); small, radius 5 to 5 nm, coverage 0.05, contrast −3.62 (from the chain) |  |
| 35 cytosol | 56.7 % | cytosol | 228.12 | 228.12 | small, radius 4 to 7 nm, coverage 0.01, contrast −15.1, 0.9 of them in clusters of 26 nm radius, overlap allowed (from the chain: small, radius 4 to 7 nm, coverage 0.00129, contrast −20.1, 0.9 of them in clusters of 26 nm radius); small, radius 10 to 10 nm, coverage 0.015, contrast −15.1, overlap allowed (from the chain: small, radius 12 to 12 nm, coverage 0.00218, contrast −20.1); small, radius 4 to 4 nm, coverage 0.0169, contrast −10.1 (from the chain) |  |

#### COSEM-hela-2

| **step** | **tool** | **classes** | **result** |
|---|---|---|---|
| 1 | membrane | 2 plasma membrane, 8 vesicle membrane, 10 MVB membrane, 12 lysosome membrane, 16 ER membrane, 18 ERES membrane, 30 microtubule out | cross-section profile measured and imposed |
| 2 | level | 1 extracellular space, 4 mito lumen, 5 mito DNA, 9 vesicle lumen, 11 MVB lumen, 13 lysosome lumen, 17 ER lumen, 19 ERES lumen, 36 microtubule in | 1 extracellular space: level moved by +0.1; 4 mito lumen: level moved by +0.6; 5 mito DNA: level moved by −4.3; 9 vesicle lumen: level moved by +2.7; 11 MVB lumen: level moved by +6.6; 13 lysosome lumen: level moved by −2.6; 17 ER lumen: level moved by +7.7; 19 ERES lumen: level moved by +7.3; 36 microtubule in: level moved by +0.8 |
| 3 | membrane | 3 mito membrane | cross-section profile measured and imposed |
| 4 | ribosome | 35 cytosol | 4637 spots detected in the raw volume, 3872 in the clean volume after the step; population: radius 8 to 13 nm, coverage 0.026, contrast −41.5, 0.75 in clusters of 38 nm radius |
| 5 | small-dot | 35 cytosol | population A: radius 4 nm, coverage 0.00093, contrast −41.5; population B: radius 5 nm, coverage 0.041, contrast −20.8; class level moved by +3.3 to match the most common grey value |
| 6 | texture | 35 cytosol | power after the step, low / middle band: 0.60 / 0.73; field standard deviation 4.2 |
| 7 | slow-field | 35 cytosol | field standard deviation 4.8 |
| 8 | small-dot | 4 mito lumen | population A: radius 6 nm, coverage 0.029, contrast −22.6; population B: radius 6 nm, coverage 0.034, contrast −11.3 |
| 9 | texture | 4 mito lumen | power after the step, low / middle band: 0.51 / 0.70; field standard deviation 3.9 |
| 10 | slow-field | 4 mito lumen | field standard deviation 2.8 |
| 11 | texture | 5 mito DNA | skipped: the class is too small for texture patches (see the donor rule in a later step) |
| 12 | texture | 9 vesicle lumen | skipped: the class is too small for texture patches (see the donor rule in a later step) |
| 13 | small-dot | 11 MVB lumen | population A: radius 8 nm, coverage 0.0068, contrast −22.6 |
| 14 | texture | 11 MVB lumen | power after the step, low / middle band: not resolved by the 8 px patches of a small class / 1.00; field standard deviation 3.0 |
| 15 | slow-field | 11 MVB lumen | field standard deviation 4.8 |
| 16 | texture | 13 lysosome lumen | skipped: the class is too small for texture patches (see the donor rule in a later step) |
| 17 | small-dot | 17 ER lumen | population A: radius 6 nm, coverage 0.015, contrast −22.6; population B: radius 6 nm, coverage 0.03, contrast −11.3 |
| 18 | texture | 17 ER lumen | power after the step, low / middle band: not resolved by the 8 px patches of a small class / 0.89; field standard deviation 3.0 |
| 19 | slow-field | 17 ER lumen | field standard deviation 3.8 |
| 20 | small-dot | 19 ERES lumen |  |
| 21 | texture | 19 ERES lumen | power after the step, low / middle band: not resolved by the 8 px patches of a small class / 1.01; field standard deviation 0.6 |
| 22 | slow-field | 19 ERES lumen | field standard deviation 9.4 |
| 23 | texture | 36 microtubule in | skipped: the class is too small for texture patches (see the donor rule in a later step) |
| 24 | texture | 1 extracellular space | power after the step, low / middle band: 35.72 / 2.32; field standard deviation 0.5 |
| 25 | slow-field | 1 extracellular space | field standard deviation 1.7 |
| 26 | double-membrane | 3 mito membrane | smoothness of the field 6 px, contrast along the band 1.54 in the raw volume and 1.28 after the step |
| 27 | texture | 3 mito membrane | power after the step, low / middle band: not resolved by the 8 px patches of a small class / 0.31; field standard deviation 1.6; applied at half strength |
| 28 | texture | 5 mito DNA | spectrum shape taken from class 19 ERES lumen (donor rule); standard deviation of the grey values in the class: 9.5 in the raw volume, 5.1 before and 9.5 after the step |
| 29 | texture | 9 vesicle lumen | spectrum shape taken from class 19 ERES lumen (donor rule); standard deviation of the grey values in the class: 7.0 in the raw volume, 5.0 before and 7.0 after the step |
| 30 | texture | 13 lysosome lumen | spectrum shape taken from class 19 ERES lumen (donor rule); standard deviation of the grey values in the class: 6.9 in the raw volume, 5.3 before and 7.1 after the step |
| 31 | texture | 36 microtubule in | spectrum shape taken from class 19 ERES lumen (donor rule); standard deviation of the grey values in the class: 5.9 in the raw volume, 5.1 before and 5.9 after the step |

| **class** | **share of the window** | **role** | **level, untuned** | **level, tuned** | **object populations of the tuned pair** | **membrane of the tuned pair** |
|---|---|---|---|---|---|---|
| 1 extracellular space | 0.3 % | extracellular | 161.86 | 161.86 |  |  |
| 2 plasma membrane | 0.4 % | membrane | 148.55 | 148.55 |  |  |
| 3 mito membrane | 12.3 % | membrane | 144.63 | 144.63 |  |  |
| 4 mito lumen | 25.7 % | lumen | 160.57 | 160.57 | small, radius 6 to 6 nm, coverage 0.0285, contrast −22.6 (from the chain); small, radius 6 to 6 nm, coverage 0.0338, contrast −11.3 (from the chain) |  |
| 5 mito DNA | 0.0 % | lumen | 136.49 | 136.49 |  |  |
| 8 vesicle membrane | 0.0 % | membrane | 150.22 | 150.22 |  |  |
| 9 vesicle lumen | 0.0 % | lumen | 149.39 | 149.39 |  |  |
| 10 MVB membrane | 0.2 % | membrane | 147.42 | 147.42 |  |  |
| 11 MVB lumen | 0.5 % | lumen | 155.46 | 155.46 | small, radius 8 to 8 nm, coverage 0.00676, contrast −22.6 (from the chain) |  |
| 12 lysosome membrane | 0.0 % | membrane | 147.07 | 147.07 |  |  |
| 13 lysosome lumen | 0.0 % | lumen | 139.04 | 139.04 |  |  |
| 16 ER membrane | 2.4 % | membrane | 144.95 | 144.95 |  |  |
| 17 ER lumen | 3.8 % | lumen | 150.82 | 150.82 | small, radius 6 to 6 nm, coverage 0.0148, contrast −22.6 (from the chain); small, radius 6 to 6 nm, coverage 0.0303, contrast −11.3 (from the chain) |  |
| 18 ERES membrane | 0.3 % | membrane | 148.73 | 148.73 |  |  |
| 19 ERES lumen | 0.3 % | lumen | 154.33 | 154.33 | small, radius 6 to 6 nm, coverage 0.00119, contrast −11.3 (from the chain) |  |
| 30 microtubule out | 0.3 % | membrane | 157.11 | 157.11 |  |  |
| 35 cytosol | 53.2 % | cytosol | 160.15 | 160.15 | small, radius 8 to 13 nm, coverage 0.031, contrast −41.5, 0.75 of them in clusters of 38 nm radius, overlap allowed (from the chain: small, radius 8 to 13 nm, coverage 0.026, contrast −41.5, 0.75 of them in clusters of 38 nm radius); small, radius 4 to 4 nm, coverage 0.000928, contrast −41.5, overlap allowed (from the chain: small, radius 4 to 4 nm, coverage 0.000928, contrast −41.5); small, radius 5 to 5 nm, coverage 0.041, contrast −20.8, overlap allowed (from the chain: small, radius 5 to 5 nm, coverage 0.041, contrast −20.8) |  |
| 36 microtubule in | 0.1 % | lumen | 159.11 | 159.11 |  |  |

Window: [3999:4249, 200:600, 7800:8200] of the jrc_hela-2 image volume at full resolution (the raw volume is ground-truth crop 3, [3999:4249, 200:600, 7800:8200]). Noise-only crop: [4075:4175, 924:1124, 860:1060] of the same image volume.

The steps of the chain in the order in which they ran, with the classes of each step and what the step measured or set. For the texture tool the two numbers are the power of the clean volume in the low and in the middle frequency band after the step (0.005 to 0.08 and 0.08 to 0.2 cycles per pixel), as a fraction of the power that the raw volume has above the noise.

### S2. Diagnostics of the noise-only crops

The noise field is Gaussian and has no separate term for banding (4.2.2). The table shows, for the noise-only crop of each volume, how far the crop departs from these two assumptions. Banding is a pattern of stripes that are constant along one image axis. The diagnostic fits a stripe component to the crop and reports the share of the noise variance that it holds. A share of 0 means that the stripes of the crop do not exceed what noise without banding produces. The skew and the excess kurtosis describe the distribution of the grey values of the crop. Both are 0 for a Gaussian distribution. A positive excess kurtosis means heavier tails. We did not test whether the strength of the noise depends on the local grey level.

| **volume** | **size of the crop (z × y × x)** | **banding, share of the noise variance** | **skew** | **excess kurtosis** |
|---|---|---|---|---|
| CZ-B.bact | 100 × 200 × 200 | 0.0 % | −0.08 | +0.96 |
| CZ-C.rein | 100 × 192 × 192 | 0.0 % | +0.01 | −0.00 |
| CZ-E.hellem | 23 × 150 × 150 | 0.0 % | +0.08 | +0.03 |
| CZ-S.pombe | 100 × 300 × 300 | 0.0 % | −0.01 | +0.01 |
| CZ-HEK293T | 80 × 370 × 370 | 0.0 % | +0.02 | +0.01 |
| COSEM-macrophage-2 | 100 × 200 × 200 | 0.7 % | −0.04 | +0.03 |
| COSEM-jurkat-1 | 100 × 128 × 128 | 2.3 % | −0.05 | +0.03 |
| COSEM-hela-2 | 100 × 200 × 200 | 0.2 % | −0.03 | +0.03 |

### S3. Fixed constants of the measured nodes

The measured nodes of 4.2.2 to 4.2.4 use the constants below. They were the same for all volumes of this paper. The user cannot change them in the browser application.

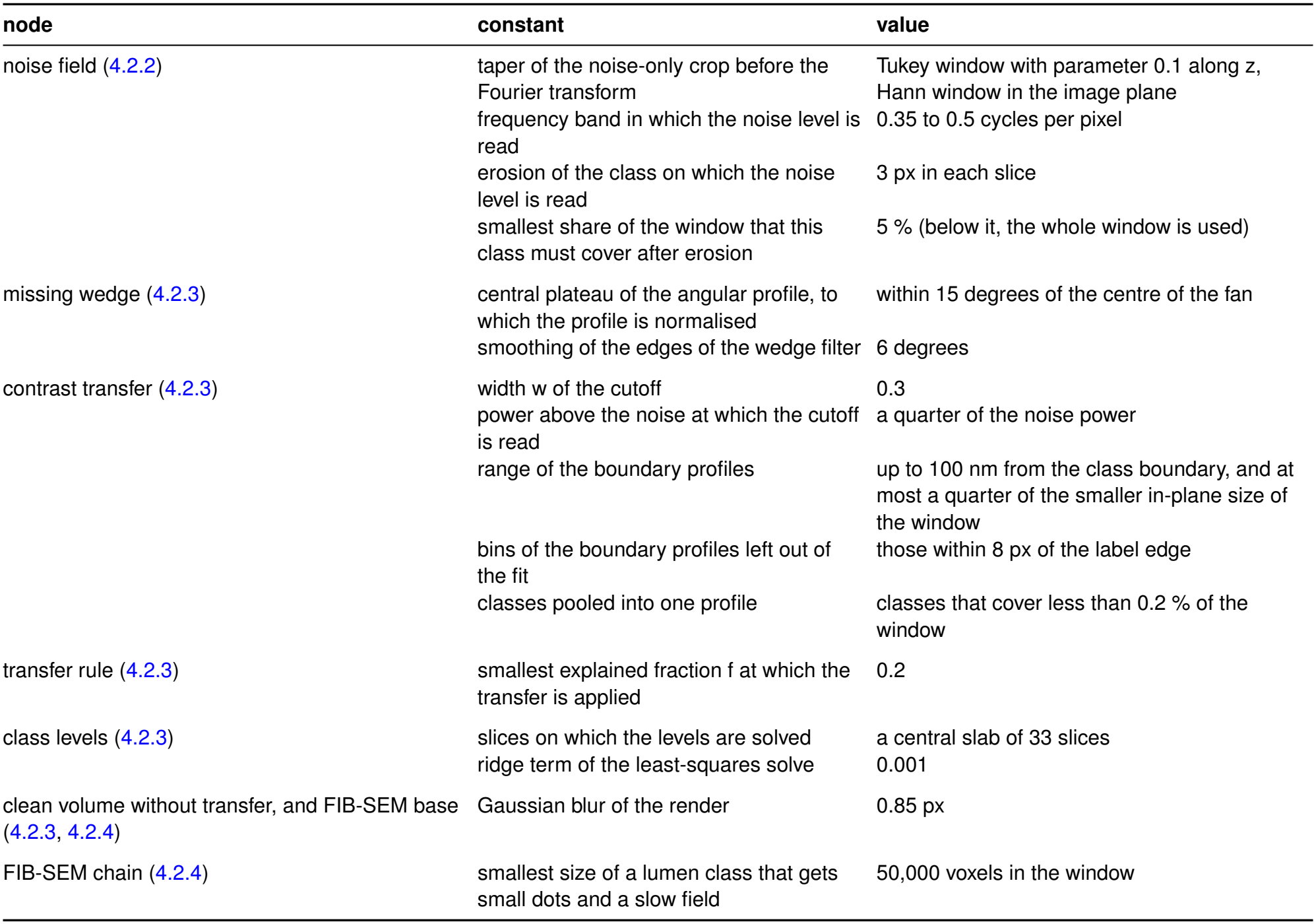

### S4. The browser application

The browser application has four pages (4.2.6). The screenshots show them in the order in which a user walks them. The third page is shown twice, once for each modality, because the measured nodes of cryo-ET and FIB-SEM differ. The screenshots were taken in different sessions, so the volume and its classes are not the same on every page, and the numbers in them are not results of this paper.

**Figure S4.1.**
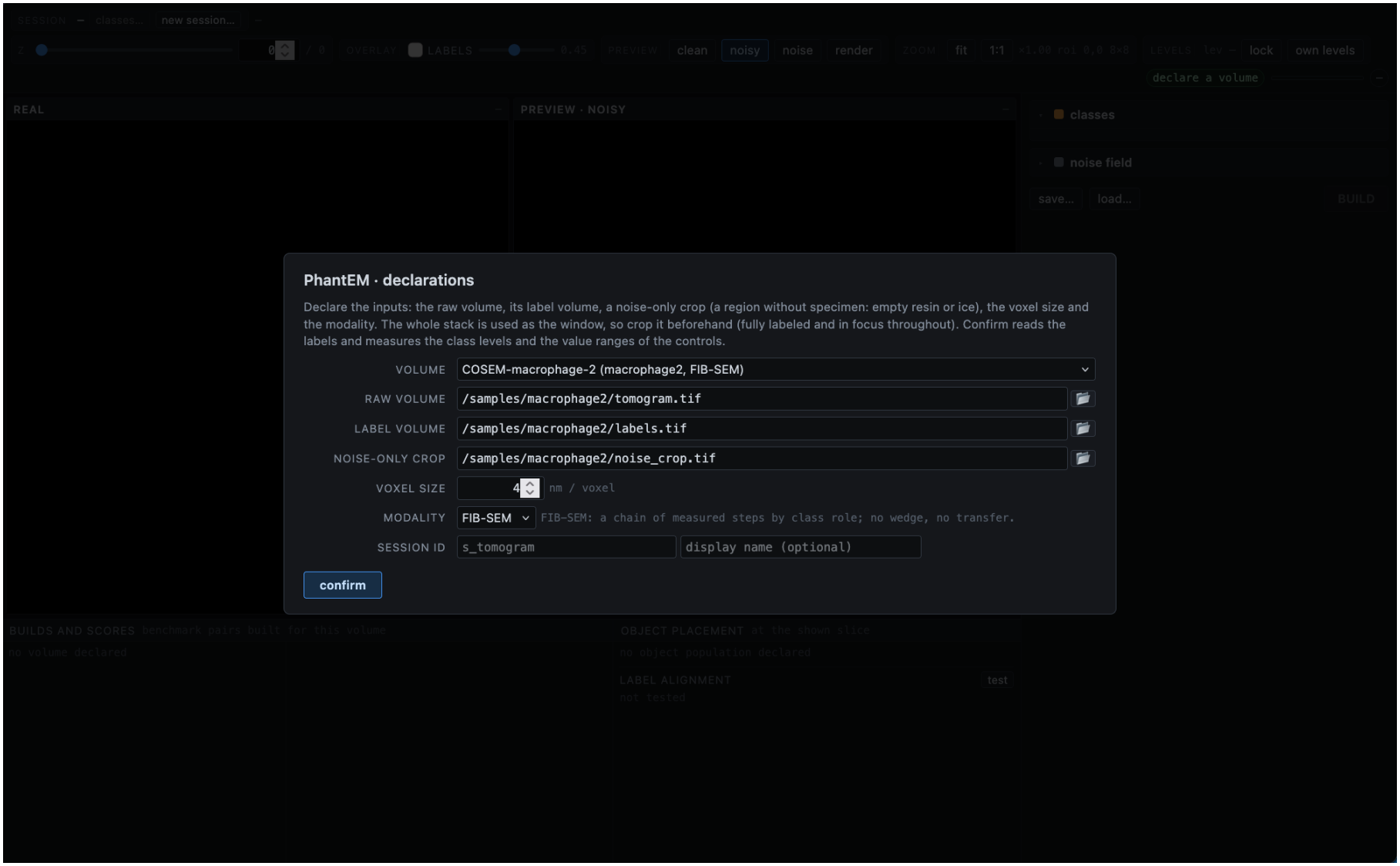
Page 1, the declarations. The user enters the raw volume, the label volume, the noise-only crop, the voxel size and the modality (4.2.1). A stored volume can be picked from the list at the top, and its entries then fill the fields. For cryo-ET the page shows two more fields, for the tilt axis and the tilt range.

**Figure S4.2.**
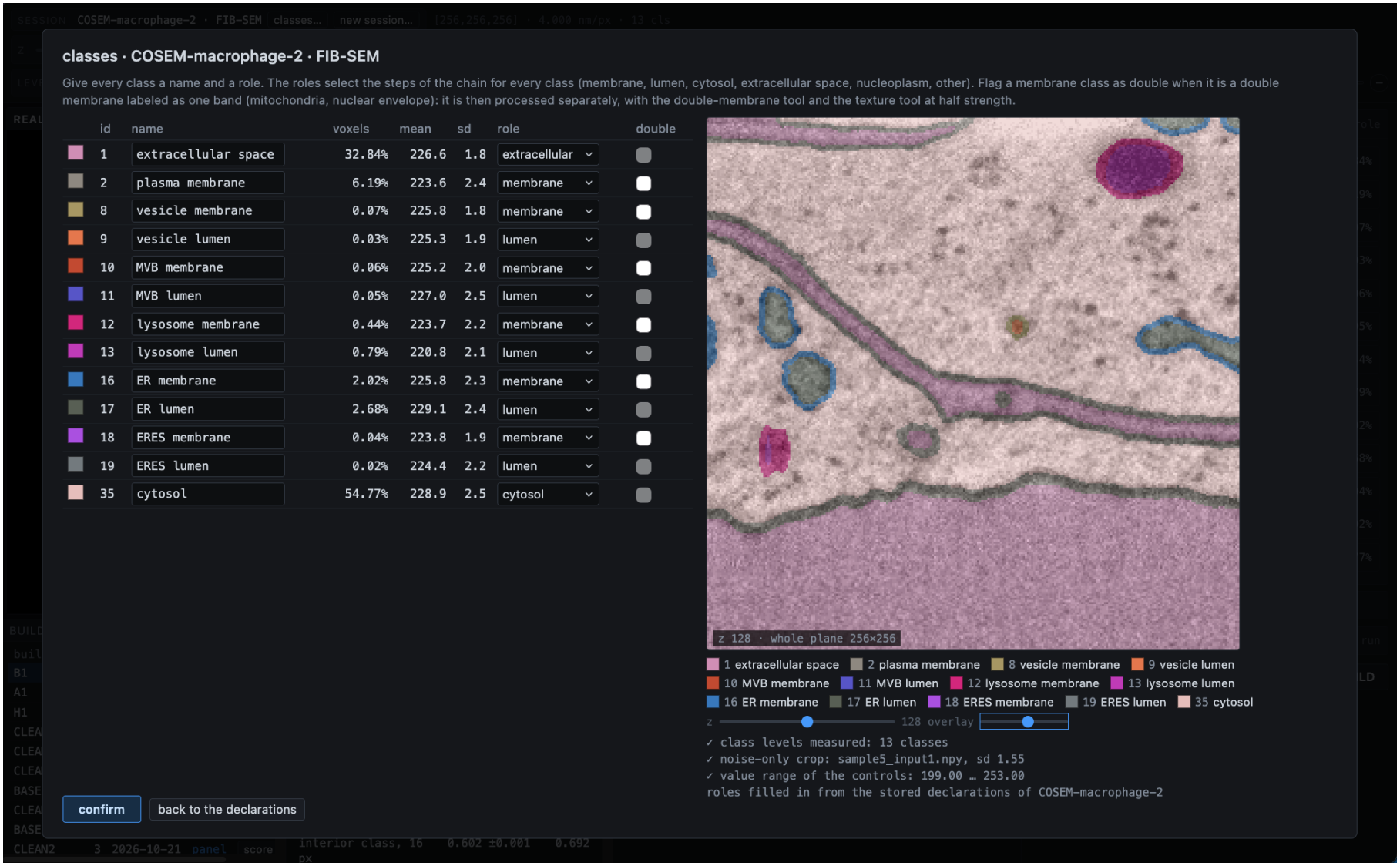
Page 2, the class page, here for a FIB-SEM volume. Every class of the label volume is one row with its label, its share of the voxels, and the mean and the standard deviation of its grey values in the raw volume. The user types a name and selects a role, and for a membrane class sets the flag for a double membrane (4.2.1). The slice on the right shows the raw volume with the labels drawn over it in the colors of the table.

**Figure S4.3.**
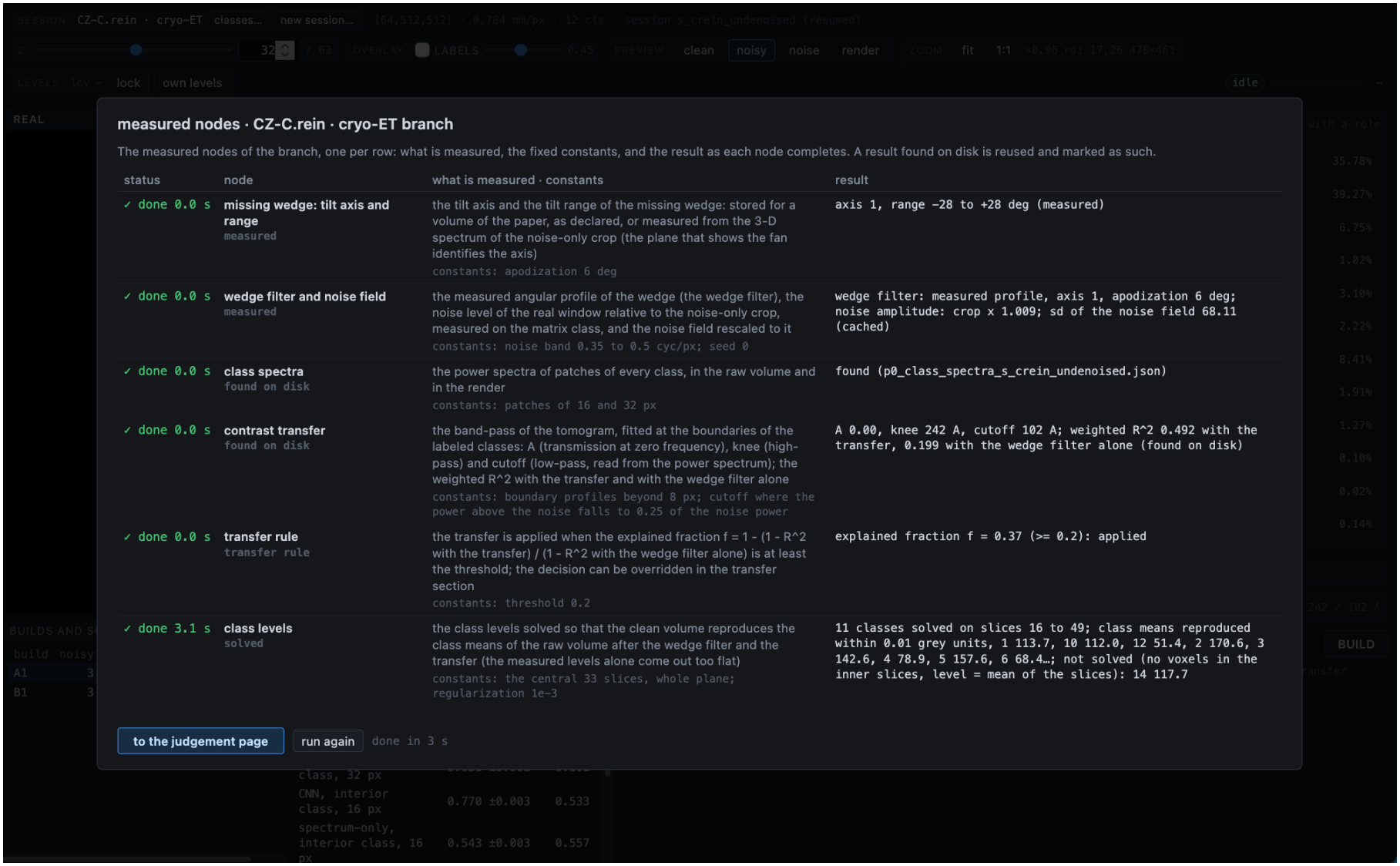
Page 3, the measured nodes of the cryo-ET branch (4.2.3). Each row is one measured node with what it measures, its fixed constants (Supplement S3) and its result. The row of the contrast transfer gives the two values of R^2^, with the transfer and with the wedge filter alone. The row of the transfer rule gives the explained fraction f that follows from them, the threshold and the decision. A result marked as found on disk was measured in an earlier session and is reused.

**Figure S4.4.**
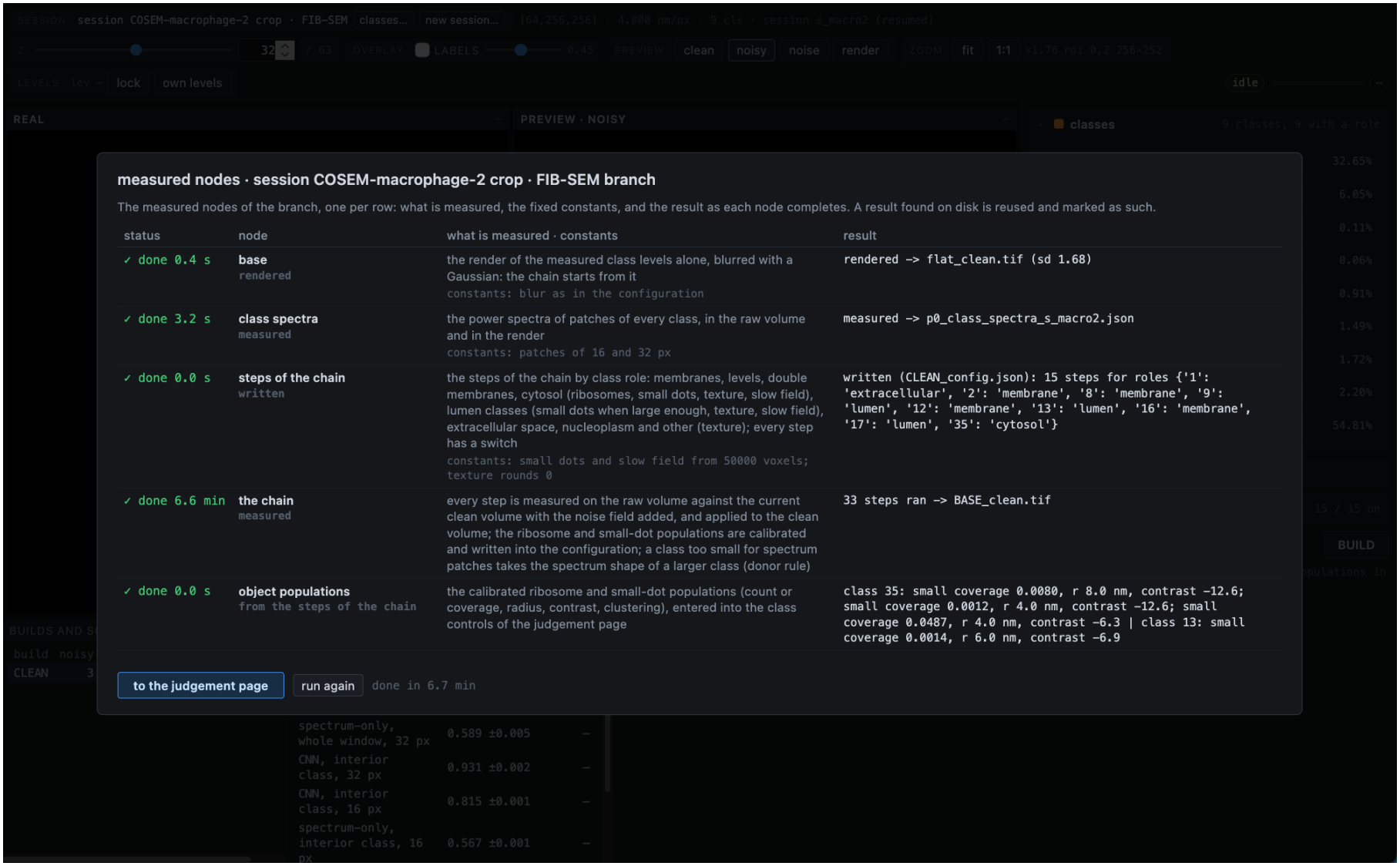
Page 3, the measured nodes of the FIB-SEM branch (4.2.4). The rows are the base, the power spectra of the classes, the steps of the chain that follow from the class roles, the run of the chain, and the object populations that the chain calibrated. The populations in the last row are entered into the controls of the next page.

**Figure S4.5.**
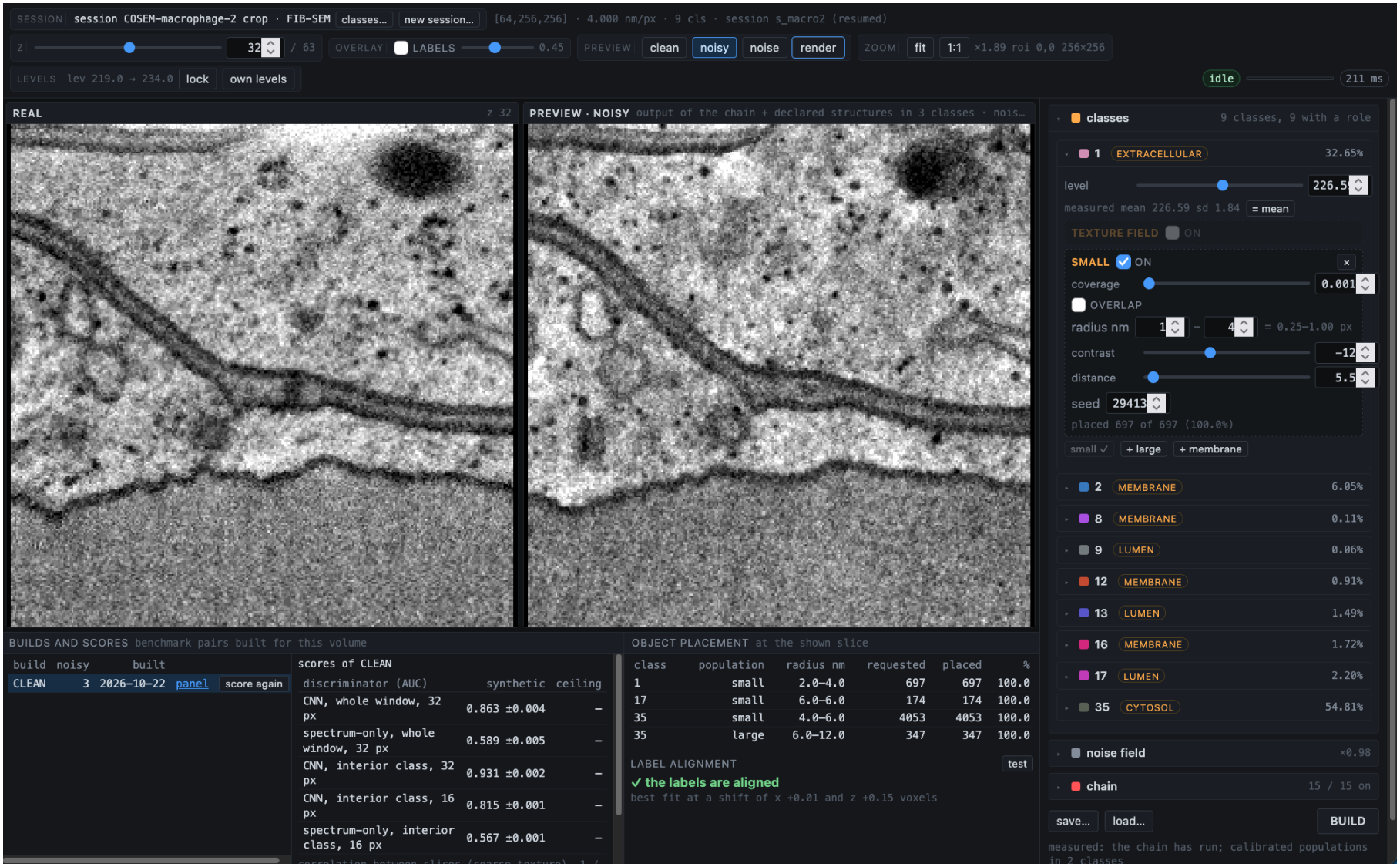
Page 4, the judgement page, here for a FIB-SEM volume. The real slice is on the left and the preview on the right. The buttons above them switch the preview between the clean volume, the noisy volume and the noise field alone, and the preview is rendered when the user presses the render button. The sidebar holds the controls of 4.2.5 for every class. One class is opened here and shows its level, its texture field and one object population. Below the classes are the noise field, the steps of the chain with their switches, and the buttons that save a configuration, load one and start a build. For cryo-ET the sidebar shows the four parameters of the transfer and its switch in place of the chain. The bottom row lists the builds of the volume with their discriminator values (4.4), and the requested and the placed count of every object population at the shown slice. It also holds a test of whether the label volume is shifted against the raw volume. The ceiling column is empty in this example, because the application does not compute the ceilings.

### S5. The four deliberately wrong volumes

Each table gives the tuned pair of one volume and four synthetic volumes that are wrong on purpose, scored against the real window with the measures of Table 3. The discriminator values are areas under the curve (AUC), and the last column is the spot count ratio at the small and the large spot size. All values are means over three noise fields. **CZ-HEK293T**

| **volume** | **CNN 32 px** | **spectrum-only 32 px** | **CNN 32 px interior** | **spectrum-only 32 px interior** | **CNN 16 px interior** | **spectrum-only 16 px interior** | **spot count ratio, small / large** |
|---|---|---|---|---|---|---|---|
| tuned pair | 0.863 | 0.714 | 0.876 | 0.712 | 0.761 | 0.626 | 0.84 / 0.92 |
| class levels only | 0.945 | 0.783 | 0.957 | 0.792 | 0.847 | 0.628 | 0.60 / 0.33 |
| no objects | 0.924 | 0.777 | 0.948 | 0.793 | 0.846 | 0.628 | 0.72 / 0.35 |
| wrong membranes | 0.846 | 0.757 | 0.860 | 0.741 | 0.759 | 0.638 | 1.69 / 1.11 |
| white noise | 1.000 | 1.000 | 1.000 | 1.000 | 1.000 | 0.999 | 0.00 / 0.39 |

**How the wrong volumes were generated**: class levels only: the untuned pair; no objects: the tuned pair without its object populations; wrong membranes: the tuned pair with membranes of twice the thickness and twice the contrast; white noise: the tuned clean volume with white Gaussian noise of the same standard deviation as the noise field.

#### COSEM-hela-2

| **volume** | **CNN 32 px** | **spectrum-only 32 px** | **CNN 32 px interior** | **spectrum-only 32 px interior** | **CNN 16 px interior** | **spectrum-only 16 px interior** | **spot count ratio, small / large** |
|---|---|---|---|---|---|---|---|
| tuned pair | 0.959 | 0.727 | 0.980 | 0.767 | 0.872 | 0.677 | 1.22 / 1.07 |
| class levels only | 1.000 | 0.969 | 1.000 | 0.996 | 0.999 | 0.976 | 0.37 / 0.42 |
| no objects | 0.954 | 0.719 | 0.979 | 0.746 | 0.882 | 0.628 | 0.96 / 0.99 |
| wrong membranes | 0.952 | 0.770 | 0.977 | 0.793 | 0.865 | 0.684 | 1.20 / 1.04 |
| white noise | 1.000 | 0.976 | 1.000 | 0.980 | 0.996 | 0.890 | 1.07 / 1.00 |

**How the wrong volumes were generated**: class levels only: the render of the class levels that the chain starts from; no objects: the output of the chain without any object population; wrong membranes: the tuned pair with the membrane profiles added a second time; white noise: the tuned clean volume with white Gaussian noise of the same standard deviation as the noise field.

### S6. Texture statistics of the interior class

**Slice-to-slice correlation**. For each volume the table gives the correlation of the grey values of the interior class between two slices that lie 1, 2, 4 and 8 slices apart, for coarse, medium and fine texture (in-plane frequencies below 0.05, from 0.05 to 0.15 and above 0.15 cycles per pixel, 4.5). The four numbers in a cell belong to the four distances. Values of the pairs are means over three noise fields.

| **volume** |  | **coarse: 1 / 2 / 4 / 8 slices** | **medium: 1 / 2 / 4 / 8 slices** | **fine: 1 / 2 / 4 / 8 slices** |
|---|---|---|---|---|
| CZ-B.bact | real | 0.97 / 0.92 / 0.76 / 0.41 | 0.88 / 0.59 / 0.15 / 0.04 | 0.68 / 0.25 / 0.06 / −0.00 |
|  | untuned | 0.95 / 0.90 / 0.80 / 0.58 | 0.79 / 0.40 / 0.01 / 0.04 | 0.54 / 0.01 / 0.01 / −0.00 |
|  | tuned | 0.93 / 0.87 / 0.71 / 0.38 | 0.84 / 0.54 / 0.13 / 0.02 | 0.60 / 0.11 / 0.03 / 0.00 |
| CZ-C.rein | real | 0.99 / 0.96 / 0.86 / 0.60 | 0.94 / 0.78 / 0.41 / 0.14 | 0.90 / 0.67 / 0.30 / 0.11 |
|  | untuned | 0.98 / 0.94 / 0.78 / 0.41 | 0.93 / 0.76 / 0.38 / 0.09 | 0.90 / 0.67 / 0.31 / 0.13 |
|  | tuned | 0.99 / 0.96 / 0.84 / 0.54 | 0.94 / 0.78 / 0.43 / 0.13 | 0.90 / 0.67 / 0.31 / 0.13 |
| CZ-E.hellem | real | 1.00 / 0.99 / 0.97 / 0.89 | 0.97 / 0.88 / 0.60 / 0.16 | 0.82 / 0.53 / 0.22 / 0.03 |
|  | untuned | 0.95 / 0.89 / 0.79 / 0.60 | 0.92 / 0.80 / 0.51 / 0.20 | 0.68 / 0.28 / 0.04 / 0.02 |
|  | tuned | 0.96 / 0.92 / 0.83 / 0.66 | 0.93 / 0.80 / 0.50 / 0.18 | 0.72 / 0.33 / 0.05 / 0.01 |
| CZ-S.pombe | real | 0.99 / 0.98 / 0.92 / 0.71 | 0.95 / 0.82 / 0.47 / 0.13 | 0.81 / 0.47 / 0.16 / 0.07 |
|  | untuned | 0.98 / 0.96 / 0.90 / 0.71 | 0.93 / 0.75 / 0.26 / −0.15 | 0.81 / 0.43 / −0.00 / 0.03 |
|  | tuned | 1.00 / 0.99 / 0.95 / 0.80 | 0.96 / 0.84 / 0.48 / 0.06 | 0.82 / 0.45 / 0.02 / 0.03 |
| CZ-HEK293T | real | 0.99 / 0.97 / 0.90 / 0.67 | 0.94 / 0.79 / 0.41 / 0.10 | 0.82 / 0.51 / 0.18 / 0.05 |
|  | untuned | 0.99 / 0.96 / 0.85 / 0.58 | 0.93 / 0.75 / 0.31 / 0.01 | 0.83 / 0.51 / 0.17 / 0.04 |
|  | tuned | 0.99 / 0.98 / 0.92 / 0.75 | 0.93 / 0.76 / 0.34 / 0.04 | 0.83 / 0.51 / 0.17 / 0.04 |
| COSEM-macrophage-2 | real | 0.97 / 0.94 / 0.87 / 0.70 | 0.88 / 0.81 / 0.66 / 0.39 | 0.23 / 0.13 / 0.09 / 0.04 |
|  | untuned | 0.96 / 0.91 / 0.81 / 0.67 | 0.78 / 0.58 / 0.30 / 0.14 | 0.21 / 0.08 / 0.04 / 0.03 |
|  | tuned | 0.95 / 0.87 / 0.74 / 0.61 | 0.80 / 0.57 / 0.24 / 0.09 | 0.23 / 0.10 / 0.04 / 0.02 |
| COSEM-jurkat-1 | real | 0.97 / 0.93 / 0.84 / 0.59 | 0.90 / 0.83 / 0.67 / 0.33 | 0.26 / 0.16 / 0.12 / 0.04 |
|  | untuned | 0.93 / 0.86 / 0.70 / 0.51 | 0.75 / 0.58 / 0.27 / 0.11 | 0.21 / 0.10 / 0.06 / 0.03 |
|  | tuned | 0.92 / 0.79 / 0.59 / 0.43 | 0.78 / 0.54 / 0.20 / 0.08 | 0.28 / 0.14 / 0.07 / 0.03 |
| COSEM-hela-2 | real | 0.95 / 0.84 / 0.60 / 0.27 | 0.85 / 0.65 / 0.29 / 0.03 | 0.23 / 0.08 / 0.02 / 0.00 |
|  | untuned | 0.94 / 0.85 / 0.65 / 0.44 | 0.82 / 0.58 / 0.18 / 0.00 | 0.23 / 0.08 / 0.03 / −0.00 |
|  | tuned | 0.94 / 0.83 / 0.63 / 0.41 | 0.82 / 0.58 / 0.18 / 0.00 | 0.24 / 0.09 / 0.03 / −0.00 |

#### Histogram

Skew of the grey values of the interior class, and the position of the most common grey value (the mode), given as its distance from the mean in standard deviations.

| **volume** | **skew: real / untuned / tuned** | **mode: real / untuned / tuned** |
|---|---|---|
| CZ-B.bact | −0.00 / +0.00 / +0.03 | +0.02 / +0.00 / −0.01 |
| CZ-C.rein | −0.03 / −0.00 / −0.01 | +0.04 / −0.02 / +0.01 |
| CZ-E.hellem | +0.25 / −0.01 / −0.02 | −0.12 / +0.03 / −0.03 |
| CZ-S.pombe | −0.07 / −0.00 / −0.04 | +0.07 / −0.01 / +0.02 |
| CZ-HEK293T | −0.02 / −0.00 / −0.00 | +0.00 / −0.00 / +0.01 |
| COSEM-macrophage-2 | −0.98 / −0.20 / −0.59 | +0.23 / +0.04 / +0.11 |
| COSEM-jurkat-1 | −0.94 / −0.76 / −1.08 | +0.26 / +0.04 / +0.13 |
| COSEM-hela-2 | −1.22 / −0.72 / −0.80 | +0.28 / +0.08 / +0.12 |

### S7. The denoiser panel in full

#### PSNR, gain and FSC area

For each volume the table gives the peak signal to noise ratio (PSNR, in dB) of the noisy input and of the six denoisers on the untuned and the tuned pair, with the central 95 percent of the bootstrap over tiles in brackets (4.6), the gain over the noisy input, and the area under the Fourier shell correlation curve (FSC area). All values are means over three noise fields.

##### CZ-B.bact

| **denoiser** | **untuned: PSNR** | **gain** | **FSC area** | **tuned: PSNR** | **gain** | **FSC area** |
|---|---|---|---|---|---|---|
| noisy input | 21.40 [21.40, 21.41] |  | 0.545 | 23.35 [23.35, 23.35] |  | 0.821 |
| median | 27.46 [27.19, 27.75] | +6.05 | 0.492 | 24.46 [23.68, 25.43] | +1.11 | 0.664 |
| Gaussian | 29.02 [28.57, 29.56] | +7.61 | 0.502 | 25.18 [24.32, 26.29] | +1.83 | 0.762 |
| non-local means | 32.42 [31.90, 33.07] | +11.01 | 0.817 | 26.02 [25.18, 27.17] | +2.67 | 0.832 |
| BM3D | 32.56 [32.14, 33.09] | +11.16 | 0.826 | 27.40 [26.59, 28.50] | +4.05 | 0.860 |
| Noise2Void | 23.97 [23.92, 24.03] | +2.57 | 0.565 | 24.51 [24.16, 24.92] | +1.16 | 0.825 |
| structured Noise2Void | 24.05 [23.98, 24.12] | +2.64 | 0.519 | 24.08 [23.63, 24.59] | +0.73 | 0.774 |

##### CZ-C.rein

| **denoiser** | **untuned: PSNR** | **gain** | **FSC area** | **tuned: PSNR** | **gain** | **FSC area** |
|---|---|---|---|---|---|---|
| noisy input | 6.97 [6.97, 6.98] |  | 0.120 | 9.11 [9.11, 9.12] |  | 0.201 |
| median | 11.67 [11.66, 11.68] | +4.69 | 0.128 | 13.80 [13.79, 13.81] | +4.68 | 0.219 |
| Gaussian | 13.86 [13.85, 13.87] | +6.88 | 0.160 | 15.98 [15.97, 16.00] | +6.87 | 0.284 |
| non-local means | 11.11 [11.10, 11.13] | +4.14 | 0.125 | 13.11 [13.09, 13.12] | +4.00 | 0.207 |
| BM3D | 8.54 [8.53, 8.55] | +1.57 | 0.124 | 10.65 [10.64, 10.66] | +1.54 | 0.205 |
| Noise2Void | 6.85 [6.84, 6.85] | −0.13 | 0.119 | 9.15 [9.14, 9.15] | +0.03 | 0.200 |
| structured Noise2Void | 7.39 [7.38, 7.40] | +0.41 | 0.113 | 9.51 [9.50, 9.52] | +0.39 | 0.193 |

##### CZ-E.hellem

| **denoiser** | **untuned: PSNR** | **gain** | **FSC area** | **tuned: PSNR** | **gain** | **FSC area** |
|---|---|---|---|---|---|---|
| noisy input | 17.83 [17.81, 17.85] |  | 0.538 | 20.79 [20.77, 20.80] |  | 0.697 |
| median | 21.43 [21.04, 21.83] | +3.60 | 0.470 | 23.25 [22.59, 24.02] | +2.46 | 0.595 |
| Gaussian | 22.42 [21.89, 22.96] | +4.59 | 0.503 | 23.80 [22.96, 24.82] | +3.01 | 0.631 |
| non-local means | 24.22 [23.54, 25.00] | +6.39 | 0.698 | 25.75 [24.80, 26.96] | +4.96 | 0.803 |
| BM3D | 21.99 [21.69, 22.31] | +4.16 | 0.650 | 24.35 [23.84, 24.93] | +3.56 | 0.783 |
| Noise2Void | 21.45 [21.06, 21.86] | +3.62 | 0.561 | 23.36 [22.78, 24.05] | +2.58 | 0.720 |
| structured Noise2Void | 21.89 [21.35, 22.48] | +4.07 | 0.527 | 23.64 [22.84, 24.63] | +2.86 | 0.680 |

##### CZ-S.pombe

| **denoiser** | **untuned: PSNR** | **gain** | **FSC area** | **tuned: PSNR** | **gain** | **FSC area** |
|---|---|---|---|---|---|---|
| noisy input | 5.13 [5.12, 5.14] |  | 0.174 | 13.35 [13.34, 13.35] |  | 0.407 |
| median | 12.14 [12.12, 12.17] | +7.01 | 0.177 | 20.12 [20.09, 20.15] | +6.78 | 0.449 |
| Gaussian | 15.25 [15.22, 15.29] | +10.12 | 0.210 | 22.91 [22.87, 22.97] | +9.56 | 0.549 |
| non-local means | 14.65 [14.56, 14.72] | +9.52 | 0.207 | 20.69 [20.58, 20.90] | +7.35 | 0.414 |
| BM3D | 9.41 [9.38, 9.43] | +4.27 | 0.202 | 17.05 [17.00, 17.12] | +3.70 | 0.411 |
| Noise2Void | 5.42 [5.41, 5.43] | +0.29 | 0.170 | 13.63 [13.62, 13.64] | +0.28 | 0.403 |
| structured Noise2Void | 7.52 [7.44, 7.59] | +2.38 | 0.130 | 14.34 [14.32, 14.35] | +0.99 | 0.390 |

##### CZ-HEK293T

| **denoiser** | **untuned: PSNR** | **gain** | **FSC area** | **tuned: PSNR** | **gain** | **FSC area** | **real data: PSNR** | **gain** | **FSC area** |
|---|---|---|---|---|---|---|---|---|---|
| noisy input | −0.92 [−0.93, −0.92] |  | 0.137 | 9.11 [9.11, 9.12] |  | 0.197 | 21.39 [21.32, 21.47] |  | 0.527 |
| median | 4.34 [4.33, 4.35] | +5.27 | 0.140 | 14.37 [14.36, 14.38] | +5.26 | 0.200 | 22.10 [22.02, 22.19] | +0.71 | 0.451 |
| Gaussian | 6.87 [6.86, 6.89] | +7.80 | 0.163 | 16.89 [16.88, 16.91] | +7.78 | 0.231 | 22.29 [22.21, 22.38] | +0.90 | 0.496 |
| non-local means | 3.18 [3.16, 3.20] | +4.10 | 0.136 | 13.15 [13.13, 13.16] | +4.03 | 0.197 | 21.77 [21.69, 21.87] | +0.38 | 0.521 |
| BM3D | 0.56 [0.55, 0.57] | +1.49 | 0.136 | 10.58 [10.57, 10.59] | +1.46 | 0.194 | 22.14 [22.05, 22.24] | +0.75 | 0.458 |
| Noise2Void | −0.42 [−0.43, −0.41] | +0.50 | 0.129 | 9.66 [9.65, 9.67] | +0.55 | 0.185 | 21.45 [21.39, 21.53] | +0.07 | 0.525 |
| structured Noise2Void | 0.67 [0.65, 0.69] | +1.60 | 0.066 | 10.81 [10.79, 10.82] | +1.69 | 0.131 | 21.50 [21.43, 21.58] | +0.11 | 0.511 |
| Noise2Noise (reference) |  |  |  |  |  |  | 25.35 [25.28, 25.44] | +3.96 | 0.812 |

##### COSEM-macrophage-2

| **denoiser** | **untuned: PSNR** | **gain** | **FSC area** | **tuned: PSNR** | **gain** | **FSC area** |
|---|---|---|---|---|---|---|
| noisy input | 24.37 [24.36, 24.37] |  | 0.606 | 24.44 [24.43, 24.44] |  | 0.634 |
| median | 29.16 [29.02, 29.30] | +4.79 | 0.654 | 29.12 [28.96, 29.29] | +4.68 | 0.685 |
| Gaussian | 30.49 [30.27, 30.73] | +6.12 | 0.677 | 30.36 [30.10, 30.64] | +5.92 | 0.706 |
| non-local means | 30.68 [30.07, 31.41] | +6.31 | 0.714 | 30.50 [29.88, 31.27] | +6.07 | 0.745 |
| BM3D | 29.13 [28.80, 29.51] | +4.76 | 0.677 | 29.08 [28.73, 29.50] | +4.64 | 0.708 |
| Noise2Void | 28.61 [28.38, 28.87] | +4.24 | 0.668 | 28.63 [28.37, 28.93] | +4.20 | 0.701 |
| structured Noise2Void | 29.43 [28.96, 30.01] | +5.06 | 0.680 | 29.34 [28.86, 29.92] | +4.90 | 0.709 |

##### COSEM-jurkat-1

| **denoiser** | **untuned: PSNR** | **gain** | **FSC area** | **tuned: PSNR** | **gain** | **FSC area** |
|---|---|---|---|---|---|---|
| noisy input | 26.07 [26.05, 26.08] |  | 0.624 | 24.85 [24.83, 24.86] |  | 0.683 |
| median | 30.42 [30.32, 30.51] | +4.35 | 0.684 | 28.93 [28.80, 29.06] | +4.08 | 0.736 |
| Gaussian | 31.64 [31.48, 31.78] | +5.57 | 0.715 | 29.95 [29.76, 30.17] | +5.11 | 0.761 |
| non-local means | 31.53 [31.24, 31.88] | +5.47 | 0.736 | 29.91 [29.59, 30.32] | +5.06 | 0.792 |
| BM3D | 29.85 [29.70, 30.00] | +3.78 | 0.696 | 28.45 [28.28, 28.64] | +3.61 | 0.753 |
| Noise2Void | 29.58 [29.47, 29.69] | +3.51 | 0.694 | 28.23 [28.10, 28.37] | +3.38 | 0.761 |
| structured Noise2Void | 30.16 [29.95, 30.40] | +4.09 | 0.697 | 28.64 [28.40, 28.93] | +3.79 | 0.760 |

##### COSEM-hela-2

| **denoiser** | **untuned: PSNR** | **gain** | **FSC area** | **tuned: PSNR** | **gain** | **FSC area** |
|---|---|---|---|---|---|---|
| noisy input | 26.08 [26.08, 26.08] |  | 0.692 | 26.27 [26.27, 26.27] |  | 0.704 |
| median | 30.41 [30.39, 30.44] | +4.34 | 0.731 | 30.53 [30.51, 30.56] | +4.26 | 0.742 |
| Gaussian | 31.45 [31.40, 31.51] | +5.37 | 0.747 | 31.52 [31.46, 31.58] | +5.25 | 0.759 |
| non-local means | 30.92 [30.89, 30.96] | +4.84 | 0.765 | 30.98 [30.94, 31.02] | +4.71 | 0.773 |
| BM3D | 29.91 [29.89, 29.93] | +3.83 | 0.741 | 30.03 [30.00, 30.05] | +3.76 | 0.751 |
| Noise2Void | 29.68 [29.65, 29.70] | +3.60 | 0.745 | 29.81 [29.78, 29.84] | +3.54 | 0.757 |
| structured Noise2Void | 30.14 [30.11, 30.18] | +4.07 | 0.740 | 30.26 [30.22, 30.30] | +3.99 | 0.751 |

#### Lead of the first denoiser

Difference in PSNR between the denoiser ranked first and the denoiser ranked second on each pair, with the central 95 percent of the same bootstrap. Both denoisers are scored on the same tiles in every draw (4.6).

| **volume** | **pair** | **first** | **second** | **difference (dB)** | **interval** |
|---|---|---|---|---|---|
| CZ-B.bact | untuned | BM3D | non-local means | +0.14 | −0.06 to +0.33 |
|  | tuned | BM3D | non-local means | +1.38 | +1.32 to +1.41 |
| CZ-C.rein | untuned | Gaussian | median | +2.19 | +2.19 to +2.19 |
|  | tuned | Gaussian | median | +2.19 | +2.18 to +2.19 |
| CZ-E.hellem | untuned | non-local means | Gaussian | +1.80 | +1.47 to +2.11 |
|  | tuned | non-local means | BM3D | +1.40 | +0.96 to +2.04 |
| CZ-S.pombe | untuned | Gaussian | non-local means | +0.60 | +0.55 to +0.67 |
|  | tuned | Gaussian | non-local means | +2.22 | +2.06 to +2.30 |
| CZ-HEK293T | untuned | Gaussian | median | +2.53 | +2.53 to +2.54 |
|  | tuned | Gaussian | median | +2.52 | +2.52 to +2.53 |
| COSEM-macrophage-2 | untuned | non-local means | Gaussian | +0.19 | −0.21 to +0.68 |
|  | tuned | non-local means | Gaussian | +0.15 | −0.24 to +0.65 |
| COSEM-jurkat-1 | untuned | Gaussian | non-local means | +0.10 | −0.10 to +0.28 |
|  | tuned | Gaussian | non-local means | +0.04 | −0.14 to +0.19 |
| COSEM-hela-2 | untuned | Gaussian | non-local means | +0.53 | +0.51 to +0.55 |
|  | tuned | Gaussian | non-local means | +0.54 | +0.52 to +0.56 |

#### Standard deviations

Standard deviation of the clean volume and of the noise field of each pair, in the grey units of the volume, and their ratio.

| **volume** | **pair** | **clean volume** | **noise field** | **noise / clean** |
|---|---|---|---|---|
| CZ-B.bact | untuned | 0.874 | 1.91 | 2.18 |
|  | tuned | 2.04 | 1.91 | 0.93 |
| CZ-C.rein | untuned | 6.08 | 67.8 | 11.15 |
|  | tuned | 12.8 | 67.8 | 5.28 |
| CZ-E.hellem | untuned | 20.4 | 25.5 | 1.25 |
|  | tuned | 27.3 | 25.5 | 0.93 |
| CZ-S.pombe | untuned | 2.54 | 33.1 | 13.04 |
|  | tuned | 13.9 | 33.1 | 2.39 |
| CZ-HEK293T | untuned | 0.11 | 1.32 | 11.96 |
|  | tuned | 0.2 | 1.32 | 6.59 |
| COSEM-macrophage-2 | untuned | 2.44 | 1.53 | 0.63 |
|  | tuned | 2.55 | 1.53 | 0.60 |
| COSEM-jurkat-1 | untuned | 2.24 | 1.62 | 0.72 |
|  | tuned | 2.45 | 1.62 | 0.66 |
| COSEM-hela-2 | untuned | 9.55 | 5.13 | 0.54 |
|  | tuned | 9.75 | 5.13 | 0.53 |

On the untuned pair of CZ-HEK293T the PSNR of the noisy input is negative, because the standard deviation of the noise is larger than the grey value range of the clean volume, which is the peak of the PSNR (4.6).

